# QUASAR: Uncertainty-aware deep learning for cell-type deconvolution with confidence and prediction interval estimation

**DOI:** 10.64898/2026.12.18.775067

**Authors:** Sergej Ruff, Whitney Tam, Cynthia Bullerjahn, Andreas Beineke, Klaus Jung

**Affiliations:** Institute of Animal Genomics, University of Veterinary Medicine Hannover, Foundation, Germany; Department of Pathology, University of Veterinary Medicine Hannover, Foundation, Germany

**Keywords:** Cell-type deconvolution, bulk RNA-seq, deep learning, uncertainty quantification, domain adaptation, bootstrap, deep ensemble, explainable artificial intelligence (XAI), transcriptomics, evidential deep learning

## Abstract

Most cell-type deconvolution methods report point estimates without quantifying uncertainty. We present QUASAR, the first evidential deep-learning approach for cell-type deconvolution. It combines composition-aware domain adaptation, Dirichlet modeling, and deep ensembles with late-stage bootstrap retraining to separate data, model-fitting and finite-training-data uncertainty. QUASAR returns confidence and prediction intervals alongside gene-level attributions. Across condition-matched, condition-mismatched and real-bulk benchmarks, it demonstrated high deconvolution accuracy and generally higher interval coverage than competing methods. Domain adaptation reduced reference-target mismatch errors, while gene attributions linked predictions to biologically relevant signals. Native R implementations of established deep-learning methods are also provided. QUASAR is available at https://github.com/SergejRuff/QUASAR.

## Background

Bulk RNA sequencing (RNA-seq) is widely used because of its sensitivity, scalability, and low cost, with extensive transcriptomic datasets available through repositories such as ArrayExpress (1). However, bulk profiles average expression across heterogeneous cell populations; observed differences may reflect cell-intrinsic regulation, changes in cellular composition, or both. This distinction is particularly important during infection. Severe coronavirus disease 2019 (COVID-19) is associated with lymphocyte depletion, including lower frequencies of circulating T cells and NK cells (2). Changes in T-cell composition also characterize human immunodeficiency virus (HIV) progression, with progressive depletion of CD4+ T cells (3,4). Bulk measurements alone cannot separate these effects. Single-cell RNA-seq provides cell-level resolution but remains comparatively costly for large cohorts, and tissue dissociation can distort observed cell frequencies (5,6). Computational deconvolution estimates the relative abundance of constituent cell types from bulk expression profiles (7). Reference-based approaches use either cell-type expression signatures (8–10) or pseudobulk mixtures generated from annotated single-cell data to train predictive models (11–14). Their accuracy depends on how closely the reference reflects the target tissue, cell populations, and biological condition. Reference-target discrepancies can introduce bias into the estimated cell-type proportions (15). Condition-matched single-cell references are often unavailable or lack cell types of interest. Although infection-specific repositories and single-cell atlases are expanding (16–19), available datasets remain concentrated on pathogens of major public-health or economic importance (20–24). Public repositories can yield new insights for virus research when reanalyzed beyond their original aims (25,26). For deconvolution, such retrospective use of infected bulk data is limited by availability of matching single-cell references. When these are absent, uninfected references must be transferred to infected target samples. Existing approaches address these shifts through adaptive signatures, semi-supervised learning, optimal transport, or adversarial domain adaptation (13,14,27,28).

Most deconvolution methods provide point estimates without quantifying uncertainty from measurement noise, model fitting, or finite reference-derived training data. Treating estimated cell-type proportions as known quantities in downstream analysis may lead to false-positive conclusions about changes in cellular composition. MEAD and RNA-Sieve derive confidence intervals that account for uncertainty in bulk and reference measurements (10,29), but reference-target mismatch may affect both estimated proportions and interval coverage. Confidence intervals derived from statistical models incorporate measurement variability and are intended to cover true cell-type proportions of individual samples. In deep learning, confidence intervals quantify uncertainty in the estimated mean but exclude sample-specific variability, which must be modeled separately to construct prediction intervals. Evidential deep learning can represent this variability through a Dirichlet distribution whose mean estimates composition and concentration controls dispersion (30–32). A predictive distribution does not by itself ensure calibrated uncertainty. Several regression approaches use held-out labeled data for post-hoc calibration (33–35), but its performance can deteriorate under distribution shift (36). Evidential modeling instead learns distribution parameters jointly with the prediction and can provide sample-specific uncertainty without a labeled target calibration set. Neural-network estimators must also account for uncertainty in the fitted prediction function. Aleatoric uncertainty describes irreducible variation around an outcome, whereas epistemic uncertainty reflects uncertainty in the estimated function. For neural networks, epistemic variance includes random initialization, minibatch ordering, and optimization, as well as variation arising from fitting a finite training sample. Deep ensembles quantify variation among independently trained networks, but their members ordinarily use the same training targets. Bootstrap methods estimate sampling variability either by resampling observed data with replacement (nonparametric bootstrap) or by simulating new data from a fitted probability model (parametric bootstrap) (37). These approaches are also used in computational biology (38,39). Bootstrapped Deep Ensemble combines ensemble variation with a parametric bootstrap, and repeats the final part of training using simulated targets (40). For pseudobulk-trained deconvolution, ensemble members still rely on the same finite set of simulated training proportions, so ensemble variation does not capture training-set uncertainty. Resampling pseudobulks and retraining the model for each bootstrap replicate could estimate this component, but repeated full training is computationally expensive. Bootstrapped Deep Ensemble provides a more efficient alternative through late-stage parametric retraining (40). Deep-learning methods learn complex relationships between gene expression and cell-type proportions, but their outputs do not directly reveal how individual genes influence predictions. Understanding uncertainty also requires understanding why they make particular predictions. Uncertainty estimates alone do not establish whether a prediction relies on biologically plausible expression signals. Assessing this requires identifying the contributing genes and examining how they influence the predicted proportions.

Practical accessibility is another limitation: wet-lab researchers who analyze transcriptomic data often work primarily in R, while Python may be less familiar and require a separate software environment (41,42). Python-only deconvolution methods can therefore add a technical barrier for users who otherwise perform their analysis in R. Native R implementations can reduce this barrier and make deep learning easier to incorporate into existing workflows (8,9,43).

We introduce our approach for Quantifying Uncertainty in cell-type Abundance estimates with Source-target Adaptation and Resampling (QUASAR), a deep-learning framework combining domain adaptation, evidential Dirichlet modeling, deep ensembles, and parametric-bootstrap retraining. The Dirichlet output estimates mean composition and sample-specific aleatoric variance, while independently trained ensemble members quantify model-fitting variance. To capture finite-training-data uncertainty without repeatedly training complete models, QUASAR samples alternative pseudobulk proportions from fitted Dirichlet distributions and retrains each ensemble member from a stored late-stage checkpoint (40). Ensemble and bootstrap-induced variation are combined for confidence intervals, whereas aleatoric uncertainty is incorporated into prediction intervals. Gene-level attributions explain how individual genes contribute to predicted cell-type proportions and uncertainty. We evaluate QUASAR under condition-matched and condition-mismatched pseudobulk settings and on real mixtures. We also provide native R implementations of established deep-learning deconvolution methods and evaluate their fidelity to the original Python implementations.

## Results

### Overview of the QUASAR framework

QUASAR combines domain adaptation with probabilistic cell-type proportion estimation. Supervised training relies on pseudobulks generated from a labeled scRNA-seq reference (**Fig. 1A**). Its evidential Dirichlet output represents each composition by a mean proportion vector and sample-specific uncertainty (**Fig. 1B**). Evidential Dirichlet models have been used for classification (32), but remain uncommon for proportion regression and uncertainty quantification (30,31). To our knowledge, QUASAR is the first cell-type deconvolution method to use evidential deep learning for Dirichlet-based uncertainty quantification.

**Fig. 1.**
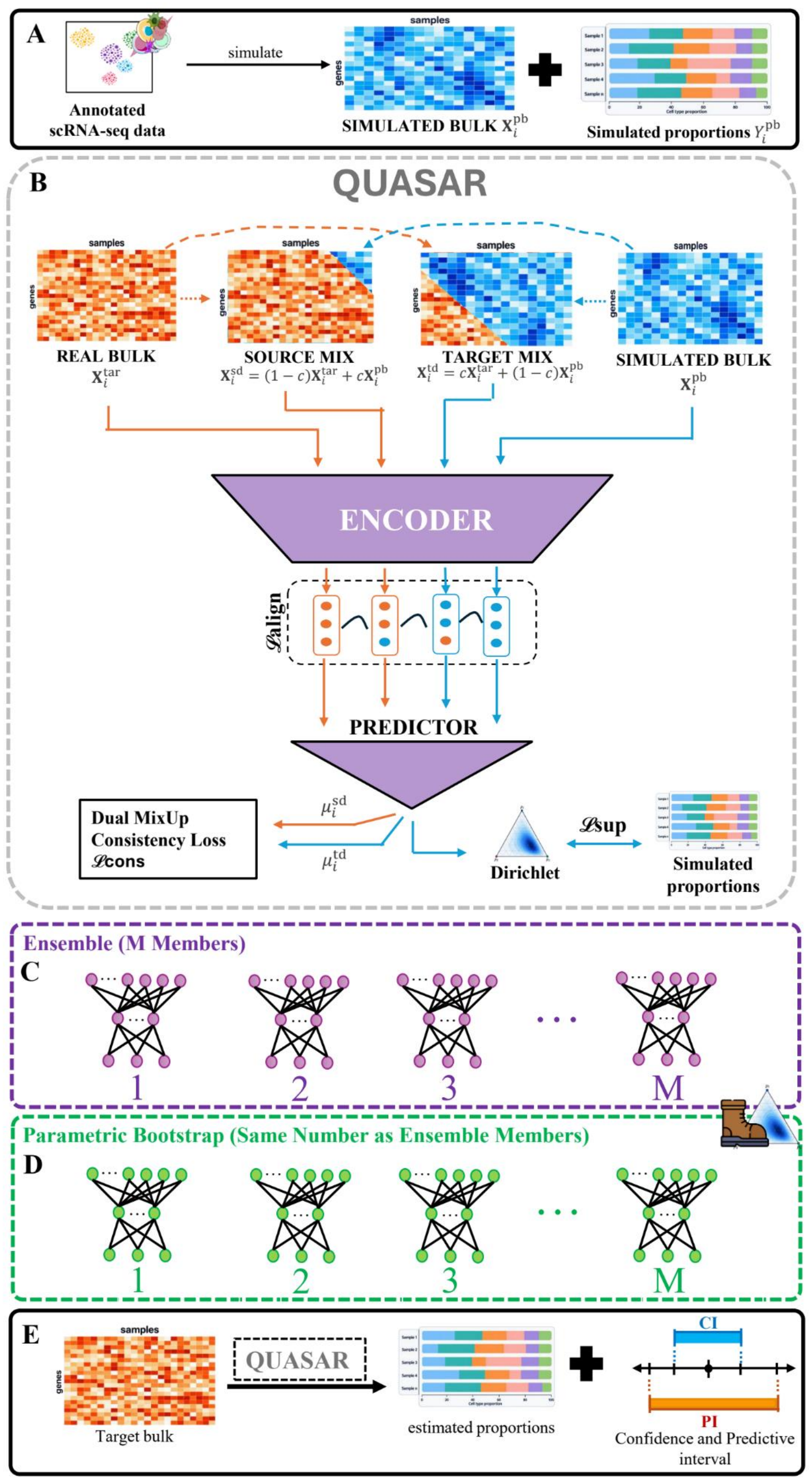
Overview of QUASAR. **A** Pseudobulks with known cell-type proportions are generated from a single-cell reference for training. **B** QUASAR mixes real bulk 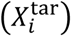 and pseudobulk 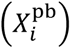 expression profiles to generate source-dominant 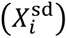 and target-dominant 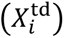 mixtures. The model prediction of the target profile is combined with the known pseudobulk ground truth to define the expected composition of each mixture. The model is trained on labeled pseudobulks using a supervised Dirichlet loss (*L*_sup_), which optimizes the Dirichlet distribution parameters underlying the predicted mean cell-type proportions and their aleatoric variance. A dual consistency loss (*L*_cons_) matches predicted and expected mixture compositions, while a latent feature alignment loss (*L*_align_) aligns adjacent representations along the pseudobulk-source-dominant-target-dominant-real-bulk path. **C** M models are trained independently, with the ensemble mean providing the proportion estimate and between-model variance capturing model-fitting uncertainty. **D** Each model is checkpointed at a late training stage. Parametric bootstrap samples are generated by sampling pseudobulk proportions, and training continues from the checkpoint using the resampled proportions as targets. The number of late-stage models matches the ensemble size. **E** At inference, QUASAR returns mean cell-type proportion estimates together with confidence and prediction intervals for each target bulk sample.

Domain adaptation combines predictive consistency with latent feature alignment (**Fig. 1B**). Predictive consistency constrains predictions for source-dominant and target-dominant mixtures to follow the corresponding interpolation of the known pseudobulk composition and the model prediction for the target samples. This acts on the model output, while feature alignment acts on the encoder representation. Direct source-target alignment can perform poorly when the domain discrepancy is large because distant feature distributions may contain differences that should not be removed. QUASAR therefore aligns pseudobulk and target representations through source-dominant and target-dominant representations rather than aligning them directly. These intermediate domains provide a gradual path through feature space. Previous work (14) has shown that feature alignment can correct technical discrepancies such as platform effects or batch effects, where similar compositions produce different expression profiles. QUASAR evaluates whether target samples share a common expression shift after accounting for composition. A shared shift is consistent with a cohort-level technical effect and supports alignment. Heterogeneous shifts indicate that samples differ in ways that cannot be represented by one common correction. Forcing their latent representations together could remove sample-specific biological structure, so alignment is disabled and adaptation proceeds through predictive consistency alone.

QUASAR separates aleatoric uncertainty, describing irreducible variability around the predicted composition, from epistemic uncertainty arising from stochastic model optimization and finite training data. A deep ensemble estimates model-fitting variance (**Fig. 1C**), while late-stage parametric-bootstrap retraining estimates finite-training-data uncertainty from resampled pseudobulk proportions (**Fig. 1D**) (40). At inference, the ensemble mean provides cell-type proportion estimates. These epistemic contributions are combined for confidence intervals, while prediction intervals also incorporate Dirichlet-derived aleatoric uncertainty (**Fig. 1E**).

### QUASAR achieves the highest overall deconvolution accuracy on COVID-19 pseudobulks

Following established benchmarking workflows (27,44,45), we benchmarked QUASAR using 10 sets of 1,000 pseudobulks generated from a COVID-19 single-cell RNA-seq dataset. Cells were sampled within patients with mild or severe disease to prevent patient- and severity-associated heterogeneity, while retaining highly similar cell types to create a difficult and realistic deconvolution task (**Additional file 1: Fig. S1**). The training partition was used to generate 10,000 pseudobulks for training the deep-learning methods, while the other reference-based methods used the training partition directly. Performance was assessed using root mean square error (RMSE), Jensen-Shannon distance (JSD), and Pearson correlation (r), with means and standard deviations calculated across the ten test runs.

QUASAR achieved the highest overall performance across all three metrics (**Fig. 2A, B, D**). Mean Pearson correlation reached 0.894 ± 0.007, compared with 0.875 ± 0.010 for the next-best method, DISSECT. QUASAR also achieved the lowest RMSE of 0.064 ± 0.002 and JSD of 0.0205 ± 0.097. At the cell-type level, QUASAR ranked first in Pearson correlation and RMSE for 9 of 10 cell types (**Fig. 2C**). MuSiC reached a slightly higher correlation for platelets (0.868 ± 0.018 versus 0.865 ± 0.019), while OmicsTweezer achieved a slightly lower RMSE for neutrophils (0.101 ± 0.007 versus 0.103 ± 0.006), although the error bars overlapped. Neutrophils were consistently among the poorest-performing cell types across methods. Their low RNA content and small number of detected genes were consistent with a weak contribution to the bulk signal (**Additional file 1: Fig. S2**), while strong expression similarity to classical monocytes (**Additional file 1: Fig. S1**) indicated multicollinearity between the two myeloid populations. Platelets also had low transcript abundance, but their proportions were estimated with higher accuracy by all methods, suggesting that the neutrophil error reflects the combination of weak bulk contribution and multicollinearity with related myeloid populations rather than low transcript abundance alone.

**Fig. 2.**
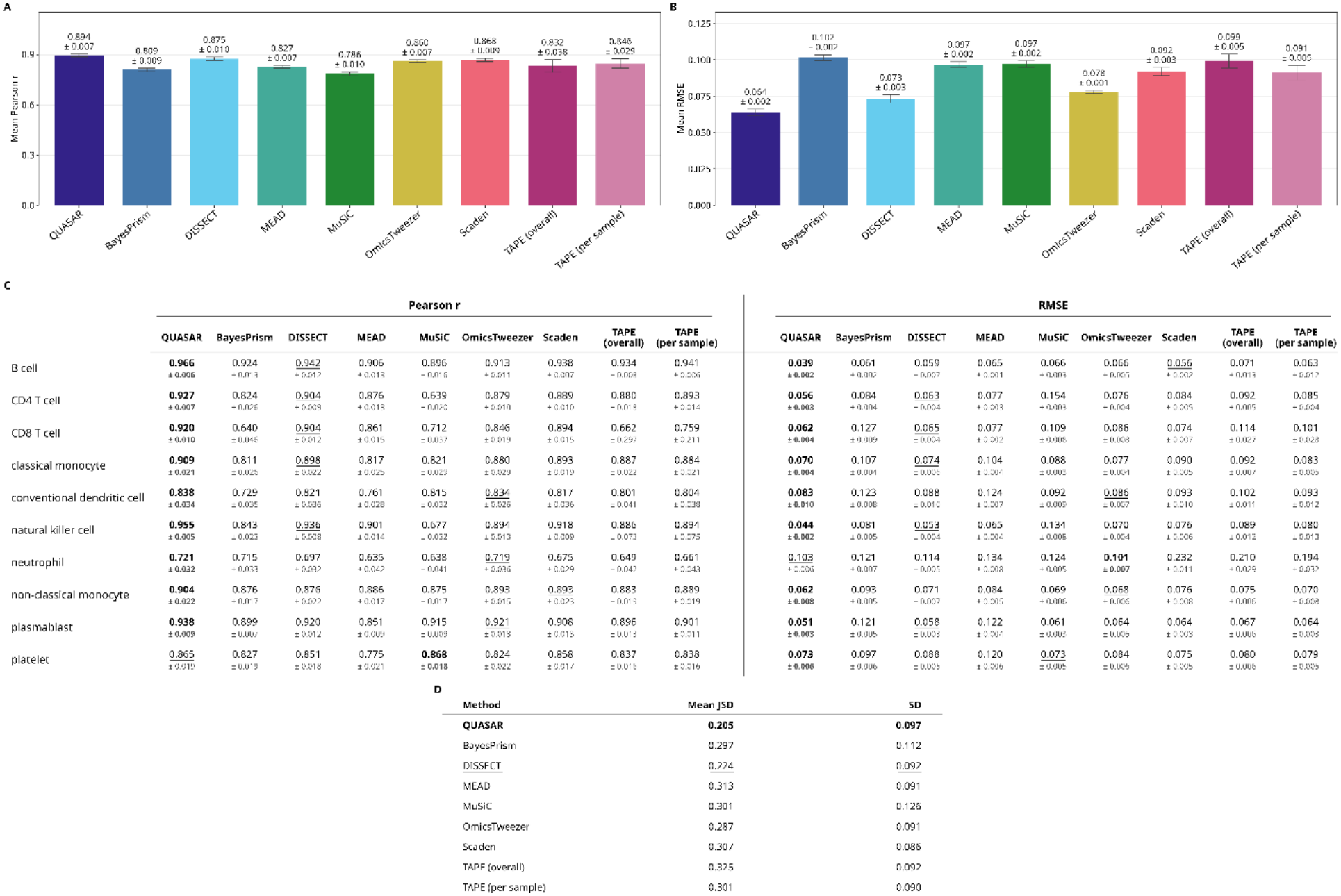
Performance comparison on the COVID-19 pseudobulk benchmark. **A** Mean Pearson correlation (r) across ten test runs for QUASAR and eight comparison methods, with error bars indicating standard deviations. **B** Mean root mean square error (RMSE) across the ten test runs, with error bars showing standard deviations. **C** Cell-type-specific Pearson correlation and RMSE, with the best-performing method for each cell type highlighted in bold and second-best method underlined. **D** Mean and standard deviations for Jensen-Shannon distance (JSD) across the ten runs.

### QUASAR ranks among the best-performing methods across real-bulk datasets

We evaluated QUASAR on eight real-bulk benchmark datasets with matched flow-cytometry measurements using a common single-cell PBMC reference. These included two microarray datasets, GSE107990 and GSE65133, and six RNA-seq datasets. SDY67 was evaluated both as the PBMC1 subset used in previous benchmarks and as the expanded cohort. Performance was assessed using Pearson correlation and RMSE averaged across five defined immune cell populations and an unclassified (‘unknown’) category, together with sample-wise JSD (**Fig. 3**).

**Fig. 3.**
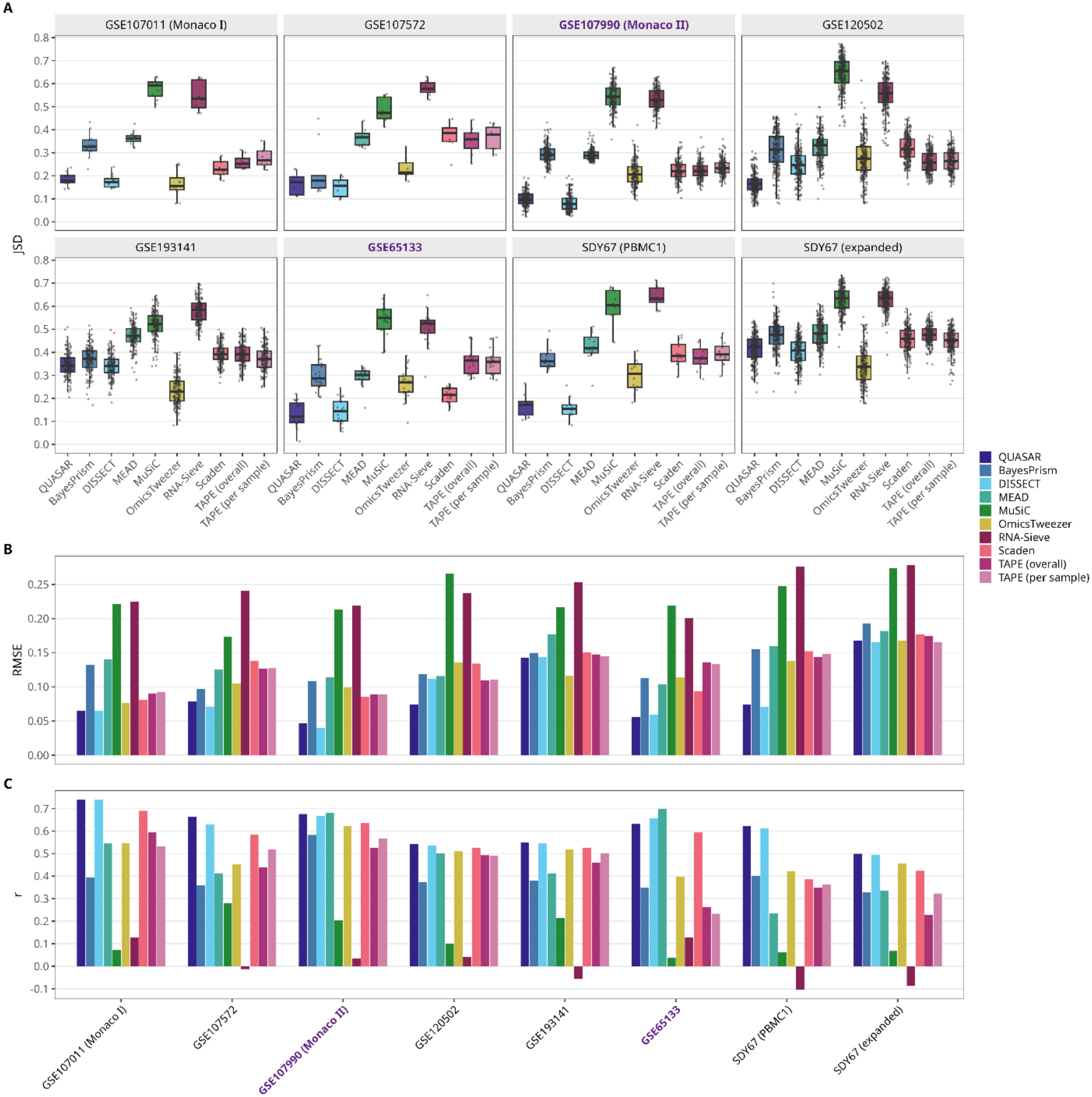
Performance on real bulk. Agreement between predicted cell-type proportions and flow-cytometry measurements across real bulk datasets. **A** Sample-wise Jensen-Shannon distance (JSD) between estimated and measured proportions, displayed separately for GSE107011 (Monaco I), GSE107572, GSE107990 (Monaco II), GSE120502, GSE193141, GSE65133, SDY67 (PBMC1), and the expanded SDY67 cohort. SDY67 (PBMC1) is the subset used in the Scaden and DISSECT studies, whereas SDY67 (expanded) contains the complete ImmPort cohort. **B** Mean root square error (RMSE) across cel types for each dataset. **C** Mean Pearson correlation coefficient (*r*) across cell types for each dataset. Purple dataset labels show microarray measurements (GSE107990 and GSE65133). All remaining datasets are bulk RNA-seq.

QUASAR consistently ranked among the best-performing methods across datasets and measurement platforms. It achieved the highest mean Pearson correlation in six of eight datasets and ranked among the top three methods for correlation and mean JSD in all eight datasets. For mean RMSE, QUASAR ranked among the top three in seven datasets, achieving the lowest values in GSE107011, GSE120502, and GSE65133 (**Fig. 3A-C**). In GSE107011, QUASAR and DISSECT yielded nearly identical correlations (0.7397 and 0.7395) and RMSE values (0.0648 and 0.0654). QUASAR also achieved the highest mean correlation in GSE107572, GSE193141, and both SDY67 datasets. The clearest advantage across metrics occurred in GSE120502, where QUASAR achieved the highest mean correlation (0.542), lowest mean RMSE (0.074), and lowest mean JSD (0.163). The corresponding values for the next-best methods were 0.535 for correlation, 0.110 for RMSE, and 0.247 for JSD. QUASAR also performed well on the microarray datasets. In GSE65133, QUASAR had the lowest mean RMSE (0.056) and JSD (0.133), while ranking third for correlation. In GSE107990, it ranked second across all three metrics, with a mean correlation of 0.676, RMSE of 0.047, and JSD of 0.099.

Cell-type-specific results supported this performance across defined immune populations (**Additional file 2**). In GSE120502, QUASAR yielded the lowest RMSE for CD4+ T cells, CD8+ T cells, and NK cells, and the highest correlations for CD8+ T cells and NK cells. In GSE65133, it ranked first for RMSE in B cells, CD4+ T cells, CD8+ T cells, and monocytes. Correlations for CD4+ T cells, CD8+ T cells, and NK cells were 0.916, 0.824, and 0.865, respectively, exceeding those of other methods. QUASAR also provided the highest correlations for B cells, CD8+ T cells, and NK cells in GSE193141, and for B cells, CD4+ T cells, and CD8+ T cells in expanded SDY67. Across methods, the unclassified (‘unknown’) category showed weaker and less consistent correlations than the defined immune populations, with near-zero or negative correlations in several datasets (**Additional file 2**). The low correlations for the unclassified category lowered the mean correlations (**Fig. 3C**).

### QUASAR separates epistemic and aleatoric uncertainty in cell-type proportion estimation

To motivate uncertainty estimation in cell-type deconvolution, we assessed the reliability of point estimates from deep-learning methods by examining model-fitting variability. Model-fitting variability offers a straightforward demonstration because repeated fits on identical data isolate stochastic differences introduced during parameter initialization, minibatch order, and the optimization trajectory. In the condition-matched COVID-19 pseudobulk benchmark, each model was trained 10 times with random seeds while the training data and test data remained fixed (**Additional file 1: Fig. S3**). For each sample and cell type model-fitting variability was quantified as the range between the maximum and minimum predicted proportion across seeds. One percentage point corresponds to an absolute proportion difference of 0.01. Across datasets, median prediction ranges were 5.38 (4.88-5.48) percentage points for TAPE overall and 5.53 (5.33-5.70) for TAPE high-resolution mode, compared with 2.99 (2.89-3.06) for OmicsTweezer, 1.62 (1.62-1.65) for Scaden, and 1.02 (0.99-1.03) for DISSECT. For TAPE overall, the 90^th^ percentile reached 20.06 percentage points, whereas median ranges for the ensemble-based methods remained below 5 percentage points. A range of 5 percentage points represents a substantial disagreement between repeated fits even for abundant populations, while a range of 1 percentage point equals the abundance of a cell type representing 1%. The ensemble reduced but did not eliminate this variation, and none of these methods indicate that repeated fits could produce different estimates. Independent runs on identical data can therefore yield different cell-type proportions, limiting reproducibility and potentially leading to different conclusions about cell-type composition from the same data.

QUASAR detects this variation and incorporates it into its uncertainty estimates. On simulated data with known function values and Dirichlet label noise, QUASAR produced distinct confidence intervals (CI) and prediction intervals (PI). Across 10 fits using three signature matrices, CI coverage approached the nominal level at higher confidence levels, while PI covered the noisy observations conservatively (**Additional file 1: Fig. S4A**). Variation between fits was small, and coverage patterns were consistent across the three functions. Prediction intervals were wider than confidence intervals at all levels, reflecting the label noise accounted for by the PI (**Additional file 1: Fig. S4B**). To assess the contribution of each epistemic component, we recomputed confidence intervals using model-fitting variance alone, as captured by standard deep ensembles, and finite-training-data variance alone. At 95% nominal coverage, model-fitting variance alone covered approximately 60% of true values. Finite-training-data variance alone increased coverage to approximately 90%, while combining both components brought coverage close to nominal (**Additional file 1: Fig. S4A**). These results support incorporating uncertainty from finite training data alongside model-fitting variability (40). The remaining deviation from nominal CI coverage may reflect systematic estimation bias. Bias violates the unbiasedness assumption underlying the interval construction and has been identified as a cause of reduced CI coverage in bootstrapped deep ensembles (40).

### QUASAR improves uncertainty calibration on simulated COVID-19 pseudobulks

QUASAR achieved the closest agreement between nominal coverage (expected coverage) and observed coverage across the 10 pseudobulk datasets (**Fig. 4A**). The coverage curves were highly consistent, with observed coverage closely tracking the nominal coverage below 80%. At 95% expected coverage, QUASAR reached 0.910 (range 0.902 – 0.915) with an interval width of 0.206 (0.202-0.211; **Fig. 4B**). MEAD reached 0.55 coverage (range 0.529 – 0.562) with narrower intervals of 0.099 (range 0.094 - 0.101), whereas RNA-Sieve reached 0.44 coverage (range 0.431 - 0.446) with widths of 0.201 (range 0.184 – 0.211). QUASAR achieved higher coverage without uniformly wider intervals. Uncertainty estimates were available for every QUASAR prediction, while MEAD failed to return standard deviations for 1.89% of cell-type predictions, most often for CD8+ T, CD4+ T, and NK cells. At 95% expected coverage, the remaining undercoverage of QUASAR was concentrated in neutrophils and classical monocytes, while most cell types archived coverage near the expected level (**Additional file 1: Fig. S5**). The error patterns for both cell types were consistent with multicollinearity among related myeloid populations (**Additional file 1: Fig. S1**), where overlapping expression can shift signal between neutrophils, dendritic cells, and monocyte subsets. This led to underestimation of neutrophils at higher abundance and overestimation of classical monocytes at lower abundance. Multicollinearity is a known source of estimation error in cell deconvolution and may also affect uncertainty calibration. QUASAR nevertheless achieved higher coverage for neutrophils and classical monocytes than MEAD and RNA-Sieve.

**Fig. 4.**
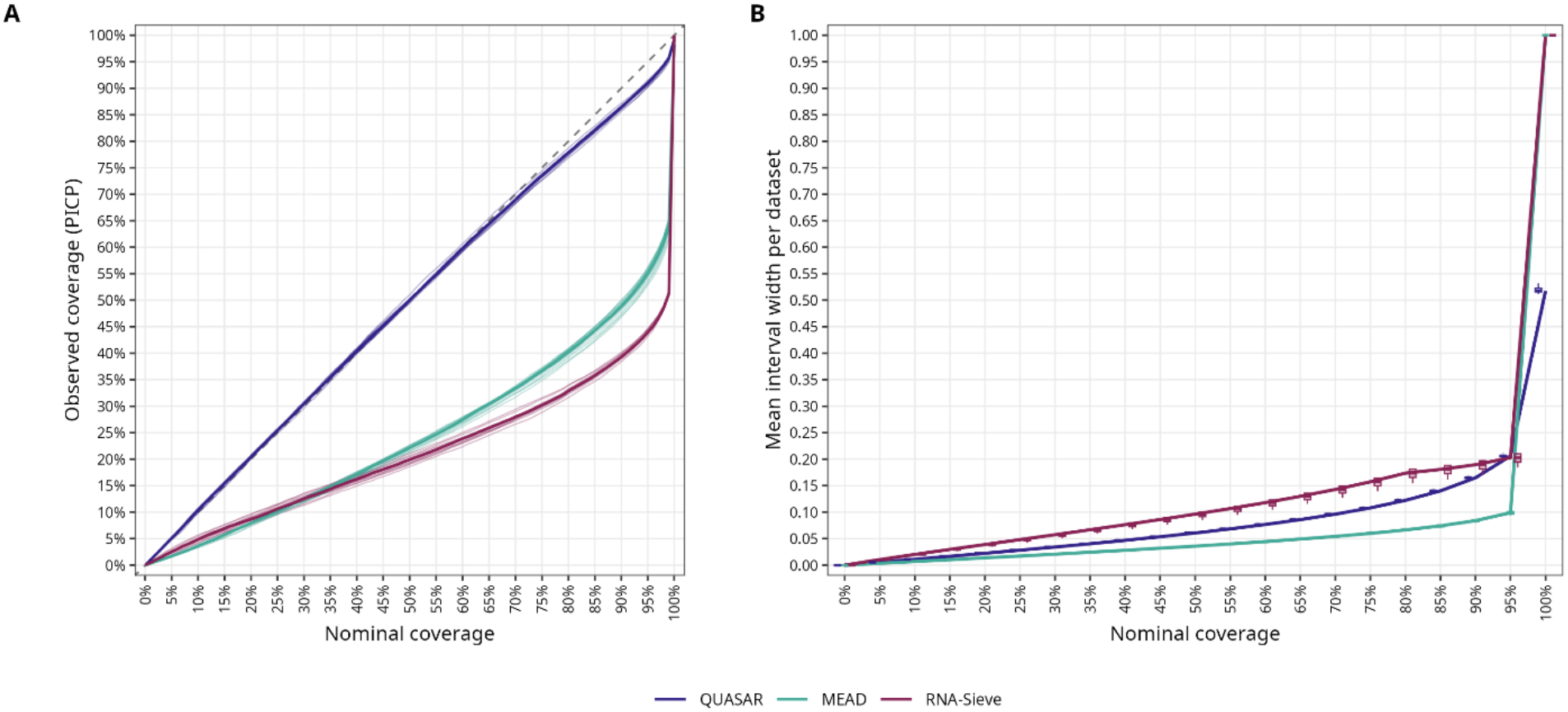
Calibration and interval width of uncertainty estimates across ten pseudobulk datasets. **A** Observed prediction interval coverage probability (PICP) across nominal coverage levels for QUASAR, MEAD, and RNA-Sieve. The median curve is overlaid on the individual dataset curves. The dashed diagonal marks exact agreement between observed and nominal coverage. **B** Median interval width across expected coverage levels, with boxplots showing variation across datasets.

### QUASAR prediction intervals have higher empirical coverage across most real-bulk datasets

On real bulk data, the prediction interval coverage probability (PICP) curves for QUASAR generally tracked nominal coverage more closely than those for MEAD and RNA-Sieve in GSE107011 and SDY67 (PBMC1) (**Fig. 5**). In GSE65133, QUASAR provided predominantly conservative coverage while maintaining narrower intervals than MEAD. MEAD followed nominal coverage more closely over part of the range, but its wider intervals did not prevent undercoverage at higher nominal levels. The interval-width curves complemented these calibration results. In SDY67 (PBMC1), QUASAR generally provided higher coverage with narrower intervals than MEAD, whereas higher coverage in GSE107011 was accompanied by wider intervals. RNA-Sieve showed substantial differences between datasets, its coverage remained well below nominal levels in GSE107011 and GSE65133; while SDY67 (PBMC1) showed overcoverage across much of the range. In the latter dataset, interval widths increased rapidly and spanned the full proportion range at nominal levels of 80% and above.

**Fig. 5.**
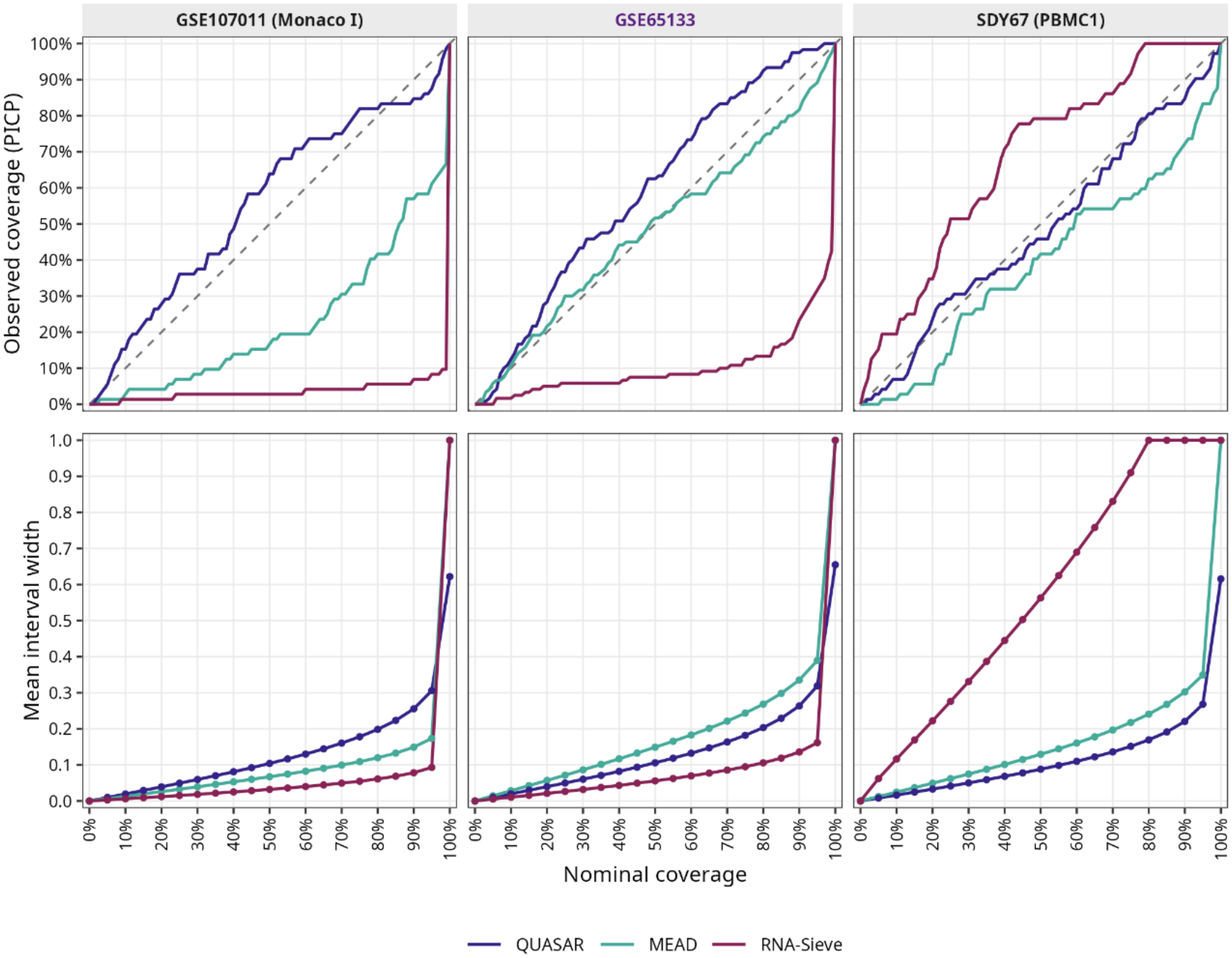
Calibration and interval width of uncertainty estimates on three real bulk datasets. **Top:** observed prediction interval coverage probability (PICP) across nominal coverage levels for QUASAR, MEAD, and RNA-Sieve in GSE107011 (Monaco I), GSE65133, and SDY67 (PBMC1), using flow cytometry as ground truth. The dashed diagonal indicates exact agreement between observed and nominal coverage. **Bottom:** mean interval width across the same nominal coverage levels. The purple dataset label marks the microarray dataset GSE65133, while GSE107011 and SDY67 are RNA-seq datasets.

In GSE107572 and GSE120502, observed coverage for QUASAR approached the diagonal at higher nominal levels, while GSE107990 showed predominantly conservative coverage (**Additional file 1: Fig. S6**). In GSE120502, QUASAR provided higher coverage than MEAD and RNA-Sieve over most intermediate and higher nominal levels. Interval widths remained similar to those of MEAD in these three datasets, with somewhat wider intervals in GSE107572 and GSE107990 and narrower intervals in GSE120502. In GSE193141 and the expanded SDY67 dataset, both QUASAR and MEAD showed undercoverage across most nominal levels. This coincided with larger point-estimation errors in the real-bulk benchmark (**Fig. 3**) and may partially reflect residual bias in the estimated cell-type proportions. QUASAR generally produced narrower intervals than MEAD in both datasets. RNA-Sieve showed pronounced undercoverage in GSE193141. In expanded SDY67, its curve lay above the diagonal over much of the range before falling below it at higher nominal levels. This higher coverage was accompanied by substantially wider intervals, approaching a mean width of 0.9, so the greater inclusion of measured proportions came with limited precision.

### QUASAR maintains higher deconvolution accuracy under condition-mismatched training

Condition mismatch was assessed by training the deconvolution methods on pseudobulks generated from healthy individuals from the same COVID-19 single-cell dataset and evaluating them on the COVID-19 test pseudobulks. This reflects a realistic setting in which healthy single-cell references are available from public atlases, whereas references matched to disease or treatment conditions are not. With domain adaptation, QUASAR had the lowest RMSE and JSD among the evaluated methods, while Pearson correlation was comparable to the highest observed correlations (**Additional file 1: Fig. S7**). Relative to the non-adaptive model, mean RMSE decreased by 14%, and the overall PICP curve followed nominal coverage more closely, particularly at intermediate levels (**Additional file 1: Fig. S8**). At 50% nominal coverage, median observed coverage increased from 36.8% to 47.7%. Cell-type-specific effects varied, with the clearest gains for plasmablasts and platelets (**Additional file 1: Fig. S9**). For plasmablasts, coverage at 95% increased from 71.8% to 88.9%. Although the overall mean interval width increased with adaptation, plasmablast and platelet intervals became narrower at this level, indicating that their higher coverage was accompanied by more precise intervals (**Additional file 1: Fig. S8B and S10**).

We also evaluated domain adaptation in real bulk data (**Additional file 1: Fig. S11**). DISSECT changed little across eight datasets, with mean differences of +0.003 in Pearson correlation, −0.0002 in RMSE, and +0.003 in JSD. Performance in TAPE adaptation mode deteriorated, with Pearson correlation decreasing in all datasets by 0.082 on average. OmicsTweezer showed the largest improvement. RMSE improved in seven datasets by 0.034 on average and JSD in all eight by 0.071, although Pearson correlation decreased slightly. GSE120502 was the only dataset with higher RMSE after alignment. OmicsTweezer results were stable across alignment weights (**Additional file 1: Fig. S12**). Every non-zero weight reduced RMSE in six of eight datasets, and JSD improved for most weights. However, GSE120502 showed higher RMSE at every weight, indicating that its deterioration was not caused by the selected alignment strength. We therefore decomposed the prediction error into sample-level variation and cohort-mean bias (**Additional file 1: Fig. S13**). In most datasets, alignment reduced prediction error by lowering sample-level error variation, while changes in mean bias were smaller (**Additional file 1: Fig. S13A**). GSE120502 showed the opposite pattern, alignment increased mean bias without reducing sample-error variation, resulting in higher prediction error. The predictions already matched the observed spread closely before alignment, leaving little excess variation to reduce (**Additional file 1: Fig. S13B**). Alignment instead pulled predicted cell-type means toward the pseudobulk training composition (**Additional file 1: Fig. S13C**). Alignment increased bias across cell-type predictions, with the largest increase observed for CD4+ T cells. This indicates that the effect of OmicsTweezer alignment depends on whether the reduction in excess prediction variance outweighs the shift toward the training composition. In GSE120502, the limited variance reduction did not compensate for the increase in bias. Such compositional shifts can arise when the target samples differ biologically from the training data, for example through disease- or condition-associated changes in cell-type abundance. Given that unsupervised alignment treats both technical expression differences and true compositional differences as shifts between latent distributions, it can introduce bias when the latter contributes substantially to the domain shift.

Therefore, QUASAR conditions feature alignment on whether target samples exhibit a shared expression shift after accounting for composition. In GSE120502, alignment was disabled in all ensemble members, and adaptation proceeded through predictive consistency alone. Compared with QUASAR without adaptation, mean correlation increased from 0.525 to 0.542, RMSE decreased from 0.107 to 0.074, and JSD decreased from 0.257 to 0.163 (**Fig. 6**). The RMSE reduction was largest for CD4+ T cells (0.252 to 0.125), the population most affected by alignment-induced bias in OmicsTweezer. Across eight datasets, QUASAR was the only evaluated method for which adaptation improved all three dataset-level metrics in every dataset (**Fig. 6; Additional file 1: Fig. S11**). QUASAR’s average correlation increase of 0.043 exceeded the small change observed for DISSECT, while adaptation reduced average correlation in OmicsTweezer and TAPE. QUASAR also showed the largest average reduction in JSD (0.097, compared with 0.071 in OmicsTweezer) and the average RMSE reduction was comparable to that of OmicsTweezer (0.032 versus 0.034), with improvement in all eight datasets. Cell-type-specific improvements supported the gains in overall performance. Adaptation increased correlation in 36 of 48 comparisons and reduced RMSE in 32, including lower CD4+ T-cell RMSE in every dataset and lower CD8+ T-cell RMSE in seven (**Fig. 6**). The benefits varied across populations, with some cell-type-specific metrics worsening in error despite improved dataset-level averages. Similar variation was observed for the other adaptation methods (**Additional file 1: Fig. S11**).

**Fig. 6.**
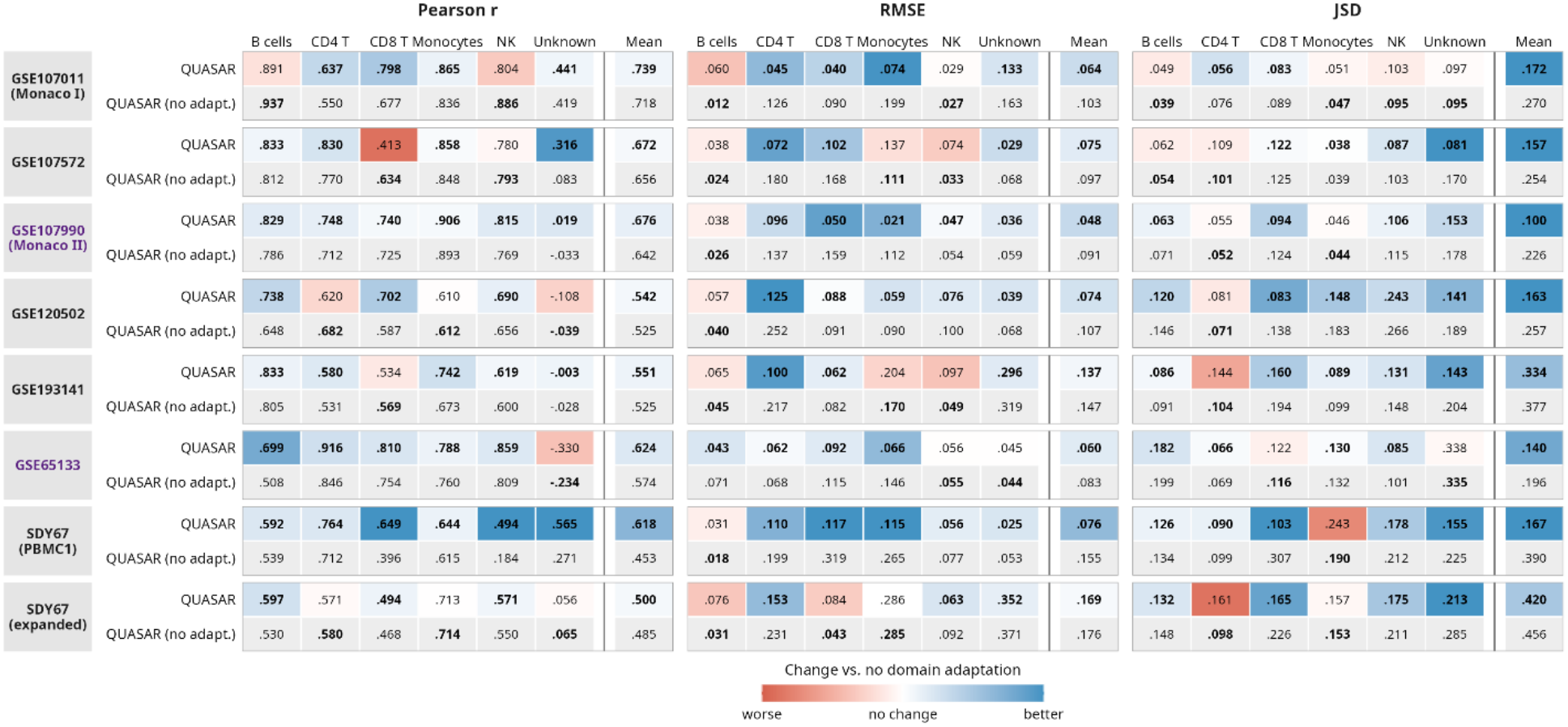
Effect of domain adaptation on QUASAR performance in real bulk data. Paired rows compare QUASAR with predictive consistency and gated feature alignment against QUASAR with both adaptation components disabled (‘no adapt.’). Columns show Pearson correlation, root mean square error (RMSE), and Jensen-Shannon distance (JSD) for five defined immune populations and the unclassified (‘unknown’) category. The ‘Mean’ columns report correlation and RMSE averaged across these six categories, and sample-wise JSD averaged across samples. Cell-type-specific JSD compares predicted and measured proportion vectors across samples. Numbers show metric values, with better results within each pair shown in bold. Blue shading indicates improvement with adaptation, red indicates deterioration, and white indicates no change. Gray is the baseline with no adaptation. Purple dataset labels identify microarray measurements. The remaining datasets contain RNA-seq measurements. SDY67 is shown separately for the PBMC1 subset and the expanded cohort.

### QUASAR gene attributions recover immune cell-type markers in real bulk data

We examined gene-level attributions in GSE107011 and GSE120502, ranking genes by their contributions to the predicted distributions and displaying their signed contributions to predicted cell-type proportions (**Additional file 1: Figs. S14 and S15**). The datasets shared 18 of the 20 highest-ranked genes for both B cells and NK cells, including CD19 and CD79A for B cells and KLRF1 and KLRC1 for NK cells. CD8A, CD8B, and LINC02446 ranked among the six most influential genes for CD8+ T cells in both datasets. For monocytes, 12 of the top 20 genes were shared, with FCGR1A ranked first in both datasets. Highly ranked genes outside the known marker sets included genes involved in cell differentiation and immune function. B-cell ranking included EBF1, a regulator of B-cell differentiation, and BLNK, an adaptor involved in B-cell receptor signaling (46,47). NK-cell ranking included XCL1 and XCL2, chemokines associated with NK-dendritic-cell communication, and KIR2DL3, an inhibitory receptor involved in HLA-C recognition (48,49). Monocyte ranking included the IgG receptor FCGR1A, which participates in phagocytosis, and VSTM1, which encodes an inhibitory receptor regulating myeloid-cell activation (50,51). ICOS and CTLA4, which mediate T-cell costimulation and inhibitory regulation, respectively, occurred among the top 20 genes for CD4+ T-cell predictions in both datasets (52).

Attribution importance distinguished known markers from other model genes across all five evaluated immune populations, with ROC AUCs of 0.910 – 0.999 across the 10 dataset-cell-type comparisons (permutation P < 0.0005 for each comparison). All listed B-cell and NK-cell markers had their highest importance percentile for the corresponding cell type in both datasets (**Additional file 1: Fig. S16A**). All 12 B-cell markers and all 10 NK-cell markers occurred among the top 100 genes in both datasets. Monocyte marker recovery within the top 100 reached four of 12 markers in GSE107011 and eight of 12 in GSE120502. T-cell markers were distributed more broadly through the rankings, although recovery exceeded the random-ranking expectation for all five populations (**Additional file 1: Fig. S16C**). For every listed marker with sample-level attributions, higher expression was associated with a more positive contribution to the corresponding predicted cell-type proportion. Median Spearman correlations between expression and attribution ranged from 0.938 to 0.994 across cell types and datasets (**Additional file 1: Fig. S16B**).

### QUASAR remains robust under expression shifts and variation in cell-type abundance

Robustness was evaluated by comparing methods under reference cell-type omissions, expression shifts and changes in cell-type abundance (**Additional file 1: Fig. S17**). Removing individual cell types increased RMSE for every method (**Additional file 1: Fig. S17A-B**). For QUASAR, RMSE increased by approximately 0.02 across omissions, comparable to the increase observed for other methods, while correlations among the remaining cell types changed little, with losses generally below 0.03. Under expression shifts, QUASAR maintained the lowest RMSE across all tested conditions (**Additional file 1: Fig. S17C-H**). Performance remained close to baseline under weak shifts, with larger changes as shift strength increased. When all genes were affected, RMSE increased by 0.007 under weak shifts, 0.021 under medium shifts and 0.046 under strong shifts relative to the unmodified baseline. The strongest shift reduced Pearson correlation by 0.15, although correlation remained among the highest observed. Changes in cell-type abundance had little effect on overall estimation error for QUASAR, which maintained the lowest overall RMSE across all tested rarity levels (**Additional file 1: Fig. S17I-J**). Error for the designated rare population depended on its abundance. BayesPrism had the lowest MAE at proportions below 1%, whereas QUASAR had the lowest error at proportions of 3-10%, with values of 0.013 – 0.021.

### QUASAR recovers known disease-associated changes in immune-cell composition in HIV and COVID-19 PBMC cohorts

Beyond benchmarking against measured cell-type proportions, we applied QUASAR to independent disease cohorts without per-sample ground truth to assess recovery of reported composition changes (**Fig. 7**). For HIV, training pseudobulks were generated from an annotated PBMC single-cell reference comprising ART-treated patients with HIV and uninfected controls. Applied to acute HIV infection and HIV-negative controls, QUASAR estimated median CD4/CD8 ratios of 1.54 in controls and 0.58 in patients with HIV, compared with reported whole-blood flow-cytometry medians of 1.62 and 0.50 (4). Neither group differed significantly from the reported median (p=0.46 and p=0.50, respectively, **Fig. 7A**). Most HIV samples had 95% confidence intervals below the respective control medians for CD4+ T cells and above them for CD8+ T cells, whereas these patterns were less frequent among controls (**Fig. 7B**). For COVID-19, we reused the healthy and COVID-19 training data from the condition-matched and condition-mismatched benchmarks and evaluated two independent PBMC cohorts, GSE152418 and GSE161918, including healthy donors and patients with moderate, severe and critical disease. Severe COVID-19 has been associated with lymphopenia and reduced circulating T-cell and NK-cell frequencies (2). Estimated lymphocyte proportions were lower in patients with critical COVID-19 than in healthy donors and patients with moderate and severe disease (p=0.011, 0.003 and 0.050). Patients with severe COVID-19 had lower proportions than those with moderate disease (p=0.018) but did not differ significantly from healthy donors (p=0.39). NK-cell proportions were lower in patients with critical COVID-19 than in healthy donors (p=0.022), with no other significant pairwise differences (**Fig. 7C**). Lymphocyte confidence intervals lay entirely below the cohort-specific healthy median for some patients with critical COVID-19. Intervals of healthy donors fell on both sides of this median, consistent with between-donor variation (**Fig. 7D**). The reported reductions were most apparent as a group-level shift in patients with critical COVID-19. Gene-level attributions linked the predicted cell-type proportions to biologically relevant genes (**Additional file 1: Fig. S18**). Regulatory and activation-associated genes, including CTLA4, FOXP3, IL2RA, ICOS and CCR4, contributed to CD4+ T-cell estimates (53), while CD8-associated genes contributed negatively. CD8+ T-cell estimates involved established markers CD8A and CD8B, alongside CD8B2 and LINC02446. Contributions to NK-cell estimates included NK-associated receptors and markers KIR2DL1, KIR2DL3, KIR2DL4, KLRF1, NCAM1 and NCR1 (54). Variation between ensemble members was small relative to attribution magnitude, suggesting consistent gene contributions across the ensemble.

**Fig. 7.**
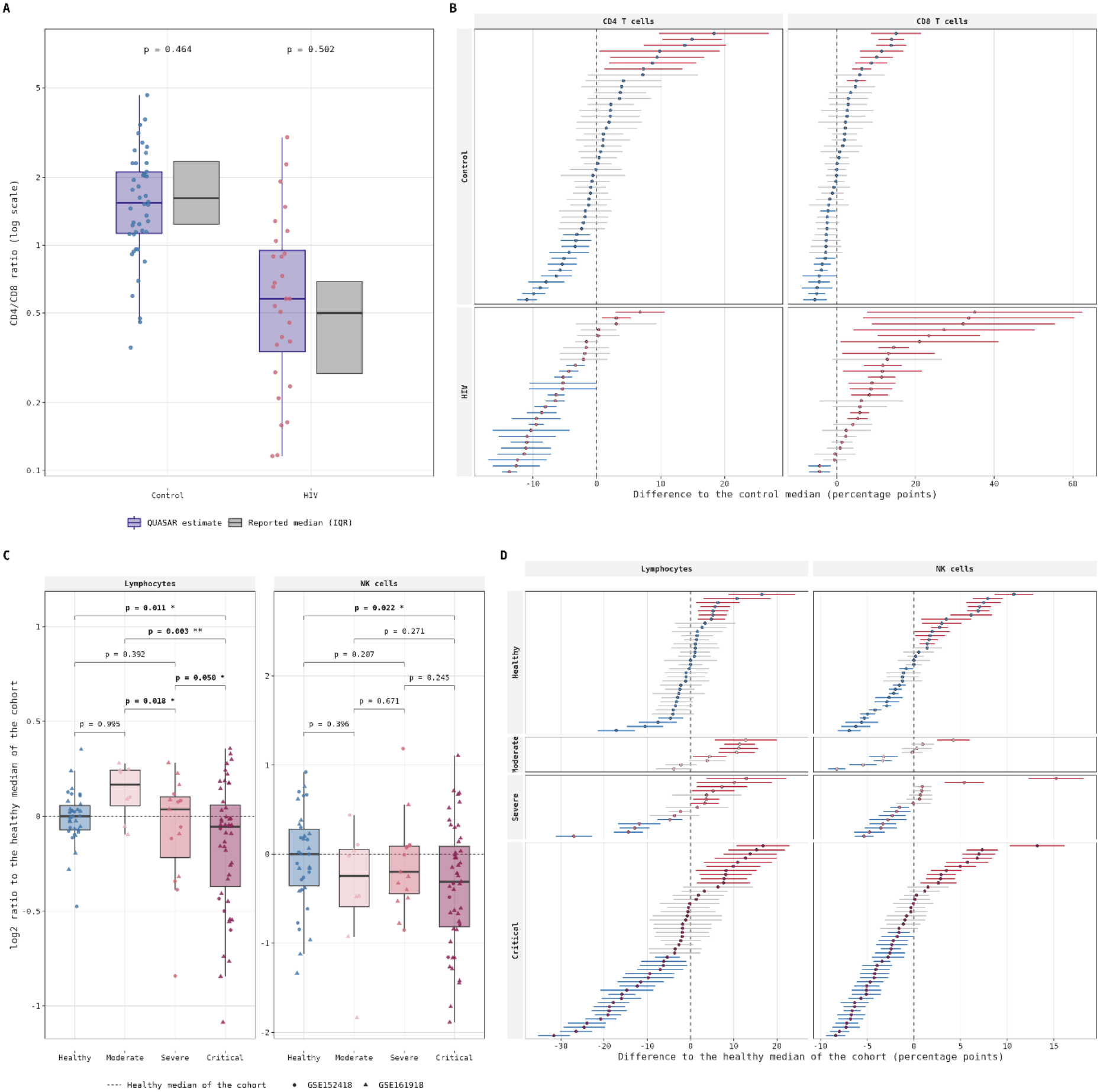
Recovery of known disease-associated changes in immune-cell composition by QUASAR in HIV and COVID-19 PBMC cohorts. **A** Estimated CD4/CD8 ratios in controls and people with HIV (logarithmic scale). Purple boxes and points represent QUASAR estimates. Gray boxes represent published whole-blood flow-cytometry medians and interquartile ranges. One-sample Wilcoxon signed-rank tests compare log-transformed ratios with the log-transformed reported median. **B** CD4+ and CD8+ T-cell estimates with 95% confidence intervals (CI), expressed as percentage-point differences from the control median and sorted within groups. Point fill identifies controls (blue) and HIV (red). Interval colors indicate CIs entirely below (blue), overlapping (gray), or entirely above (red) the control median. **C** Lymphocyte and NK-cell estimates by severity, expressed as log2 ratios to cohort-specific healthy medians. Circles denote GSE152418 and triangles GSE161918. ICU samples from GSE152418 are classified as critical. Brackets show all pairwise comparisons using one-sided van Elteren tests on donor means, stratified by cohort and sequencing batch, testing lower values with greater severity. P-values below 0.05 are bold and asterisks indicate p<0.05 (*), p<0.01 (**), and p<0.001 (***). **D** Corresponding sample estimates and 95% CIs as percentage-point differences from cohort-specific healthy medians, grouped by severity. Point fill indicates severity, and interval colors follow B. Dashed lines in B and D mark the reference medians.

### Native R implementations reproduce the predictive behavior of Python deconvolution methods

Most deep-learning deconvolution methods are available only in Python, whereas many experimental transcriptomics workflows use R. Therefore, we developed native R implementations of Scaden, TAPE, DISSECT, and OmicsTweezer, with Seurat and SingleCellExperiment objects supported as input. The R implementations closely reproduced the original Python predictions across 10 datasets and 10 independent runs per dataset (**Fig. 8A-E**). R-Python prediction correlations ranged from 0.959 for TAPE overall adaptation mode to 0.997 for DISSECT, with MAE values of 0.006-0.019. Accuracy against known proportions was also preserved (**Fig. 8F-H**). Mean paired R-Python differences in Pearson correlation, RMSE, and JSD were below 0.005, and their 95% confidence intervals remained within the 0.01 equivalence margin (**Fig. 8I-K**). An absolute difference of 0.01 in a cell-type proportion corresponds to one percentage point and is most consequential for populations below 1%. The original Python implementations already showed limited reliability in this abundance range, so cross-language discrepancies were unlikely to be the dominant error source. In **Fig. 8F-H**, R and Python performance distributions were similar for most methods, with the clearest difference observed for TAPE in Pearson correlation. To determine whether these differences reflected the implementation or stochastic refitting, we compared R-Python variation with repeated runs within each implementation (**Additional file 1: Fig. S19**). Cross-language variation did not exceed within-language variation, showing that the remaining R-Python differences were no larger than those obtained by rerunning the same implementation. The R implementations therefore reproduced the Python methods within their inherent run-to-run variability rather than introducing additional systematic variation. TAPE has the greatest run-to-run variation in both languages, consistent with **Additional file 1: Fig. S19**, where repeated fits on identical data produced the largest differences in predicted proportions for TAPE. Cell-type-specific expression (CSE) estimates were also compared for TAPE and DISSECT. TAPE jointly estimates cell-type proportions and CSE profiles, whereas DISSECT estimates CSE with a separate model that uses predicted target-bulk proportions as input. Ground-truth proportions were therefore supplied to both DISSECT implementations so that expression differences reflected implementation rather than proportion-estimation error. R-Python correlations were 0.973 for TAPE overall, 0.957 for TAPE high-resolution, and 0.927 for DISSECT, with comparable performance against known expression signatures (**Additional file 1: Fig. S20**).

**Fig. 8.**
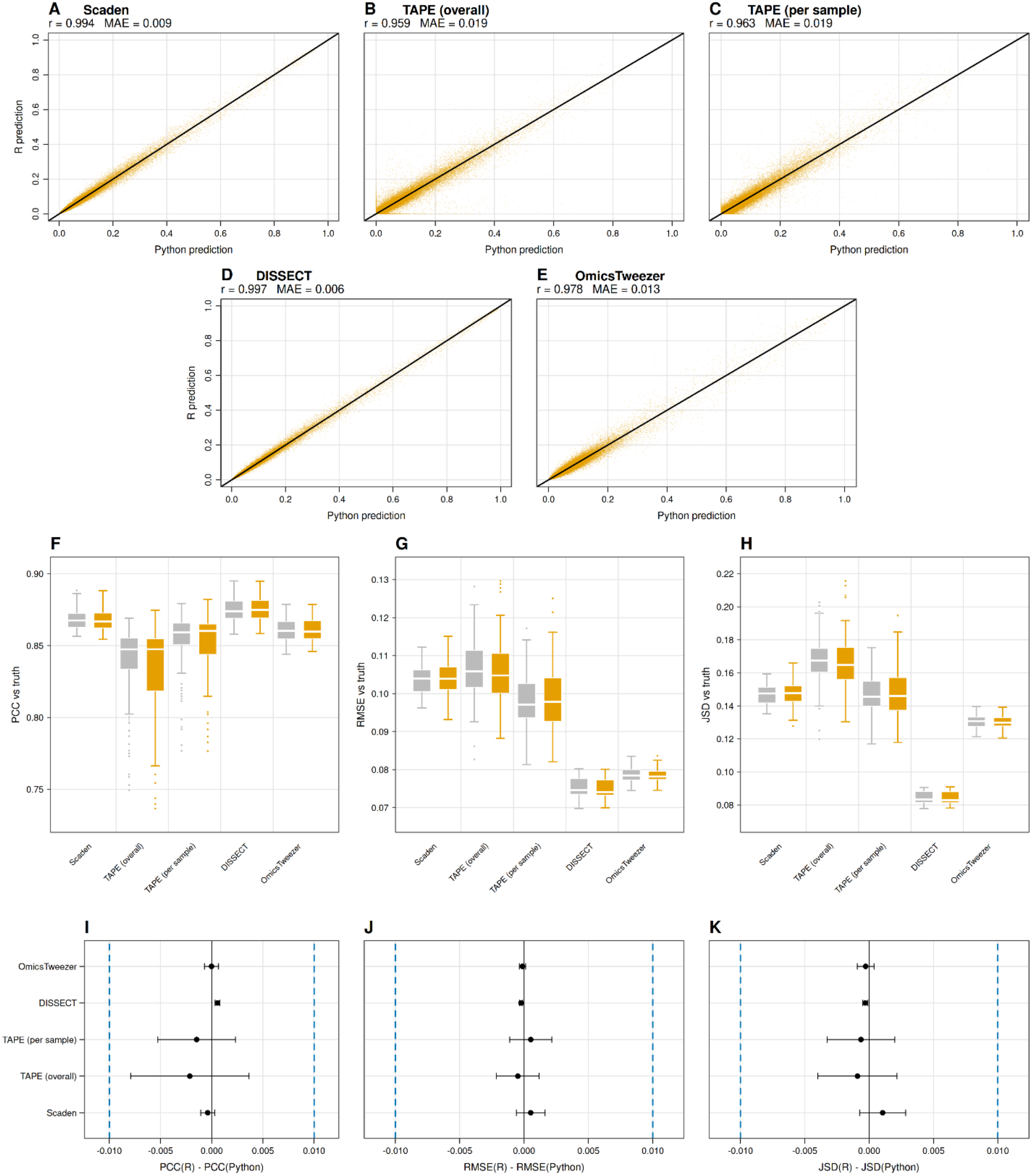
Prediction concordance and performance equivalence between R and Python implementations. **A-E** Agreement of predicted cell-type proportions for DISSECT, OmicsTweezer, Scaden, TAPE overall, and TAPE high-resolution (per sample) across 10 datasets and 10 seeds. The diagonal marks exact agreement, with Pearson correlation and mean absolute error (MAE) shown. **F-H** Accuracy against ground truth measured by Pearson correlation, root mean square error (RMSE), and Jensen-Shannon distance (JSD). Boxes summarize 100 values per implementation, with Python in gray and R in orange. **I-K** Paired R-Python differences in the same metrics for each dataset and seed. Points show mean differences, bars the 95% confidence intervals, the solid line zero, and dashed lines the ± 0.01 equivalence margin.

### QUASAR processes larger datasets faster than competing uncertainty quantification methods

QUASAR required less total runtime than MEAD and RNA-Sieve at larger test-set sizes and was also faster than BayesPrism. For 5,000 test pseudobulks, median runtime across three runs was 29.09 minutes (range 27.52 – 29.33) for QUASAR, including preprocessing and training, compared with 3.46 hours (range 3.45 – 3.49) for RNA-Sieve and 11.83 hours (range 11.57 – 11.84) for BayesPrism. Across the tested sizes, QUASAR was faster than BayesPrism at 250 or more test samples, RNA-Sieve at 600 samples and MEAD at 700 samples (**Additional file 1: Fig. S21A**). MEAD runtime increased 5.3-fold from 1,000 to 2,000 test samples and a further 4.4-fold at 3,500 samples, reaching 20.53 hours (range 20.51 – 20.56). Extrapolation from the largest completed test sets estimated 50 hours for 5,000 samples, so runtime could only be reported up to 3,500 samples within the two-day high performance computing limit. Expanding the training set from 100 to 20,000 pseudobulks produced little overall change in QUASAR runtime, with medians of 25.84 (range 24.38 – 26.48) and 26.41 (range 25.49 – 26.61) minutes at the two endpoints (**Additional file 1: Fig. S21B, F**). Methods restricted to point estimation completed deconvolution faster, consistent with the additional computation required for ensemble training and late-stage retraining in QUASAR. Predicting proportions for 5,000 test samples took 93.09 seconds (range 92.45 – 94.04) (**Additional file 1: Fig. S21E**). Regression estimates indicated a mean fitted change of 10.5 milliseconds per additional test sample, compared with 2.498 seconds for RNA-Sieve, 8.44 seconds for BayesPrism, and 19.10 seconds for MEAD (**Additional file 1: Fig. S21G**). Memory requirements increased in both training and test size. Mean peak RAM reached 14.26 GiB (range 14.14 – 14.35) for 5,000 test samples and 14.909 GiB (range 14.898 – 14.911) for 20,000 training samples (**Additional file 1: Fig. S21C-D**). The corresponding fitted increases were 1.874 MiB (range 1.854 – 1.886) per additional test sample and 0.564 MiB (range 0.557 – 0.567) per additional training sample (**Additional file 1: Fig. S21H**).

## Discussion

In this work, we present QUASAR, which formulates cell-type deconvolution within an evidential deep-learning framework, with late-stage resampling accounting for finite training-data uncertainty and domain adaptation addressing condition mismatch. Cell-type deconvolution infers cellular composition from bulk transcriptomic data, but its estimates depend on how well the available reference matches the target samples. In infectious disease research, single-cell references from samples infected with the same virus are often unavailable, requiring references from other conditions. Infection-related transcriptional shifts introduce expression differences between the reference and bulk samples that can lead to biased cell-type proportion estimates (55). Several strategies have been proposed to address reference-target mismatch (13,14,27,28). QUASAR combines predictive consistency with feature alignment conditioned on evidence of a shared expression shift after accounting for composition. Our approach had the highest overall accuracy in the condition-matched pseudobulk benchmark and was among the most accurate methods across real-bulk datasets (**Figs. 2 and 3**). Under healthy-reference/COVID-19-target mismatch, adaptation reduced RMSE relative to the non-adaptive model and retained the lowest RMSE and JSD among the evaluated methods (**Additional file 1: Fig. S7**). Adaptation also improved all three dataset-level accuracy metrics across the eight real-bulk evaluations (**Fig. 6**). Correcting reference-target expression differences nevertheless requires preserving variation that reflects biological differences in cellular composition. The OmicsTweezer results indicated that the benefit of feature alignment depends on whether reduced error variation outweighs the bias introduced by pulling predictions toward the training composition. Alignment reduced errors were observed in most datasets. In GSE120502, however, predictions already approximated the observed spread before alignment, leaving little excess variation to reduce. Alignment instead shifted predicted cell-type means toward the training composition, increasing bias across the tested alignment weights (**Additional file 1: Figs. S11-S13**). This pattern is consistent with alignment treating biological composition differences as expression discrepancies to be corrected. QUASAR avoided this effect by disabling feature alignment while retaining predictive consistency (**Fig. 6**). This safeguard limits harmful alignment but does not establish how to correct expression shifts when they coexist with substantial compositional shifts. Future domain-adaptation methods should distinguish these contributions and preserve composition-related structure during alignment. Conditional Operator Discrepancy (56) provides a precedent in regression by aligning representations conditional on continuous outputs, although its suitability for compositional deconvolution remains to be evaluated.

Uncertainty quantification has received less attention in cell-type deconvolution, where most methods still return only point estimates. Existing approaches that report uncertainty are based on statistical models and do not account for condition-dependent reference mismatch (10,29). Deep-learning deconvolution methods have so far focused on point predictions and do not provide cell-type-specific uncertainty estimates. Uncertainty estimation in these models must account for variation from stochastic model fitting and finite training data. Deep ensembles capture the former, whereas the latter requires repeated fitting on alternative or resampled training data, which is computationally expensive. Uncertainty quantification that aims to cover the true cell-type proportions of individual samples would further require the model to estimate uncertainty around its own predictions. QUASAR combines ensemble-based model-fitting variance with finite-training-data variance estimated through late-stage resampling and a Dirichlet component representing aleatoric uncertainty. The simulation benchmark showed that model-fitting variability alone did not adequately describe uncertainty around the estimated function. Incorporating finite-training-data variance brought confidence-interval coverage closer to nominal, supporting its inclusion even when predictions are averaged across ensemble members (**Additional file 1: Fig. S4A**) (40). The wider prediction intervals accounted for variation across noisy targets beyond uncertainty about underlying function (**Additional file 1: Fig. S4B**). This distinction allows uncertainty in the estimated function to be considered separately from the additional variation represented by the predictive distribution. Across pseudobulk and real-bulk evaluations, QUASAR generally had higher coverage than the competing methods without uniformly wider intervals (**Figs. 4 and 5, Additional file 1: Fig. S6**). Under condition mismatch, adaptation improved coverage relative to the non-adaptive model. Higher coverage accompanied narrower intervals for plasmablasts and platelets at the 95% nominal level, indicating that reducing error can improve coverage without increasing interval width (**Additional file 1: Figs. S9-S10**). Systematic estimation bias can reduce coverage even when both epistemic components are included. Ensemble members may produce similar predictions while sharing an offset from the true value, so the estimated variability does not fully capture the prediction error. The mechanism may contribute to the remaining deviation in simulated CI coverage and has also been reported for bootstrapped deep ensembles (40). In GSE193141 and expanded SDY67, lower prediction-interval coverage accompanied monocyte overestimation and underestimation of the unclassified fraction, with similar discrepancies for MEAD (**Fig. 3, Additional file 1: Fig. S6**). These findings illustrate how systematic prediction bias can affect interval coverage across methods.

Gene-level attributions linked QUASAR predictions to established markers and genes involved in immune-cell differentiation and function. Marker recovery exceeded random expectations across the evaluated populations, and attribution patterns were consistent across datasets and ensemble members (**Additional file 1: Figs. S14-S16 and S18**). These analyses make the expression signals underlying predictions accessible for biological inspection. Recovery of HIV- and COVID-19-associated composition changes further supported application to independent disease cohorts (**Fig. 7**).

Weak expression signals and similarity between cell types also affect proportion estimation and uncertainty coverage. Neutrophils and classical monocytes were challenging in the pseudobulk benchmark, where low transcript abundance and overlapping myeloid expression profiles coincided with estimation errors and reduced coverage (**Fig. 2, Additional file 1: Figs. S1, S2 and S5**). The rarity benchmark likewise showed that low overall error does not imply accurate estimation of every low-abundance population (**Additional file 1: Fig. S17**). Hierarchical deconvolution could address these difficulties by estimating broader populations before resolving related subtypes (45,57). Hierarchically coherent Dirichlet predictions have also been demonstrated in deep learning models, providing a basis for extending QUASAR to hierarchical cell-type structures (31).

Incomplete references remain another limitation. Removing cell types increased error for all methods, although correlations among remaining populations changed little for QUASAR (**Additional file 1: Fig. S17**). Several deep-learning methods include strategies to reduce the influence of unrepresented populations (14,58). However, their predictions still describe the relative abundance of the modeled cell types rather than their abundance in the complete tissue mixture. This can be addressed by modeling the unexplained fraction of the mixture directly, as done by EPIC (59) and ADTD (27) through an explicit unknown component. Extending QUASAR in this direction could account for missing populations and provide a measure of reference uncertainty. Accurate deconvolution depends on well-characterized single-cell references and reliable cell-type annotations. Biases introduced during upstream single-cell analysis can therefore propagate into the resulting proportion estimates (60,61). Continued improvements in single-cell profiling and annotation should improve the accuracy of methods such as QUASAR.

QUASAR quantifies uncertainty in cell-type proportions but not in cell-type-specific expression. Extending the framework to expression deconvolution would require uncertainty in the estimated proportions to be propagated into the expression estimates rather than treating the proportions as fixed. The native R implementations of Scaden, TAPE, DISSECT and OmicsTweezer allow these methods to be used within Seurat and SingleCellExperiment workflows. Their predictive accuracy was preserved, and cross-language differences remained within the variation observed between repeated fits of the same implementation (**Fig. 8, Additional file 1: Fig. S19**). Uncertainty estimation increases computational cost because QUASAR trains multiple models and performs late-stage retraining. Methods restricted to point estimation completed deconvolution faster. Nevertheless, QUASAR required less total runtime than MEAD, RNA-Sieve and BayesPrism at larger test-set sizes, with ensemble training accounting for much of the initial cost (**Additional file 1: Fig. S21**).

## Conclusion

QUASAR is the first evidential deep-learning approach for the cell-type deconvolution task. It combines model-fitting and finite-training-data uncertainty with aleatoric uncertainty to distinguish confidence intervals from prediction intervals. Across condition-matched and mismatched benchmarks and real-bulk datasets, QUASAR combines high deconvolution accuracy with generally higher interval coverage than competing methods. Composition-aware adaptation reduced estimation error, while gene-level attributions linked predictions to biologically relevant expression signals. Estimation and uncertainty coverage were most reliable for sufficiently abundant and transcriptionally distinct cell types, with closely related and rare populations remaining challenging. The accompanying native R implementations make established deep-learning deconvolution methods accessible within R-based transcriptomics workflows.

## Methods

The Methods follow the QUASAR workflow from model formulation to training and evaluation. The subsection of this part is as follows: ‘The QUASAR framework’ presents the evidential Dirichlet model and uncertainty quantification. ‘Domain adaptation’ describes how predictive consistency and latent-space alignment address source-target shifts. ‘Gene-level attribution of predicted cell-type proportions and Dirichlet uncertainty’ details the explainable AI analysis implemented in QUASAR for gene contributions to predicted proportions and uncertainty. ‘Processing of bulk data, architecture, and parameters’ defines the QUASAR network, input processing, and training settings. ‘Datasets and pseudobulk generation’ covers the evaluation datasets and pseudobulk generation used in the benchmarks. ‘Simulation benchmark for confidence and prediction intervals’ describes simulations with known function values for evaluating confidence-interval coverage and noisy targets for evaluating prediction-interval coverage. ‘Cell-type deconvolution methods used for benchmarking’ summarizes the comparison methods. ‘Evaluation metrics’ defines the performance and uncertainty measures. ‘Robustness analysis’ evaluates performance under reference incompleteness, expression shifts, and cell-type rarity. ‘Runtime and memory benchmark’ evaluates how runtime and peak memory change with training-set size and the number of samples to be deconvoluted, and ‘Computational environment’ specifies the software and hardware used.

### The QUASAR framework

#### Uncertainty quantification with QUASAR

QUASAR is composed of an expression encoder, a proportion predictor, and an evidential Extended Flexible Dirichlet (EFD) head (62). Let *i* = 1, …, *n* index samples, *g* = 1, …, *G* genes, and *q* = 1, …, *Q* cell types. The bulk expression matrix *X* contains nonnegative gene counts, *R*denotes the single-cell reference, and labeled pseudobulk profiles **X***^pb^* are paired with known proportion vectors **Y***^pb^* constrained to the simplex (**Eq. 1**).

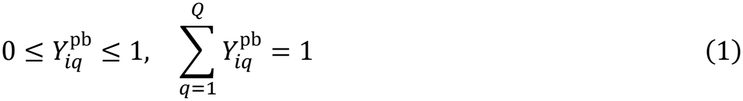

Unlabeled target bulk expression is denoted by **X***^tar^*. The encoder maps normalized expression profiles to a latent representation *Z*, from which the predictor estimates the cell-type composition. The EFD represents composition as a mixture of Dirichlet components with an explicitly parameterized marginal mean

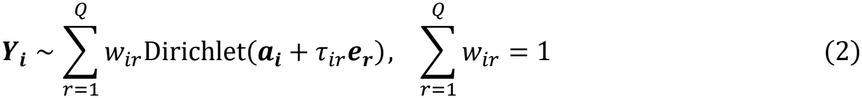

Here, **a***_i_* = (*a_i_*_1_, …, *a_iQ_*) is the common base concentration vector, *τ_ir_* is the component-specific concentration, **e***_r_* is the corresponding unit vector, and *w_ir_* is the mixture weight. All components share **a***_i_* and differ by the additional concentration *τ_ir_* in one cell-type dimension. Defining 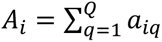 and *λ_ir_*_,*q*_ as the conditional mean of cell type *q* under component *r*, the EFD is parameterized so that its marginal mean equals the predicted composition,

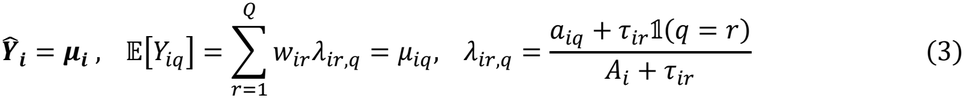

Thus, ***μ****_i_* = (*μ_i_*_1_, …, *μ_iQ_*) is the point estimate of the cell-type composition, while *A_i_*, **w***_i_*, and *τ_i_* determine the shape and dispersion of the predictive distribution without changing its marginal mean (**Eq. 3**). Aleatoric uncertainty is quantified by the EFD marginal variance, which combines within-component dispersion with variation among component-specific means,

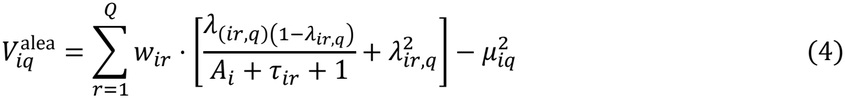

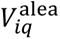 is the sample- and cell-type-specific aleatoric variance (**Eq. 4**) and is averaged across ensemble members. The marginal composition and predictive uncertainty are trained through separate gradient paths. The predicted composition is fitted by the Kullback-Leibler divergence between the known pseudobulk composition and the predicted mean. The EFD negative log-likelihood and precision penalty train the uncertainty output with gradients through the predicted mean and shared representations blocked. For a minibatch of *B* samples, the supervised objective is given by **Eq. 5**.

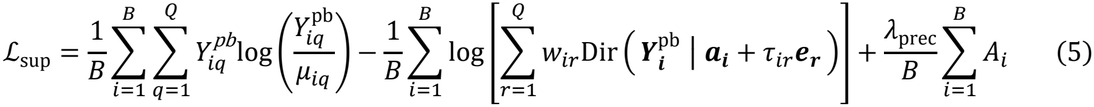

The first term in **Eq. 5** fits the mean composition. The second fits the EFD distribution around the mean, while the final term limits growth of the shared base precision. Epistemic uncertainty is estimated from variation among independently optimized ensemble members and sensitivity to finite pseudobulk training data. For *M* ensemble members, the final prediction, model variance, bootstrap variance, and total epistemic variance are

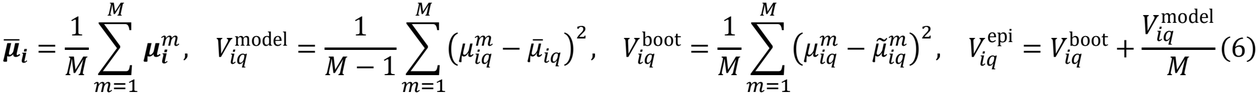

Here, 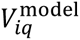 captures variation from independent initialization and optimization. To estimate finite-training-data uncertainty, QUASAR adapts late-stage parametric-bootstrap retraining (40). Network and optimizer states are stored before training ends. After fitting, alternative pseudobulk proportions are sampled from the predicted EFD, the stored states are restored, and training resumes with the sampled targets. The resulting prediction 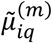 is compared with the original member prediction to obtain 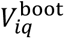. Their contribution in Eq. 6 gives the epistemic variance of the ensemble mean. For *M > 1*, a 100(1 − *γ*)% confidence interval for the mean proportion is constructed from 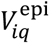 using a Student-*t* critical value with *M* − 1 degrees of freedom,

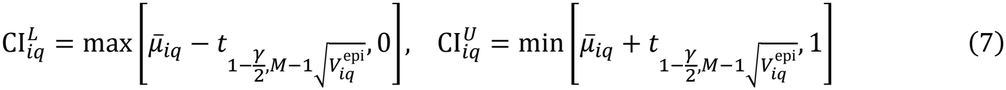

Eq. 7 therefore excludes EFD aleatoric variance, and restricts the interval to the admissible proportion range.

Prediction intervals also incorporate EFD aleatoric variability through Monte Carlo sampling. For replicate *s*, the epistemically perturbed mean and finite-ensemble scale factor are

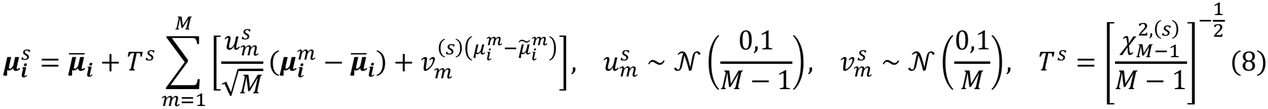

In Eq. 8, *N*(*μ*, *σ*^2^) denotes a normal distribution with mean *μ* and variance *σ*^2^. The coefficients 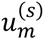 and 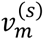 propagate ensemble and bootstrap variation respectively. The chi-squared draw 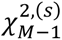 has *M-1* degrees of freedom, and *T*^(*s*)^ accounts for finite-ensemble uncertainty in the epistemic uncertainty. One ensemble member is then selected uniformly, and a composition is sampled from its EFD and the sampled aleatoric deviation is transferred to 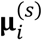 before normalization to the simplex. Prediction intervals are the empirical quantiles of these simulated compositions,

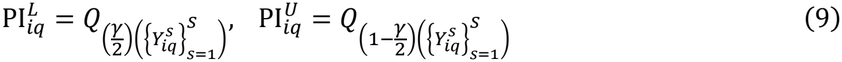

Here, *S* is the number of Monte Carlo replicates and *Q_p_*(⋅) is the empirical *p*-quantile. Confidence intervals therefore quantify epistemic uncertainty in the mean prediction, whereas prediction intervals propagate both epistemic and EFD-derived aleatoric uncertainty. Detailed derivations and implementation details are provided in Supplementary Material section ‘**Detailed formulation of QUASAR uncertainty quantification’ (Additional file 1)**.

### Domain adaptation

#### Predictive consistency

QUASAR utilizes source-target consistency learning based on DISSECT (13). After the supervised warm-up, target profiles are paired with pseudobulks to generate target-dominant and source-dominant mixtures using the same mixing coefficient *c*,

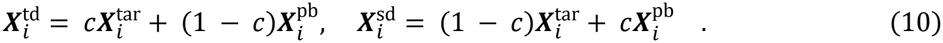

Here, td and sd denote the target-dominant and source-dominant mixture. The model prediction for the target profile provides its estimated composition, while pseudobulk composition is known. Predictions for both mixed profiles are constrained to follow the corresponding interpolation,

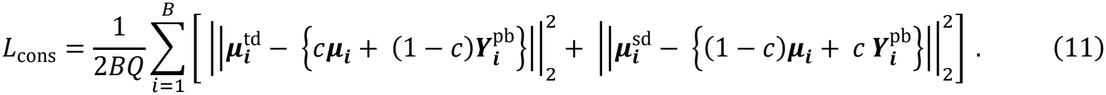

B is the minibatch size and Q the number of cell types. Gradients are retained through the target prediction, allowing predictive consistency to adjust the target estimate while the pseudobulk side remains anchored to its known composition. Predictive consistency is applied to the marginal composition *μ*. The EFD concentration parameters and aleatoric variance remain determined by the supervised EFD objective. The consistency term is omitted during the warm-up and introduced thereafter.

#### Latent feature alignment

QUASAR aligns the encoder representations of pseudobulk and target samples through mixtures of the two. Let **Z**^pb^, **Z**^sd^, **Z**^td^, and **Z**^tar^ denote the latent representations of the pseudobulk, source-dominant mixture, target-dominant mixture, and target profile. Alignment minimizes the absolute difference between the grand means of adjacent representations,

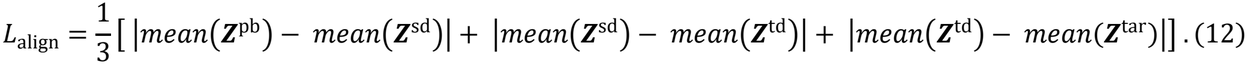

Whether alignment is applied is determined once after a warm-up period. After warm-up, target predictions are assumed to be sufficiently representative to identify composition-matched pseudobulks. For each target sample, pseudobulks with compositions closest to its predicted composition are selected. The target-specific expression shift is calculated as the difference between its log-transformed expression and the mean log-transformed expression of these pseudobulks over genes with the greatest variation in the target cohort. Shift similarity is obtained from correlations between these vectors across target samples. High similarity indicates that the target samples share a common expression shift. A fixed target sample is then used as the anchor for consistency learning and latent alignment is enabled. Low similarity indicates heterogeneous shifts across target samples. Target samples are then drawn across the cohort and latent alignment is disabled, avoiding the imposition of a common feature shift on biologically heterogeneous samples. The complete training objective is

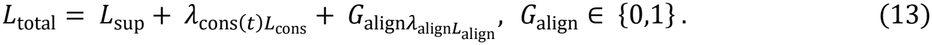

*λ*_cons(*t*)_ controls the predictive consistency, *λ*_align_ controls latent feature alignment, and *G*_align_ indicates whether alignment is active.

### Gene-level attribution of predicted cell-type proportions and Dirichlet uncertainty (Explainable AI)

Gene-level effects on predicted cell-type proportions and uncertainty were quantified using expected gradients (63). Background profiles *x*′ were sampled from the pseudobulk training data, and gradients were evaluated at random positions along the path from each background profile to the sample of interest. The attribution was calculated as

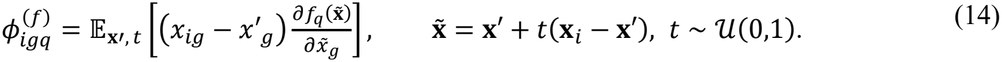

Three attribution targets were evaluated. Effects on the estimated cell-type proportion were calculated using the Dirichlet mean,

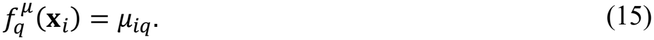

Signed values indicate whether a gene increases or decreases the predicted proportion relative to the background. Effects on aleatoric uncertainty were evaluated using the marginal Dirichlet variance,

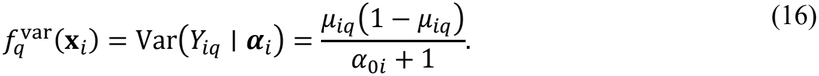

Positive attributions indicate increased uncertainty in the corresponding cell-type estimate, whereas negative values indicate reduced uncertainty. A third attribution quantified the influence of each gene on the complete marginal predictive distribution. The marginal distribution is

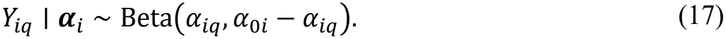

For the sample-specific marginal *p_iq_*(**x***_i_*) and the corresponding distribution *p_q_*(**x̃**) along the interpolation path, the attribution target was

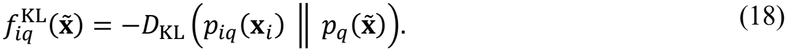

The KL-based attribution captures changes in both the predicted proportion and its uncertainty. Genes were ranked by mean absolute KL attribution across samples and ensemble members. Mean and variance attributions indicate the direction of the contribution and whether it is associated with the predicted proportion, aleatoric uncertainty, or both.

### Processing of bulk data, architecture, and parameters

Raw expression data were provided to QUASAR and processed before training. Target genes with variance ≤ 0.1 were removed. Pseudobulk and target profiles were normalized to counts per million (CPM). Within each training batch, values were log1p-transformed and sample-wise MinMax-scaled to [0,1]. For domain adaptation, source and target profiles were mixed on the CPM scale before applying the same transformation. Benchmark methods received raw expression data and used their default preprocessing. The network used encoder dimensions of (512, 256), predictor dimensions of (128, 64), leaky ReLU activations with a negative slope of 0.2, a batch size of 64, and no dropout. Dropout was omitted because consistency learning provides regularization during domain adaptation and to avoid additional stochastic perturbation of the consistency objective. Five ensemble members were trained for 5,000 iterations at a learning rate of 0.0001. Adam was used for the first 30% of training. Source-target consistency learning and latent feature alignment were then activated, and optimization switched to schedule-free AdamW without weight decay to reduce late-training oscillation. Domain adaptation parameters were λcons = (0, 15, 10), λalign = 1, c ∼ U(0.5, 0.9), and cohort-shift similarity threshold = 0.80 (Similarity ≥0.80 enables alignment). For late-stage retraining, ensemble members were checkpointed after 70% of training and the remaining 30% was repeated with resampled pseudobulk proportions. The precision-penalty coefficient was set to *λ*_prec_ =0.01. Expected-gradient attribution used 1,000 target samples, 1,000 pseudobulk background samples, and 200 interpolation samples, with attribution calculated for the predictive distribution.

### Datasets and pseudobulk generation

QUASAR was evaluated using condition-matched pseudobulks, condition-mismatched reference data, and real PBMC mixtures. Quality control, annotation harmonization, gene and cell-type filtering, donor partitioning, and single-cell reference preparation are described in the Supplementary Material section ‘**Detailed processing of evaluation datasets**’ **(Additional file 1)**. For the condition-matched evaluation, a labeled PBMC single-cell RNA-seq dataset from individuals with SARS-CoV-2 infection was obtained from CZ CELLxGENE (downloaded May 22, 2025). Remission samples were excluded, related annotations were merged into broader cell-type classes (**Additional file 1: Table 1**), and donors were partitioned into independent training and test sets while preserving disease-severity distributions. Pseudobulks were generated independently within the training and held-out test partitions. For pseudobulk *i*, an initial cell-type composition was sampled from a symmetric Dirichlet distribution and converted to integer cell counts. Realized proportions were then calculated from these counts,

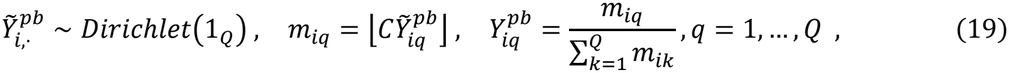

where *C* is the number of cells per pseudobulk. One donor was selected for each pseudobulk, and cells were sampled with replacement for each required cell type within that donor. Pseudobulk expression profiles were obtained by summing the expression profiles of the sampled cells,

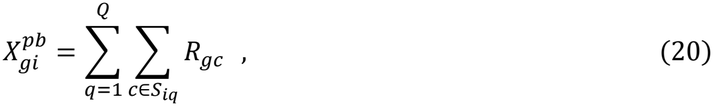

where *S_iq_* is the set of sampled cells of cell type *q* in pseudobulk *i* and *R_gc_* denotes the expression of gene *g*in cell *c*. Training pseudobulks contained 500 cells, with 1,000*Q*samples generated. Ten independent test datasets of 1,000 pseudobulks containing 100 cells each were generated from held-out donors. Test proportions were used for evaluation. All deep-learning methods received identical pseudobulk training data, whereas methods using single-cell references received the corresponding training partition. For the condition-mismatched evaluation, non-infected cells from the same CZ CELLxGENE collection were processed with the same annotation scheme and restricted to cell types present in the COVID-19 test data (**Additional file 1: Table 1**). Training pseudobulks were generated from this reference using the same procedure, with 500 cells per pseudobulk and 1,000*Q* training samples. The COVID-19 test pseudobulks served as target data, creating a healthy-reference/COVID-19-target condition shift. Real-data evaluation used GSE107011 (64), GSE107572 (65), GSE120502 (66), GSE65133 (67), the full SDY67 cohort (68), the SDY67 samples used in the Scaden and DISSECT studies (11,13), GSE107990 (64), and GSE193141 (69), all with matched flow-cytometry proportions. For the full SDY67 cohort, RNA-seq counts were matched to the flow-cytometry proportions obtained from ImmPort (doi:10.21430/M3OYWCJHO1; last accessed November 4, 2026). Flow-cytometry proportions for GSE193141 were taken from the corresponding study. Proportions for the remaining datasets were obtained from the DISSECT benchmark (13). GSE65133 and GSE107990 contain microarray measurements, whereas the remaining datasets contain RNA-seq measurements. A common single-cell reference combined the public 10x Genomics PBMC 6k, 8k, and 10k datasets, each representing a different donor. This reference supplied donor information for methods requiring multi-donor data and donor-specific pseudobulk generation. Deep-learning models were trained on a common pseudobulk dataset generated with the same procedure, using 500 cells per pseudobulk and 1,000 samples per cell type. Disease-associated composition changes were assessed in three PBMC bulk RNA-seq cohorts. For acute HIV infection and controls (GSE199911), training used the annotated single-cell reference GSE202410, comprising ART-treated people with HIV and controls. Estimated CD4/CD8 ratios were compared with reported group-level flow-cytometry ratios. COVID-19 cohorts GSE152418 and GSE161918 used the healthy and COVID-19 benchmark training data. The GSE152418 intensive care group was classified as critical disease.

### Simulation benchmark for confidence and prediction intervals

Confidence intervals and prediction intervals were evaluated using known regression functions. A base signature matrix was estimated by least-squares regression of CPM-normalized COVID-19 atlas training pseudobulks on their known proportions, with negative coefficients set to zero. Three fixed signature matrices were generated by multiplying each entry by an independent Gamma variable with shape and rate 4, followed by column normalization. Expression profiles were generated as *x*=500*S_j_p*, defining *f_j_(x)*=*p*. Each training set contained 10,000 compositions sampled from Dirichlet(α), where *α_k_* = 10*m̅_k_* + 1 and *m̅_k_* denotes the mean atlas training proportion. The 1,000 test compositions followed Dirichlet(2α), preserving the mean while increasing concentration. Training labels and noisy test targets were sampled from Dirichlet(100*p*). Ten fits were distributed across three functions as four, three and three repetitions.

Training compositions and labels were resampled between repetitions, with separate model seeds. Confidence interval coverage was assessed against known compositions and prediction interval coverage against the noisy test targets. Coverage and mean interval width were calculated across samples and cell types at nominal levels of 1-99%. Results were summarized by the median and minimum-maximum range across the 10 fits.

### Cell-type deconvolution methods used for benchmarking

The benchmark included BayesPrism, MuSiC, MEAD, and RNA-Sieve, with MEAD and RNA-Sieve providing uncertainty estimates, and the deep learning-based methods DISSECT, TAPE, Scaden, and OmicsTweezer. We ported the deep-learning methods to R to support a unified GPU-enabled workflow, but the primary method-comparison benchmarks reported here used the original implementations. Statistical methods were run with their official packages. Method details are provided in Supplementary Material section **‘Detailed overview of state-of-the-art methods compared against QUASAR’ (Additional file 1)**.

### Evaluation metrics

Prediction accuracy was evaluated using Pearson correlation (r), root mean square error (RMSE), Jensen-Shannon distance (JSD), and mean absolute error (MAE). Pearson correlation and RMSE were calculated for each cell type and averaged across cell types. The RMSE for cell type *q* was

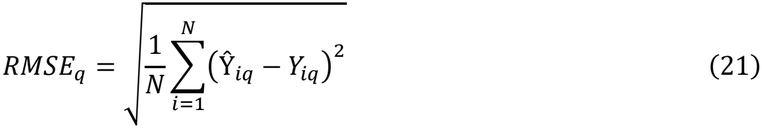

and Pearson correlation was

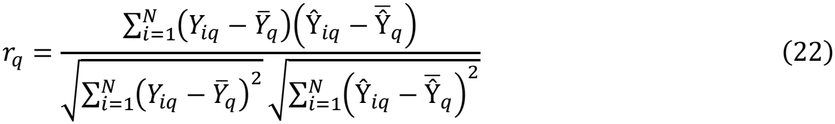

where *Y_iq_* and Ŷ*_iq_* denote the known and predicted proportions, respectively. JSD was calculated for each proportion vector and averaged across samples. For sample *i*,

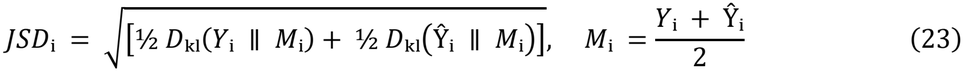

where (*D*_KL_) denotes the Kullback-Leibler divergence:

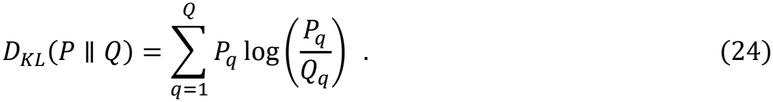

MAE was averaged across all samples and cell types,

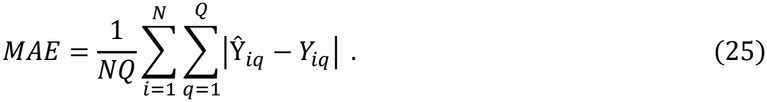

For methods providing uncertainty estimates, interval calibration was assessed overall and for each cell type by comparing the observed prediction interval coverage probability (PICP) with the nominal coverage across coverage levels. For lower and upper bounds (*L_iq_*) and (*U_iq_*), cell-type-specific PICP was

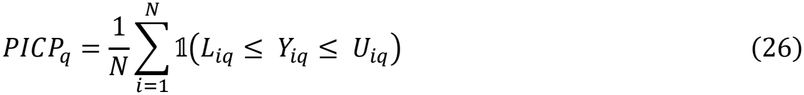

and overall PICP was calculated across all samples and cell types. Interval width was evaluated alongside PICP as a measure of sharpness. Mean width for each cell type was

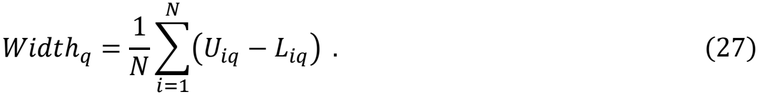

Overall width was calculated across all samples and cell types. Calibration was indicated by agreement between observed PICP and nominal coverage, while narrower intervals indicated greater sharpness at a given coverage level.

### Robustness analysis

Robustness was evaluated using the COVID-19 pseudobulk benchmark under reference incompleteness, expression shifts, and cell-type rarity. For reference incompleteness, each of the 10 cell types was omitted individually from the COVID-19 training reference, and training pseudobulks were generated from the remaining populations. All conditions used the same 1,000 COVID-19 test pseudobulks as the main benchmark, with unchanged expression profiles and proportion ground truth. Correlation loss was calculated relative to the complete-reference baseline. RMSE differences included all 10 cell types, assigning the omitted type a predicted proportion of zero. Expression shifts were applied to the test pseudobulks using cell-type-specific factors 2*^σz^* with *σ* ∈ {0.5,1,2}. Genes were assigned to modules according to the cell type with the highest relative mean expression in the training reference. For each cell type, 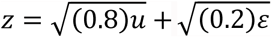, where *u* and *ε* are drawn independently from a standard normal distribution *u*, *ε* ∼ *N*(0,1). Genes within a module shared *u*, while *ε* was drawn separately per gene, yielding 80% shared and 20% gene-specific variance. Shifts affected nested subsets of 5-100% of genes, using the same random draws across samples and conditions. Factors were rescaled to preserve total expression of each mean training-reference profile. Ground-truth proportions and the training reference were unchanged. For the rarity analysis, 1,000 test pseudobulks of 1,000 cells were generated per abundance level. One designated population was fixed at 0.1%, 0.2%, 0.4%, 0.6%, 0.8%, 1%, 3%, 5%, 7%, or 10%. Designated populations were balanced across cell types and randomly assigned to samples. Remaining cells were allocated by multinomial sampling with probabilities drawn from a symmetric Dirichlet distribution with concentration 1. The complete training reference was retained, with a matched baseline generated without a fixed rare population. Accuracy was measured by MAE for the designated rare population and mean cell-type RMSE across all populations. Expression-shift performance was measured by mean cell-type Pearson correlation and RMSE. Each condition was evaluated once per method configuration, with TAPE run in both overall and high-resolution adaptation modes.

### Runtime and memory benchmark

Runtime and memory were evaluated using HIV blood pseudobulks. Donors were split equally within disease groups into nonoverlapping training and test partitions, retaining shared cell types and the 10,000 genes with the highest combined counts among both partitions. We measured total runtime and peak memory for all methods and, for deep-learning methods, training and inference separately. Training pseudobulks was used for model fitting and test pseudobulks for deconvolution. Two experiments were performed. First, training-set size varied across 10 sizes from 100 to 20,000 pseudobulks, with each deep-learning model evaluated on the same 1,000 test pseudobulks. Second, test size varied across 10 sizes from 10 to 5,000 pseudobulks. Deep-learning methods were trained on the same 5,000 training pseudobulks in this experiment, whereas methods without pseudobulk training used the single-cell reference. Each pseudobulk consisted of 100 cells. Each condition was repeated three times with different seeds but identical inputs. Wall-clock runtime covered input loading, preprocessing, training, adaptation and prediction where applicable, excluding prior pseudobulk generation. Training and inference were also timed separately. QUASAR training included ensemble fitting and target adaptation. TAPE adaptation counted toward prediction time. Deep-learning methods used one GPU per run, whereas statistical methods used CPUs. System RAM usage was recorded every 0.25 seconds as the total resident memory used by the main process and any worker processes it launched. Peak RAM combined sampled maxima with available process-level peak measurements. GPU memory was recorded separately; runtime and peak RAM were summarized as medians and minimum-maximum ranges across repeats. Per-sample increases were estimated by linear regression against sample count for each method, size series and repeat, reporting mean slopes and minimum-maximum ranges across repeats.

### Computational environment

Computations were performed on the Grete high-performance computing system (NHR-Nord@Göttingen) in containerized Python/PyTorch or R/torch environments. Hardware and software details are reported in Supplementary Methods (‘**Detailed computational environment and high-performance computing resources’, Additional file 1**).

## Data Availability

The annotated peripheral blood mononuclear cell single-cell RNA-sequencing data used for pseudobulk benchmarking were obtained from the COVID-19 Immune Atlas, “COVID-19 Immune Atlas: Integration of 5 public COVID-19 PBMC single-cell datasets”, available through CELLxGENE at https://cellxgene.cziscience.com/collections/b9fc3d70-5a72-4479-a046-c2cc1ab19efc. Real-mixture deconvolution used a combined single-cell reference constructed from the 10x Genomics PBMC 6k, 8k, and 10k healthy-donor datasets. GSE107011, GSE107572, GSE120502, GSE65133, GSE107990, and GSE193141 are available from the NCBI Gene Expression Omnibus (GEO) under their accession numbers. SDY67 data were obtained from ImmPort. For the full SDY67 cohort, RNA-seq counts were matched to flow-cytometry proportions available through ImmPort (doi:10.21430/M3OYWCJHO1; last accessed November 4, 2026). Flow-cytometry proportions for GSE193141 were obtained from the corresponding study (69). Ground-truth for the remaining real-mixture datasets, including the SDY67 subset used in the Scaden and DISSECT studies, was obtained from the DISSECT benchmark (13), while the corresponding bulk expression datasets were retrieved independently from GEO and ImmPort. Disease-cohort bulk RNA-seq data (GSE199911, GSE152418, and GSE161918) and the HIV single-cell reference (GSE202410) are available from GEO. Group-level flow-cytometry CD4/CD8 ratios were obtained from the GSE199911 publication. COVID-19 training reused the CZ CELLxGENE data described above. Processed references, real bulk datasets with their corresponding cell-type proportions, and pseudobulk training and test datasets are available through the QuasarDeconData R package at https://github.com/SergejRuff/QuasarDeconData.

## Code Availability

QUASAR and the R implementations of DISSECT, TAPE, OmicsTweezer, and Scaden are available at https://github.com/SergejRuff/QUASAR, with installation instructions in the package documentation, vignette, and README. Analysis code is available at https://github.com/SergejRuff/proportion_decon_benchmark.

## Acknowledgments

This work was supported by the Deutsche Forschungsgemeinschaft (DFG, German Research Foundation) [398066876/GRK 2485/2]. The authors gratefully acknowledge the computing time granted by the Resource Allocation Board and provided on the supercomputer Emmy/Grete at NHR-Nord@Göttingen as part of the NHR infrastructure. The calculations for this research were conducted with computing resources under the project nhr_ni_starter_26854.

## Authors contributions

S.R. conceived and designed the study, developed and implemented QUASAR, performed the computational analysis, interpreted the results, created the visualizations, and wrote the manuscript. W.T., K.J., and A.B. proofread and reviewed the manuscript and provided suggestions and revisions that improved its content. C.B. contributed to the analysis through the visualization of results, reviewed and proofread the manuscript, and provided suggestions for its improvement. All authors read and approved the final manuscript.

## References

1. Parkinson H, Kapushesky M, Shojatalab M, Abeygunawardena N, Coulson R, Farne A, et al. ArrayExpress—a public database of microarray experiments and gene expression profiles. Nucleic Acids Res. 2007 Jan;35(Database issue):D747–50. doi:10.1093/nar/gkl995 PubMed PMID: 17132828; PubMed Central PMCID: PMC1716725.

2. Xu G, Qi F, Li H, Yang Q, Wang H, Wang X, et al. The differential immune responses to COVID-19 in peripheral and lung revealed by single-cell RNA sequencing. Cell Discov. 2020 Oct 20;6(1):73. doi:10.1038/s41421-020-00225-2

3. Alizon S, Magnus C. Modelling the Course of an HIV Infection: Insights from Ecology and Evolution. Viruses. 2012 Oct 4;4(10):1984–2013. doi:10.3390/v4101984

4. Parker E, Judge MA, Pastor L, Fuente-Soro L, Jairoce C, Carter KW, et al. Gene dysregulation in acute HIV-1 infection – early transcriptomic analysis reveals the crucial biological functions affected. Front Cell Infect Microbiol. 2023 Apr 3;13. doi:10.3389/fcimb.2023.1074847

5. Boakye Serebour T, Cribbs AP, Baldwin MJ, Masimirembwa C, Chikwambi Z, Kerasidou A, et al. Overcoming barriers to single-cell RNA sequencing adoption in low- and middle-income countries. Eur J Hum Genet. 2024 Oct;32(10):1206–13. doi:10.1038/s41431-024-01564-4

6. Denisenko E, Guo BB, Jones M, Hou R, de Kock L, Lassmann T, et al. Systematic assessment of tissue dissociation and storage biases in single-cell and single-nucleus RNA-seq workflows. Genome Biol. 2020 Jun 2;21(1):130. doi:10.1186/s13059-020-02048-6

7. Nguyen H, Nguyen H, Tran D, Draghici S, Nguyen T. Fourteen years of cellular deconvolution: methodology, applications, technical evaluation and outstanding challenges. Nucleic Acids Res. 2024 May 22;52(9):4761–83. doi:10.1093/nar/gkae267

8. Wang X, Park J, Susztak K, Zhang NR, Li M. Bulk tissue cell type deconvolution with multi-subject single-cell expression reference. Nat Commun. 2019 Jan 22;10(1):380. doi:10.1038/s41467-018-08023-x

9. Newman AM, Steen CB, Liu CL, Gentles AJ, Chaudhuri AA, Scherer F, et al. Determining cell type abundance and expression from bulk tissues with digital cytometry. Nat Biotechnol. 2019 Jul;37(7):773–82. doi:10.1038/s41587-019-0114-2 PubMed PMID: 31061481; PubMed Central PMCID: PMC6610714.

10. Xie D, Gui L, Wang J. Statistical inference for cell type deconvolution. J R Stat Soc Ser B Stat Methodol. 2026 Sep 1;88(4):1449–68. doi:10.1093/jrsssb/qkag054

11. Menden K, Marouf M, Oller S, Dalmia A, Magruder DS, Kloiber K, et al. Deep learning–based cell composition analysis from tissue expression profiles. Sci Adv. 2020 Jul 22;6(30):eaba2619. doi:10.1126/sciadv.aba2619

12. Chen Y, Wang Y, Chen Y, Cheng Y, Wei Y, Li Y, et al. Deep autoencoder for interpretable tissue-adaptive deconvolution and cell-type-specific gene analysis. Nat Commun. 2022 Nov 8;13(1):6735. doi:10.1038/s41467-022-34550-9

13. Khatri R, Machart P, Bonn S. DISSECT: deep semi-supervised consistency regularization for accurate cell type fraction and gene expression estimation. Genome Biol. 2024 Apr 30;25(1):112. doi:10.1186/s13059-024-03251-5

14. Yang X, Zhao F, Ren T, Chen C, Byrne KT, Danilov AV, et al. OmicsTweezer: A distribution-independent cell deconvolution model for multi-omics Data. Cell Genomics. 2025 Sep 10;5(9). doi:10.1016/j.xgen.2025.100950 PubMed PMID: 40675159.

15. Fan J, Lyu Y, Zhang Q, Wang X, Li M, Xiao R. MuSiC2: cell-type deconvolution for multi-condition bulk RNA-seq data. Brief Bioinform. 2022 Nov 1;23(6):bbac430. doi:10.1093/bib/bbac430

16. Yao Z, van Velthoven CTJ, Kunst M, Zhang M, McMillen D, Lee C, et al. A high-resolution transcriptomic and spatial atlas of cell types in the whole mouse brain. Nature. 2023 Dec;624(7991):317–32. doi:10.1038/s41586-023-06812-z

17. Zhang X, Yang S, Xu X, Lin Y, Sun H, Zhu B, et al. scMOVIR: a single-cell multi-omics database for human viral infections and immune responses. Nucleic Acids Res. 2026 Jan 6;54(D1):D871–83. doi:10.1093/nar/gkaf1153

18. Wang X, Zhao Y, Yan F, Wang T, Sun W, Feng N, et al. Viral and Host Transcriptomes in SARS-CoV-2-Infected Human Lung Cells. J Virol. 2021 Aug 25;95(18):10.1128/jvi.00600-21. doi:10.1128/jvi.00600-21

19. Chiou KL, Huang X, Bohlen MO, Tremblay S, DeCasien AR, O’Day DR, et al. A single-cell multi-omic atlas spanning the adult rhesus macaque brain. Sci Adv. 2023;9(41):eadh1914.

20. Sun J, Vera JC, Drnevich J, Lin YT, Ke R, Brooke CB. Single cell heterogeneity in influenza A virus gene expression shapes the innate antiviral response to infection. PLOS Pathog. 2020 Jul 2;16(7):e1008671. doi:10.1371/journal.ppat.1008671

21. Bernardes JP, Mishra N, Tran F, Bahmer T, Best L, Blase JI, et al. Longitudinal Multi-omics Analyses Identify Responses of Megakaryocytes, Erythroid Cells, and Plasmablasts as Hallmarks of Severe COVID-19. Immunity. 2020 Dec 15;53(6):1296–1314.e9. doi:10.1016/j.immuni.2020.11.017 PubMed PMID: 33296687.

22. Herrera-Uribe J, Wiarda JE, Sivasankaran SK, Daharsh L, Liu H, Byrne KA, et al. Reference Transcriptomes of Porcine Peripheral Immune Cells Created Through Bulk and Single-Cell RNA Sequencing. Front Genet. 2021 Jun 23;12. doi:10.3389/fgene.2021.689406

23. Perdiguero P, Jiménez-Barrios P, Morel E, Abós B, Tafalla C. Single-cell atlas of rainbow trout peripheral blood leukocytes and profiling of their early response to infectious pancreatic necrosis virus. Front Immunol. 2024 Jul 5;15. doi:10.3389/fimmu.2024.1404209

24. Ehrenberg PK, Geretz A, Volcic M, Izumi T, Yum LK, Waickman A, et al. Single-cell analyses identify monocyte gene expression profiles that influence HIV-1 reservoir size in acutely treated cohorts. Nat Commun. 2025 May 29;16(1):4975. doi:10.1038/s41467-025-59833-9

25. Chuprikova L, Chong LC, Ruff S, Seitz S, Lauber C. Data-Driven Virus Discovery with Virushunter and Virusgatherer. NAR Genomics Bioinforma. 2026 Dec 1;8(4):lqag120. doi:10.1093/nargab/lqag120

26. Böge FL, Ruff S, Hemandhar Kumar S, Selle M, Becker S, Jung K. Combined Analysis of Multi-Study miRNA and mRNA Expression Data Shows Overlap of Selected miRNAs Involved in West Nile Virus Infections. Genes. 2024 Aug;15(8):1030. doi:10.3390/genes15081030

27. Görtler F, Mensching-Buhr M, Skaar Ø, Schrod S, Sterr T, Schäfer A, et al. Adaptive digital tissue deconvolution. Bioinformatics. 2024 Jul 1;40(Supplement_1):i100–9. doi:10.1093/bioinformatics/btae263

28. Wang F, Yang F, Huang L, Li W, Song J, Gasser RB, et al. Deep domain adversarial neural network for the deconvolution of cell type mixtures in tissue proteome profiling. Nat Mach Intell. 2023 Nov;5(11):1236–49. doi:10.1038/s42256-023-00737-y

29. Erdmann-Pham DD, Fischer J, Hong J, Song YS. Likelihood-based deconvolution of bulk gene expression data using single-cell references. Genome Res. 2021 Oct 1;31(10):1794–806. doi:10.1101/gr.272344.120 PubMed PMID: 34301624.

30. Simonnet T, Fall MD, Galerne B, Claret F, Grangeon S. Proportion Inference Using Deep Neural Networks. Applications to X-Ray Diffraction and Hyperspectral Imaging. In: 2023 31st European Signal Processing Conference (EUSIPCO) [Internet]. 2023 [cited 2026 Oct 1]. p. 1310–4. Available from: https://ieeexplore.ieee.org/abstract/document/10289954 doi:10.23919/EUSIPCO58844.2023.10289954

31. Das A, Kong W, Paria B, Sen R. Dirichlet Proportions Model for Hierarchically Coherent Probabilistic Forecasting. In: Proceedings of the Thirty-Ninth Conference on Uncertainty in Artificial Intelligence [Internet]. PMLR; 2023 [cited 2026 Oct 1]. p. 518–28. Available from: https://proceedings.mlr.press/v216/das23b.html

32. Sensoy M, Kaplan L, Kandemir M. Evidential deep learning to quantify classification uncertainty. Adv Neural Inf Process Syst. 2018;31.

33. Duma ZS, Lamminpää O, Susiluoto J, Haario H, Zheng T, Sihvonen T, et al. Uncertainty calibration for latent-variable regression models. Chemom Intell Lab Syst. 2026 Jun 15;273:105711. doi:10.1016/j.chemolab.2026.105711

34. Romano Y, Patterson E, Candes E. Conformalized Quantile Regression. In: Wallach H, Larochelle H, Beygelzimer A, Alché-Buc F d’, Fox E, Garnett R, editors. Advances in Neural Information Processing Systems [Internet]. Curran Associates, Inc.; 2019. Available from: https://proceedings.neurips.cc/paper_files/paper/2019/file/5103c3584b063c431bd1268e9b5e76fb-Paper.pdf

35. Laves MH, Ihler S, Fast JF, Kahrs LA, Ortmaier T. Well-Calibrated Regression Uncertainty in Medical Imaging with Deep Learning. In: Arbel T, Ben Ayed I, de Bruijne M, Descoteaux M, Lombaert H, Pal C, editors. Proceedings of the Third Conference on Medical Imaging with Deep Learning [Internet]. PMLR; 2020. p. 393–412. (Proceedings of Machine Learning Research). Available from: https://proceedings.mlr.press/v121/laves20a.html

36. Ovadia Y, Fertig E, Ren J, Nado Z, Sculley D, Nowozin S, et al. Can you trust your model’ s uncertainty? Evaluating predictive uncertainty under dataset shift. In: Wallach H, Larochelle H, Beygelzimer A, Alché-Buc F d’, Fox E, Garnett R, editors. Advances in Neural Information Processing Systems [Internet]. Curran Associates, Inc.; 2019. Available from: https://proceedings.neurips.cc/paper_files/paper/2019/file/8558cb408c1d76621371888657d2eb1d-Paper.pdf

37. Efron B. Better Bootstrap Confidence Intervals. J Am Stat Assoc. 1987 Mar 1;82(397):171–85. doi:10.1080/01621459.1987.10478410

38. Saremi B, Kohls M, Liebig P, Siebert U, Jung K. Measuring reproducibility of virus metagenomics analyses using bootstrap samples from FASTQ-files. Bioinformatics. 2021 May 23;37(8):1068–75. doi:10.1093/bioinformatics/btaa926

39. Hemandhar Kumar S, Tapken I, Kuhn D, Claus P, Jung K. bootGSEA: a bootstrap and rank aggregation pipeline for multi-study and multi-omics enrichment analyses. Front Bioinforma. 2024 Apr 3;4. doi:10.3389/fbinf.2024.1380928

40. Sluijterman L, Cator E, Heskes T. Confident neural network regression with Bootstrapped Deep Ensembles. Neurocomputing. 2025 Dec 1;656:131500. doi:10.1016/j.neucom.2025.131500

41. Dietrich A, Merotto L, Pelz K, Eder B, Zackl C, Reinisch K, et al. omnideconv: a unifying framework for using and benchmarking single-cell-informed deconvolution of bulk RNA-seq data. Genome Biol. 2026 Jan 26;27(1):6. doi:10.1186/s13059-026-03955-w

42. Liu Y, Vierkant RA, Bhagwate A, Jons WA, Stallings-Mann ML, McCauley BM, et al. Evaluating cell type deconvolution in FFPE breast tissue: application to benign breast disease. NAR Genomics Bioinforma. 2024 Sep 1;6(3):lqae098. doi:10.1093/nargab/lqae098

43. Chu T, Wang Z, Pe’er D, Danko CG. Cell type and gene expression deconvolution with BayesPrism enables Bayesian integrative analysis across bulk and single-cell RNA sequencing in oncology. Nat Cancer. 2022 Apr;3(4):505–17. doi:10.1038/s43018-022-00356-3

44. Seifert N, Engel L, Tauschke J, Sterr T, Demmer J, Mensching-Buhr M, et al. DynaMiCs – Dynamic cell-type deconvolution ensembles for Mapping in mixed Conditions [Internet]. bioRxiv; 2025 [cited 2026 Oct 1]. p. 2025.05.08.652868. Available from: https://www.biorxiv.org/content/10.1101/2025.05.08.652868v2 doi:10.1101/2025.05.08.652868

45. Völkl D, Mensching-Buhr M, Sterr T, Bolz S, Schäfer A, Seifert N, et al. HIDE: hierarchical cell-type deconvolution. Bioinformatics. 2025 Jul 1;41(Supplement_1):i207–16. doi:10.1093/bioinformatics/btaf179

46. Fu C, Turck CW, Kurosaki T, Chan AC. BLNK: a Central Linker Protein in B Cell Activation. Immunity. 1998 Jul 1;9(1):93–103. doi:10.1016/S1074-7613(00)80591-9

47. Vilagos B, Hoffmann M, Souabni A, Sun Q, Werner B, Medvedovic J, et al. Essential role of EBF1 in the generation and function of distinct mature B cell types. J Exp Med. 2012 Apr 2;209(4):775–92. doi:10.1084/jem.20112422

48. Böttcher JP, Bonavita E, Chakravarty P, Blees H, Cabeza-Cabrerizo M, Sammicheli S, et al. NK Cells Stimulate Recruitment of cDC1 into the Tumor Microenvironment Promoting Cancer Immune Control. Cell. 2018 Feb 22;172(5):1022–1037.e14. doi:10.1016/j.cell.2018.01.004 PubMed PMID: 29429633; PubMed Central PMCID: PMC5847168.

49. Sim MJW, Stowell J, Sergeant R, Altmann DM, Long EO, Boyton RJ. KIR2DL3 and KIR2DL1 show similar impact on licensing of human NK cells. Eur J Immunol. 2016 Jan;46(1):185–91. doi:10.1002/eji.201545757 PubMed PMID: 26467237; PubMed Central PMCID: PMC4737201.

50. Steevels TAM, Lebbink RJ, Westerlaken GHA, Coffer PJ, Meyaard L. Signal Inhibitory Receptor on Leukocytes-1 Is a Novel Functional Inhibitory Immune Receptor Expressed on Human Phagocytes. J Immunol. 2010 May 1;184(9):4741–8. doi:10.4049/jimmunol.0902039

51. Wu J, Li Y, Rendahl A, Bhargava M. Novel Human FCGR1A Variants Affect CD64 Functions and Are Risk Factors for Sarcoidosis. Front Immunol. 2022 Mar 17;13:841099. doi:10.3389/fimmu.2022.841099 PubMed PMID: 35371020; PubMed Central PMCID: PMC8968912.

52. Riley JL, Blair PJ, Musser JT, Abe R, Tezuka K, Tsuji T, et al. ICOS Costimulation Requires IL-2 and Can Be Prevented by CTLA-4 Engagement. J Immunol. 2001 Apr 1;166(8):4943–8. doi:10.4049/jimmunol.166.8.4943

53. Luo Y, Xu C, Wang B, Niu Q, Su X, Bai Y, et al. Single-cell transcriptomic analysis reveals disparate effector differentiation pathways in human Treg compartment. Nat Commun. 2021 Jun 23;12(1):3913. doi:10.1038/s41467-021-24213-6

54. Tang F, Li J, Qi L, Liu D, Bo Y, Qin S, et al. A pan-cancer single-cell panorama of human natural killer cells. Cell. 2023;186(19):4235–51.

55. Fan J, Lyu Y, Zhang Q, Wang X, Li M, Xiao R. MuSiC2: cell-type deconvolution for multi-condition bulk RNA-seq data. Brief Bioinform. 2022;23(6):bbac430.

56. Yang HR, Ren CX, Luo YW. COD: Learning Conditional Invariant Representation for Domain Adaptation Regression. In: Leonardis A, Ricci E, Roth S, Russakovsky O, Sattler T, Varol G, editors. Computer Vision – ECCV 2024. Cham: Springer Nature Switzerland; 2025. p. 108–25. doi:10.1007/978-3-031-73116-7_7

57. Voelkl D, Bolz S, Rayford A, Sterr T, Mensching-Buhr M, Seifert N, et al. HIDE-Deconv: A hierarchical deconvolution framework for multiscale characterization of cellular remodeling [Internet]. bioRxiv; 2026 [cited 2026 Oct 26]. p. 2026.08.24.746754. Available from: https://www.biorxiv.org/content/10.64898/2026.08.24.746754v2 doi:10.64898/2026.08.24.746754

58. Zhao T, Liu R, Sun Y, Wang B, Zhang L, Chen Q, et al. DECODE: deep learning-based common deconvolution framework for various omics data. Nat Methods. 2026 Mar;23(3):596–608. doi:10.1038/s41592-026-03007-y

59. Racle J, De Jonge K, Baumgaertner P, Speiser DE, Gfeller D. Simultaneous enumeration of cancer and immune cell types from bulk tumor gene expression data. elife. 2017;6:e26476.

60. Ruff S, Jung K. scTrimClust: a fast approach to robust scRNA-seq analysis using trimmed cell clusters. Bioinforma Adv. 2026 Jan 1;6(1):vbag082. doi:10.1093/bioadv/vbag082

61. Chari T, Pachter L. The specious art of single-cell genomics. PLOS Comput Biol. 2023 Aug 17;19(8):e1011288. doi:10.1371/journal.pcbi.1011288

62. Ongaro A, Migliorati S, Ascari R. A new mixture model on the simplex. Stat Comput. 2020 Jul 1;30(4):749–70. doi:10.1007/s11222-019-09920-x

63. Erion G, Janizek JD, Sturmfels P, Lundberg SM, Lee SI. Improving performance of deep learning models with axiomatic attribution priors and expected gradients. Nat Mach Intell. 2021 Jul;3(7):620–31. doi:10.1038/s42256-021-00343-w

64. Monaco G, Lee B, Xu W, Mustafah S, Hwang YY, Carré C, et al. RNA-Seq Signatures Normalized by mRNA Abundance Allow Absolute Deconvolution of Human Immune Cell Types. Cell Rep. 2019 Feb 5;26(6):1627–1640.e7. doi:10.1016/j.celrep.2019.01.041

65. Finotello F, Mayer C, Plattner C, Laschober G, Rieder D, Hackl H, et al. Molecular and pharmacological modulators of the tumor immune contexture revealed by deconvolution of RNA-seq data. Genome Med. 2019 May 24;11:34. doi:10.1186/s13073-019-0638-6 PubMed PMID: 31126321; PubMed Central PMCID: PMC6534875.

66. Harrison GF, Sanz J, Boulais J, Mina MJ, Grenier JC, Leng Y, et al. Natural selection contributed to immunological differences between hunter-gatherers and agriculturalists. Nat Ecol Evol. 2019 Aug;3(8):1253–64. doi:10.1038/s41559-019-0947-6 PubMed PMID: 31358949; PubMed Central PMCID: PMC6684323.

67. Newman AM, Liu CL, Green MR, Gentles AJ, Feng W, Xu Y, et al. Robust enumeration of cell subsets from tissue expression profiles. Nat Methods. 2015 May;12(5):453–7. doi:10.1038/nmeth.3337

68. Zimmermann MT, Oberg AL, Grill DE, Ovsyannikova IG, Haralambieva IH, Kennedy RB, et al. System-Wide Associations between DNA-Methylation, Gene Expression, and Humoral Immune Response to Influenza Vaccination. PLOS ONE. 2016 Mar 31;11(3):e0152034. doi:10.1371/journal.pone.0152034

69. Morandini F, Rechsteiner C, Perez K, Praz V, Lopez Garcia G, Hinte LC, et al. ATAC-clock: An aging clock based on chromatin accessibility. GeroScience. 2024 Apr 1;46(2):1789–806. doi:10.1007/s11357-023-00986-0

