## Additional file 1 for "QUASAR: Uncertainty-aware deep learning for cell-type deconvolution with confidence and prediction interval estimation"

*Corresponding author: sergej.ruff@tiho-hannover.de, klaus.jung@tiho-hannover.de


---

#### Supplementary Material

### Detailed formulation of QUASAR uncertainty quantification

QUASAR represents each predicted cell-type composition by an Extended Flexible Dirichlet (1) (EFD) distribution and separates aleatoric variability from epistemic uncertainty associated with model fitting and finite training data. Let $\mathbf{Y}_{i,\cdot} = (Y_{i1}, \ldots, Y_{iQ})$ denote the composition of sample $i$ over $Q$ cell types with $Y_{iq} \geq 0$ and $\sum_{q=1}^{Q} Y_{iq} = 1$.

#### Extended Flexible Dirichlet output

For sample $i$, the predictive distribution is based on EFD formulation,

$$\boldsymbol{Y_i} \sim \sum_{r=1}^{Q} w_{ir}\, \text{Dirichlet}(\boldsymbol{a_i} + \tau_{ir} \boldsymbol{e_r})\,. \tag{S1}$$

Here, $\mathbf{a}_i = (a_{i1}, \ldots, a_{iQ})$ is the common base concentration vector, $\tau_{ir} > 0$ is the concentration shift of mixture component $r$, $\mathbf{e}_r$ is the corresponding unit vector, and $w_{ir} > 0$ is its mixture weight, with

$$\sum_{r=1}^{Q} w_{ir} = 1\,. \tag{S2}$$

The product $\tau_{ir}\mathbf{e}_r$ adds concentration only to coordinate $r$, so component $r$ represents a distribution shifted towards cell type $r$. The weight $w_{ir}$ determines how strongly that shifted component contributes to that mixture. Together, these terms allow the EFD to represent alternative compositional patterns and more flexible dependence than a single Dirichlet distribution while preserving $\boldsymbol{\mu}_i$ as the marginal mean.

The prediction head parameterizes the marginal mean $\boldsymbol{\mu}_i$, a positive base concentration $A_i$, mixture weights $\mathbf{w}_i$, and separation parameter $\boldsymbol{\rho}_i$. The prediction head produced unconstrained outputs $\mathbf{o}_i^{(\mu)}$, $o_i^{(A)}$, $\mathbf{o}_i^{(w)}$, and $\mathbf{o}_i^{(\rho)}$, which are transformed into the EFD parameters. The marginal mean is

$$\boldsymbol{\mu}_i = \text{softmax}\left(\boldsymbol{o_i}^{(\mu)}\right), \quad \widehat{\boldsymbol{Y}}_i = \boldsymbol{\mu}_i\,. \tag{S3}$$

The softmax transformation maps the vector $\mathbf{o}_i^{(\mu)}$ to the simplex, and $\widehat{\boldsymbol{Y}}_{i\cdot}$ is set to equal $\boldsymbol{\mu}_i$ because it represents the expected cell-type proportions under the EFD and is used as the point estimate. The base concentration and mixture weights are obtained from

$$A_i = \text{softplus}\left(o_i^{(A)}\right) + \varepsilon_A, \quad \boldsymbol{w_i} = \text{softmax}\left(\boldsymbol{o_i}^{(w)}\right)\,. \tag{S4}$$

Each EFD mixture component is an ordinary Dirichlet distribution. All components share the same base concentration vector $\mathbf{a}_i$, whose elements sum to $A_i$.Component $r$ differs from this common base by adding an extra concentration $\tau_{ir}$ to one coordinate. Its Dirichlet concentration vector is therefore $\mathbf{a}_i + \tau_{ir}\mathbf{e}_r$. The mixture weights $w_{ir}$ determine how strongly these component-specific Dirichlet distributions contribute to the overall EFD.

The separation parameters control how far each component is allowed to move away from the shared base distribution,

$$\rho_{ir} = \rho_{\text{max}\sigma}\left(o_{ir}^{(\rho)}\right), \quad 0 < \rho_{\text{max}} < 1\,, \tag{S5}$$

where $\sigma(\cdot)$ is the logistic sigmoid and $\varepsilon_A > 0$ prevents numerical degeneracy. For component $r$, the contribution of its additional concentration to the marginal mean is

$$s_{ir} = \rho_{ir} \min(w_{ir}, \mu_{ir}) \ . \tag{S6}$$

The mixture weight $w_{ir}$ determines how strongly component $r$ contributes to the EFD, with $0 < w_{ir} < 1$ and $\sum_{r=1}^{Q} w_{ir} = 1$. In **Eq. S6**, $\min(w_{ir}, \mu_{ir})$ sets the largest possible contribution that the component-specific shift can make. This upper bound depends on both the importance of the component in the mixture and the predicted mean of the corresponding cell-type coordinate. Using both quantities ensures that this contribution cannot exceed either the weight of component $r$ in the mixture or the predicted mean of the corresponding cell-type coordinate. The separation parameter $\rho_{ir}$ then determines what fraction of this maximum contribution is used. Because $0 < \rho_{ir} < 1$, the resulting shift satisfies $s_{ir} < w_{ir}$ and $s_{ir} < \mu_{ir}$, which keeps the subsequent concentration parameters positive. The corresponding concentration shift is

$$\tau_{ir} = \frac{s_{ir} A_i}{w_{ir} - s_{ir}} \ . \tag{S7}$$

Equivalently,

$$s_{ir} = \frac{w_{ir} \tau_{ir}}{A_i + \tau_{ir}} \ . \tag{S8}$$

**Eq. S8** makes the connection to a standard Dirichlet explicit. As in a standard Dirichlet, the mean of a coordinate depends on its concentration relative to the total concentration. For component $r$, $\tau_{ir}$ is the additional concentration assigned to the shifted coordinate, while $A_i + \tau_{ir}$ is the total concentration of that component. Their ratio gives the contribution of the shift within that component, and multiplication by $w_{ir}$ gives its contribution to the EFD marginal mean.

For cell type $q$, the EFD marginal mean is the weighted mean of the corresponding coordinate across all Dirichlet components. Separating the contribution of the shared base concentration from the component-specific shift gives

$$\mu_{iq} = \sum_{r=1}^{Q} \frac{w_{(ir)(a_{iq} + \tau_{(ir)\mathbb{1}(q=r)})}}{A_i + \tau_{ir}} = a_{iq} \underbrace{\sum_{r=1}^{Q} \frac{w_{ir}}{A_i + \tau_{ir}}}_{\kappa_i} + \underbrace{\frac{w_{(iq)\tau_{iq}}}{A_i + \tau_{iq}}}_{s_{iq}} = \kappa_i a_{iq} + s_{iq} \ . \tag{S9}$$

The first term collects the shared base contributions across all mixture components. In the second term, the indicator $\mathbf{1}(q = r)$ means that only components with $r = q$ contributes the additional concentration to cell type $q$. **Eq. S8** defines this contribution generically for component $r$. The factor collects the scaling of the shared base concentration across all components. Rearranging **Eq. S9** gives the base concentration assigned to cell type $q$,

$$\mu_{iq} = \kappa_i a_{iq} + s_{iq} \Leftrightarrow \ a_{iq} = \frac{\mu_{iq} - s_{iq}}{\kappa_i} \ . \tag{S10}$$

The resulting base concentrations retain the total concentration $A_i$,

$$\sum_{q=1}^{Q} a_{iq} = A_i \ . \tag{S11}$$

Small positive lower bounds are applied during computation to avoid numerical degeneracy. Once $\mathbf{a}_i$ and $\tau_{ir}$ are defined, each mixture component can be interpreted as a standard Dirichlet distribution. The vector $\mathbf{a}_i$ provides the shared concentration for all cell types, while $\tau_{ir}$ is added only to the coordinate associated with component $r$. The coordinate mean of cell type $q$ in component is therefore

$$\lambda_{ir,q} = \frac{a_{iq} + \tau_{ir}\mathbb{1}(q = r)}{A_i + \tau_{ir}} \ , \tag{S12}$$

where $\mathbb{1}(q = r)$ is the indicator function. Averaging these component-specific means according to their mixture weights recovers the EFD marginal mean,

$$\mathbb{E}[Y_{iq}] = \sum_{r=1}^{Q} w_{ir}\lambda_{ir,q} = \mu_{iq} \ . \tag{S13}$$

The mixture parameters can therefore alter the shape and dispersion of the predictive distribution while retaining $\boldsymbol{\mu}_i$ as the point estimate.

#### Aleatoric uncertainty

Aleatoric uncertainty describes uncertainty inherent to an individual bulk sample that cannot be removed by improving the model. It is irreducible uncertainty inherent to the data. In cell-type deconvolution, it arises when the observed expression profile is compatible with multiple plausible cell-type compositions, for example because of measurement noise or similar expression patterns between cell types. Epistemic uncertainty instead reflects uncertainty in the fitted model and the finite training data and can decrease with additional training information. Aleatoric uncertainty is quantified by the marginal variance of the EFD. Because the EFD is a mixture of standard Dirichlet distributions, the variance must account for uncertainty within each Dirichlet component and differences between their component-specific means. Applying the law of toral variance gives

$$V_{iq}^{\text{alea}} = \sum_{r=1}^{Q} w_{ir} \cdot \left[ \frac{\lambda_{(ir,q)(1-\lambda_{ir,q})}}{A_i + \tau_{ir} + 1} + \lambda_{ir,q}^2 \right] - \mu_{iq}^2 \tag{S14}$$

For each mixture component $r$, cell type $q$ is described by a standard Dirichlet marginal with mean $\lambda_{ir,q}$ and its marginal variance. The first term inside the brackets is the within-component variance, while $\lambda_{ir,q}^2$ is the square of the component mean. Weighting these terms by $w_{ir}$ and summing across components combines the contributions of all Dirichlet components. Subtracting $\mu_{iq}^2$, the square of the overall EFD mean, then gives the marginal variance. For an ensemble of $M$ independently trained members, the reported marginal aleatoric variance is

$$\bar{V}_{iq}^{\text{alea}} = \frac{1}{M} \sum_{m=1}^{M} V_{iq}^{\text{alea},(m)} \ . \tag{S15}$$

#### EFD likelihood and concentration regularization

Mean composition and predictive uncertainty are optimized through separate gradient paths following faithful heteroscedastic regression (2). The marginal mean is fitted to the known pseudobulk composition using Kullback-Leibler divergence, while the EFD likelihood is used to fit uncertainty around the mean. For a labelled pseudobulk composition $\mathbf{Y}_{i\cdot}^{\text{pb}}$, the likelihood under the EFD is

$$p\left(\boldsymbol{Y}_{\boldsymbol{i}}^{\text{pb}}\right) = \sum_{r=1}^{Q} w_{ir} \text{Dir}\left( \boldsymbol{Y}_{\boldsymbol{i}}^{\text{pb}} \mid \boldsymbol{a_i} + \tau_{ir}\boldsymbol{e_r} \right) \ . \tag{S16}$$

For the generic Dirichlet density, let $\mathbf{b} = (b_1, \ldots, b_Q)$ denote an arbitrary concentration vector with $b_0 = \sum_{q=1}^{Q} b_q$. In the EFD, this vector corresponds to $\mathbf{b} = \mathbf{a}_i + \tau_{ir}\mathbf{e}_r$ for mixture component $r$, with $b_0 = A_i + \tau_{ir}$. The Dirichlet log-density is then

$$\log \mathrm{Dir}(\boldsymbol{y} \mid \boldsymbol{b}) = \log \Gamma(b_0) - \sum_{q=1}^{Q} \log \Gamma(b_q) + \sum_{q=1}^{Q} (b_q - 1) \log y_q \ . \tag{S17}$$

The EFD negative log-likelihood for a minibatch of $B$ pseudobulks is

$$\mathcal{L}_{\mathrm{EFD}} = -\frac{1}{B} \sum_{i=1}^{B} \log \left[ \sum_{r=1}^{Q} w_{ir} \mathrm{Dir}\left( \boldsymbol{Y}_{\boldsymbol{i}}^{\mathrm{pb}} \mid \boldsymbol{a_i} + \tau_{ir} \boldsymbol{e_r} \right) \right] \ . \tag{S18}$$

The mixture likelihood is evaluated in log space using a log-sum operation. Because the Dirichlet density contains $\log Y_{iq}^{\mathrm{pb}}$, zero-valued proportions are replaced by a small positive value before renormalization,

$$Y_{iq}^{\mathrm{safe}} = \frac{\max\left(Y_{iq}^{\mathrm{pb}}, \varepsilon_y\right)}{\sum_{l=1}^{Q} \max\left(Y_{il}^{\mathrm{pb}}, \varepsilon_y\right)} \ . \tag{S19}$$

QUASAR also penalizes excessive predictive concentration. The shared base precision is

$$A_i = \sum_{q=1}^{Q} a_{iq} \, . \tag{S20}$$

The concentration penalty is

$$L_{\mathrm{prec}} = \frac{1}{B} \sum_{i=1}^{B} A_i \ . \tag{S21}$$

Without regularization, continued training can increase concentration once the mean is well fitted. Continued increases in concentration reduce Dirichlet variance, and the estimated aleatoric variance can collapse towards zero. The supervised objective is

$$\mathcal{L}_{\mathrm{sup}} = \frac{1}{B} \sum_{i=1}^{B} \sum_{q=1}^{Q} Y_{iq}^{\mathrm{pb}} \log \left( \frac{Y_{iq}^{\mathrm{pb}}}{\mu_{iq}} \right) + \mathcal{L}_{\mathrm{EFD}} + \lambda_{\mathrm{prec} \mathcal{L}_{\mathrm{prec}}} \, . \tag{S22}$$

The first term in **Eq. S22** fits the marginal mean. The EFD likelihood and precision penalty are evaluated with gradients through the predicted mean and shared representation blocked, so these terms update only the uncertainty outputs. Joint optimization through a single likelihood would allow the predicted precision to reweight errors in the mean and could shift the composition estimate away from the solution obtained from the mean objective alone. Separating the gradient paths preserves mean estimation while allowing the EFD parameters to model predictive uncertainty. The precision penalty limits excessive growth of the shared base precision.

##### Ensemble and finite-training-data uncertainty

Let $\boldsymbol{\mu}_i^m$ denote the prediction of ensemble member $m = 1, \ldots, M$. The ensemble estimate is

$$\overline{\boldsymbol{\mu}}_{\boldsymbol{i}} = \frac{1}{M} \sum_{m=1}^{M} \boldsymbol{\mu}_{\boldsymbol{i}}^{m} \ . \tag{S23}$$

The between-member variance of cell type $q$ is

$$V_{iq}^{\text{model}} = \frac{1}{M-1}\sum_{m=1}^{M}\left(\mu_{iq}^{m} - \bar{\mu}_{iq}\right)^2 . \tag{S24}$$

This term represents variation associated with independent initialization and stochastic optimization. Because the final estimator is the ensemble mean, its contribution to the variance of that mean is $V_{iq}^{\text{model}}/M$.

Sensitivity to finite pseudobulk training data is estimated using late-stage parametric-bootstrap retraining adapted from the Bootstrapped Deep Ensemble procedure (3). During the original fit, the network and optimizer states of each ensemble member are stored before training is complete. After fitting an alternative target is sampled from the member-specific EFD predicted for each training pseudobulk. For pseudobulk $i$ and member $m$,

$$R_i^{*,m} \sim \text{Categorical}(\boldsymbol{w}_{\boldsymbol{i}}^{m}) . \tag{S25}$$

Conditioned on the sampled component,

$$\boldsymbol{Y}_{\boldsymbol{i}}^{*,m} \sim \text{Dirichlet}\left(\boldsymbol{a}_{\boldsymbol{i}}^{m} + \tau_{iR_i^{*,m}}^{m}\boldsymbol{e}_{R_i^{*,m}}\right) \tag{S26}$$

Sampling is implemented through indented gamma variables followed by normalization to the simplex. The sampled compositions therefore retain the fitted EFD mixture rather than replacing it with a single Dirichlet approximation. The stored network and optimizer states are then restored, and the remaining training steps are repeated using the sampled proportions as targets. Let $\tilde{\mu}_{iq}^{(m)}$ denote the resulting prediction. The finite-training-data contribution is estimated as

$$V_{iq}^{\text{boot}} = \frac{1}{M}\sum_{m=1}^{M}\left(\mu_{iq}^{m} - \tilde{\mu}_{iq}^{m}\right)^2 . \tag{S27}$$

The epistemic variance of the ensemble mean is

$$V_{iq}^{\text{epi}} = V_{iq}^{\text{boot}} + \frac{V_{iq}^{\text{model}}}{M} . \tag{S28}$$

The first term measures sensitivity to plausible perturbations of the finite training targets. The second accounts for uncertainty in the ensemble mean arising from independent model fitting.

##### Confidence intervals

Confidence intervals target uncertainty in the estimated mean proportion and therefore use $V_{iq}^{\text{epi}}$ without adding EFD aleatoric variance. For $M > 1$, the lower bound of the $100(1-\gamma)\%$ marginal confidence interval is

$$\text{CI}_{iq}^{L} = \max\left[\bar{\mu}_{iq} - t_{1-\frac{\gamma}{2},M-1}\sqrt{V_{iq}^{\text{epi}}}, 0\right] . \tag{S29}$$

The corresponding upper bound is

$$\text{CI}_{iq}^{U} = \min\left[\bar{\mu}_{iq} + t_{1-\frac{\gamma}{2},M-1}\sqrt{V_{iq}^{\text{epi}}}, 1\right] , \tag{S30}$$

where $t_{1-\gamma/2,M-1}$ is the Student-*t* quantile with $M-1$ degrees of freedom. The bounds are restricted to $[0,1]$. This construction assumes that epistemic errors around the estimated mean proportion are approximately normal. This approximation is compatible with simplex constraint because it applies to estimation errors around a fixed composition. These errors are correlated and sum to zero, while their individual components can remain approximately normal.

##### Prediction intervals

Prediction intervals incorporate epistemic and EFD-derived aleatoric uncertainty. A Wald-type interval is suitable for the confidence interval because it targets epistemic error around the estimated mean, assumed to be approximately normal. This approximation does not extend to the prediction interval, where the EFD introduces non-Gaussian variability and the draws are normalized to the simplex. QUASAR estimates prediction intervals by Monte Carlo sampling and empirical quantiles. For member $m$, define the centered ensemble deviation

$$\boldsymbol{d}_{\boldsymbol{i}}^{m} = \boldsymbol{\mu}_{\boldsymbol{i}}^{m} - \overline{\boldsymbol{\mu}}_{\boldsymbol{i}}\,. \tag{S31}$$

The bootstrap-refit deviation is

$$\boldsymbol{b}_{\boldsymbol{i}}^{m} = \boldsymbol{\mu}_{\boldsymbol{i}}^{m} - \widetilde{\boldsymbol{\mu}}_{\boldsymbol{i}}^{m}\,. \tag{S32}$$

For Monte Carlo replicate $s$, ensemble coefficient is sampled as

$$u_{m}^{s} \sim \mathcal{N}\left(\frac{0,1}{M-1}\right)\,. \tag{S33}$$

The bootstrap coefficient is sampled as

$$v_{m}^{s} \sim \mathcal{N}\left(\frac{0,1}{M}\right)\,. \tag{S34}$$

Here, the second argument of $\mathcal{N}(\mu, \sigma^{2})$ denotes the variance. The coefficients $u_{m}^{(s)}$ propagate between-member variance, whereas $v_{m}^{(s)}$ propagates the changes induced by bootstrap retraining. Finite-ensemble uncertainty is represented by

$$T^{s} = \left[\frac{\chi_{M-1}^{2,(s)}}{M-1}\right]^{-\frac{1}{2}}\,, \tag{S35}$$

where $\chi_{M-1}^{2,(s)}$ is drawn from a chi-squared distribution with $M-1$ degrees of freedom. The epistemically perturbed composition mean is

$$\boldsymbol{\mu}_{\boldsymbol{i}}^{s} = \overline{\boldsymbol{\mu}}_{\boldsymbol{i}} + T^{s} \sum_{m=1}^{M} \left[\frac{u_{m}^{s}}{\sqrt{M}} \boldsymbol{d}_{\boldsymbol{i}}^{m} + v_{m}^{s} \boldsymbol{b}_{\boldsymbol{i}}^{m}\right]\,. \tag{S36}$$

Before multiplication by $T^{(s)}$, the first random term has variance $V_{iq}^{\text{model}}/M$ and the second has variance $V_{iq}^{\text{boot}}$ . Because both deviation vectors have zero total mass, the perturbation preserved a sum to one. Aleatoric variability is then propagated by selecting one ensemble member uniformly,

$$M^{s} \sim \text{Uniform}\{1, \ldots, M\}\,. \tag{S37}$$

A composition is sampled from the EFD of that member,

$$\boldsymbol{Z}_{\boldsymbol{i}}^{s} \sim \text{EFD}\left(\boldsymbol{a}_{\boldsymbol{i}}^{M^{s}}, \boldsymbol{\tau}_{\boldsymbol{i}}^{M^{s}}, \boldsymbol{w}_{\boldsymbol{i}}^{M^{s}}\right)\,. \tag{S38}$$

The EFD draw is centered on the marginal mean of the selected member. Its relative compositional deviation is transferred to the epistemically perturbed mean by

$$G_{iq}^{s} = \frac{Z_{iq}^{s}\mu_{iq}^{s}}{\max\left(\mu_{iq}^{M^{s}}, \varepsilon\right)} \, . \tag{S39}$$

Here, $\varepsilon > 0$ prevents division by zero. The resulting vector is normalized to the simplex,

$$Y_{iq}^{s} = \frac{G_{iq}^{s}}{\sum_{l=1}^{Q} G_{il}^{s}} \, . \tag{S40}$$

For $S$ Monte Carlo replicates, the lower prediction-interval bound is

$$\mathrm{PI}_{iq}^{L} = Q_{\left(\frac{\gamma}{2}\right)\left(\left\{Y_{iq}^{s}\right\}_{s=1}^{S}\right)} . \tag{S41}$$

The corresponding upper bound is

$$\mathrm{PI}_{iq}^{U} = Q_{\left(1-\frac{\gamma}{2}\right)\left(\left\{Y_{iq}^{s}\right\}_{s=1}^{S}\right)} . \tag{S42}$$

$Q_p(\cdot)$ denotes the empirical $p$-quantile. Confidence intervals therefore describe uncertainty in the estimated mean composition, whereas prediction intervals include sample-specific variability represented by the EFD. Strictly positive Monte Carlo draws can leave lower prediction bounds numerically above zero even when the corresponding cell type is effectively absent. QUASAR applies a relative zero floor, setting the lower bound to zero when it is less than 1% of the predicted proportion. The relative threshold preserves informative lower bounds for rare cell types with very small predicted proportions.

### Detailed processing of evaluation datasets

#### COVID-19 condition-matched pseudobulk data

Annotated peripheral blood mononuclear cell (PBMC) single-cell RNA-sequencing data comprising healthy donors and individuals with mild or severe coronavirus disease 2019 (COVID-19) were obtained from CZ CellxGENE on 22 May 2025 (*COVID-19 Immune atlas: Integration of 5 public COVID-19 PBMC single-cell datasets*; link: https://cellxgene.cziscience.com/collections/b9fc3d70-5a72-4479-a046-c2cc1ab19efc*)*. Raw expression values were imported into R (4) version 4.4.2, converted to Seurat object, and processed using Seurat version 5.3.0 (5). All single-cell preprocessing described here was performed in this environment: downstream deconvolution analysis was subsequently run under R version 4.5.3, whereas QUASAR was developed under R version 4.6.1. Only cells from individuals with COVID-19 were retained, and samples annotated as COVID-19 remission were excluded. Related cell-type annotations were combined into broader classes before further processing (**Supplementary Table 1)**. The unspecific *lymphocyte* annotation was removed, as were cell types represented in only one donor. Patients were evenly divided between the training and test partitions, with equal numbers of mild and severe COVID-19 cases represented in each partition. Splitting was performed at the patient level before quality control and pseudobulk generation, ensuring that cells from the same patient could not contribute to both training and test data. Quality control was performed separately on the training and test partitions. Cells with fewer than 200 detected genes and more than 5% mitochondrial transcripts were removed. Gene filtering was determined exclusively from the training partition, retaining genes detected in at least three training cells; the test partition was subsequently restricted to the identical gene set. Cell types represented by fewer than 1,000 cells in the filtered training partition were removed from both partitions. Gene identifiers were converted from Ensembl identifiers to gene symbols after removal of Ensembl version prefix. Genes without an assigned symbol were discarded and counts from Ensembl identifiers mapping to the same gene symbol were summed. Gene annotation and identifier mapping were performed using the Bioconductor packages AnnotationDbi (6) (version 1.7.0.0) and org.Hs.eg.db (7) (version 3.21.0). Pseudobulks were generated independently from the resulting training and test references using the procedure described in the main Methods. For each pseudobulk, cell-type proportions were sampled from a symmetric Dirichlet distribution and converted to cell numbers. One donor was selected randomly for each pseudobulk, and the required cells were sampled with replacement from that donor before their count profiles were summed. Sampling all cells of a pseudobulk from one donor preserved donor-associated expression heterogeneity. Training pseudobulks contained 500 cells each, with 1,000 pseudobulks generated per retained cell type (10 cell types = 10,000 training pseudobulks). Test pseudobulks contained 100 cells each. Ten independently simulated test datasets were generated from the held-out donors, each comprising 1,000 pseudobulks. Test proportions were retained exclusively as ground-truth for evaluation and were not provided to deconvolution methods. The complete processing, pseudobulk generation, and benchmark procedure is summarized in **Supplementary Fig. 22**.

#### Condition-mismatched healthy-reference data

To evaluate deconvolution under a condition mismatch, cells annotated as *normal* (healthy patients with no COVID-19 infection) were selected from the same COVID-19 immune atlas dataset. Cell-type annotations were harmonized using the same mapping as for the COVID-19 data (**Supplementary Table 1**). The unspecific *lymphocyte* population was removed, and the reference was restricted to cell types represented in the COVID-19 test pseudobulks. Training pseudobulks were generated from the healthy reference using the same donor-specific sampling strategy as for the condition-matched analysis. Each pseudobulk contained 500 cells, and 1,000 training pseudobulks were generated per retained cell type (10,000 pseudobulks). The COVID-19 test pseudobulks were reused unchanged as target data. Thus, the condition-mismatched and condition-matched settings differed in the biological condition of the training reference while sharing the same COVID-19 target datasets. The condition-mismatched setting reflects a realistic scenario in which a reference atlas with healthy patients is available, but condition-matched reference data for the target samples are not.

##### Real PBMC bulk data

Real PBMC evaluation used GSE107011 (8), GSE107572 (9), GSE120502 (10), GSE65133 (11), GSE107990 (8), GSE193141 (12), the SDY67 samples used in the Scaden and DISSECT studies (13,14), and the full SDY67 cohort (15). GSE65133 and GSE107990 contain microarray measurements, whereas the remaining datasets contain RNA-sequencing data. Bulk expression data were obtained independently from GEO or ImmPort. For the full SDY67 cohort, RNA-seq counts were matched to flow-cytometry proportions available through ImmPort study SD67. Flow-cytometry proportions for GSE193141 were obtained from the corresponding study. Ground-truth proportions for the remaining datasets, including SDY67 subset used in Scaden and DISSECT studies, were obtained from the DISSECT benchmark (14). A common single-cell reference was constructed from the publicly available 10x Genomics PBMC 6k, 8k, and 10k datasets. Each dataset represented a separate donor and was processed and annotated independently before merging. Retaining the dataset identity provided donor information for methods requiring multi-donor references (MuSiC, MEAD) and for donor-specific pseudobulk generation (deep learning). For the PBMC 6k dataset, cells with fewer than 500 detected genes and genes detected in fewer than five cells were removed. Cells with at least 2,000 detected genes or at least 6,000 total counts were additionally excluded. Library-size normalization was then performed by dividing the expression count of each gene by the total counts of the corresponding cell, multiplying by a scalar factor of 10,000 and applying a log1p transformation (LogNormalize’ normalization method in Seurat). The 1,000 most variable genes were identified using the variance-stabilization transformation (vst). Their normalized values were centered and scaled to nut variance before principal component analysis (PCA). Because cell-type annotation was performed at the cluster level, the first 20 principal components were used to construct a nearest -neighbor graph, followed by graph-based clustering at a resolution of 1.5. For the PBMC 8k, and 10k datasets, cells with fewer than 500 detected genes were removed. Genes detected in fewer than five cells were excluded. Expression values were normalized using the same library-size normalization and log transformation as for the PBMC 6k dataset. The 1,000 most variable genes were selected using the variance-stabilizing transformation, centered and scaled to unit variance, and used for PCA The first 20 principal components were subsequently used to construct nearest-neighbor graphs defining the cell neighborhood structure for clustering. Graph-based clustering was performed at resolution of 0.5 for PBMC 8k and 1.0 for PBMC 10k. Clusters were assigned to broader PBMC cell types using marker-gene expression. For each cluster, the median normalized expression of the selected marker genes was calculated. Marker expression values were then scaled across clusters, and a score for each candidate cell type was obtained by averaging the scaled expression values of its marker genes. The marker sets used for the three PBMC datasets are summarized in **Supplementary table 2**. Each cluster was assigned to the cell type with the highest score. To avoid assigning poorly separated clusters to a specific cell type, clusters for which the difference between the highest and second-highest score was below 0.15 were labelled *Unknown*. The three independently processed and annotated references were subsequently merged after harmonizing their cell-type labels. Dendritic cells were excluded from the merged reference, resulting in six final classes: B cells, CD4 T cells, CD8 T cells, monocytes, natural killer (NK) cells, and *Unknown*. Deep learning methods were trained on a common pseudobulk dataset generated from this merged reference, with 500 cells sampled per pseudobulk and 1,000 pseudobulks generated per retained cell type (6,000 total pseudobulk mixtures).

Processed single-cell references, real bulk datasets with corresponding ground-truth proportions, and pseudobulk training and test datasets are available through the QuasarDeconData R package (package link: https://github.com/SergejRuff/QuasarDeconData).

#### Detailed overview of state-of-the-art methods compared against QUASAR

QUASAR was compared against a diverse set of established and recently developed cell-type deconvolution methods. These include statistical and Bayesian approaches, deep learning methods with different domain adaptation strategies, and methods that additionally provide uncertainty estimates to inferred cell-type proportions. These methods are presented in the following section.

##### BayesPrism

BayesPrism (16) is a Bayesian framework that integrates bulk RNA-seq with single-cell reference data. It uses scRNA-seq-derived cell state expression profiles as prior information and models bulk gene expression counts with multinomial distribution. Rather than relying only on a fixed signature matrix, BayesPrism estimates posterior distributions for the contribution of each cell state to each bulk sample. Cell type fractions are then obtained by aggregating the posterior estimates of all cell states assigned to the same cell type. We used BayesPrism version 2.2.3 and evaluated only the inferred cell type fractions.

##### DISSECT

DISSECT (14) addresses domain shifts between simulated pseudo-bulk training data and target samples using semi-supervised consistency regularization. For cell fraction estimation, the method trains an ensemble of multi-layer perceptrons with four hidden layers containing 512,256, 128, and 64 units, ReLU6 activations, and a softmax output layer. Supervised learning is done on simulated pseudo-bulk samples with known cell-type fractions as ground truths. In addition, DISSECT applies a Mixup strategy in which simulated and real profiles are combined using a random sample coefficient. For each mixed expression profile, DISSECT calculates the expected cell fractions using the same mixing ratio that was used to combine the expression profiles. It is assumed that cell type fractions change linearly when two bulk expression profiles are mixed. The consistency loss then penalizes differences between these expected fractions and the fractions predicted from the mixed profiles. The supervised loss was optimized using Kullback-Leibler divergence, and the MixUp-based consistency loss was implemented as mean squared error. Notably, the published method describes the mixed fractions as combining predicted fractions from real samples with known fractions from simulated samples, whereas the implementation constructs them from the model predictions for both real and simulated samples. Thus, the implemented approach is not MixUp in the traditional label-interpolation sense, but rather a prediction-prediction regularization. For benchmarking we used DISSECT version 0.1.1, as it was the most recent available version at the time of analysis. We used the default arguments given for our benchmarks.

##### MEAD

MEAD (17) estimates cell type proportions using a weighted linear regression across genes, in which the signature matrix is treated as measurement with error rather than as a known quantity. The signature matrix is obtained by averaging the cell type-specific profiles of the reference donors after scaling each donor to a common library size, and the covariance across donors is retained as an estimate of its measurement error. MEAD corrects for this error by subtracting the donor covariance during the fit, so that the fitted proportions remain unbiased despite the error in the signature matrix. Platform differences between reference and the bulk samples are modeled as gene-specific scaling ratios with mean one, which enter the error term and inflate the variance of the estimates without biasing them. Gene weights are set to the inverse of the per-gene variance averaged across cell types in the reference, shrunk towards the mean across genes by empirical Bayes. Uncertainty is quantified by a sandwich estimator whose covariance component combines two per-gene terms. The first is the weighted residual of the bulk scaled by the reference profile, and the second is derived from the donor covariance, so that the variance reflects both the unexplained variation in the bulk sample and the imprecision in the reference. These terms are summed over genes, which are treated as independent unless a gene-gene correlation matrix is supplied, which extends the sum to include the cross-terms of correlated gene pairs. Standard errors for the proportions are derived from this covariance with the delta method, while also accounting for the sum-to-one constraint. Wald confidence intervals are then formed around the estimated proportions, with any bound below zero or above one truncated to zero or one. For benchmarking we used MEAD version 1.0.2 with default arguments and supplied the gene-gene correlation matrix.

##### MuSiC

MuSiC (18) estimates cell type composition using weighted non-negative least squares (NNLS). For each reference dataset, cell type-specific expression profiles are derived from the scRNA-seq data together with cell type-specific library size and donor-level variability. These quantities are used to build the signature matrix and to assign gene-specific weights during deconvolution. MuSiC starts with an ordinary NNLS fit and then updates the weights iteratively. Genes with large residuals or high variability across donors are downweighed during the fit. The final proportions are obtained from the weighted NNLS solution and normalized to sum to one. We tested MuSiC version 1.0.0 and provided patient annotation indicating which donor each cell originated from, allowing MuSiC to incorporate cross-subject variation during deconvolution.

##### OmicsTweezer

OmicsTweezer (19) is a distribution-independent deep learning method built on a shared encoder-predictor architecture. Like other deep learning methods, it is trained on simulated pseudo-bulk profiles, but unlike methods solely trained on simulated data, OmicsTweezer passes both the simulated bulk and unlabeled target bulk through a shared encoder, mapping both domains into a shared latent space. Like scaden, it employs an ensemble of three models that share the same hidden-layer layout and dropout rates but use LeakyReLU activations. Each predictor outputs cell type fractions via a softmax layer. Training combines an L1 loss on the predicted simulated fractions with a domain alignment term. Although the authors describe this term as an optimal transport loss based on the first Wasserstein distance, the implementation restricts the Kantorovich-Rubenstein dual to the linear function $f(x) = x$. It therefore reduces to a linear approximation, namely the absolute difference of the mean source and target embeddings, $\left|\mathbb{E}[\mathbf{Z}^{pb}] - \mathbb{E}[\mathbf{Z}^{tar}]\right|$.This is equivalent to a linear-kernel Maximum Mean Discrepancy that aligns only first-order statistics. Here, we use only the default parameters.

##### RNA-Sieve

RNA-Sieve (20) is built on an explicit generative model of the bulk sample, solved by maximum likelihood. The expression of each gene in the bulk sample is assumed to be a sum over many individual cells and is approximated as normally distributed. Its mean is determined by the mixture of cell type-specific mean expression profiles, whereas the variance depends on both the cell type proportions and the corresponding cell type-specific expression variance. The cell type-specific means and variances are initially estimated from the cells of each cell type in the scRNA-seq reference. Rather than treating the resulting mean expression matrix as a fixed signature matrix, RNA-sieve models each observed reference mean as a noisy estimate of an unknown cell type-specific expression level. For each gene and cell type, the deviation between the observed and underlying mean is assumed to follow a normal distribution whose variance equals the cell type-specific expression variance divided by the number of reference cells. Consequently, means estimated from highly variable cell populations or from few cells are assigned larger uncertainty.

This reference likelihood is combined with the likelihood of the bulk data. Under the assumption that bulk expression represents the summed contribution of many cells, RNA-sieve derives the expected expression and variance of each gene from the mixture of cell types in the sample. Multiplying the underlying expression levels by its estimated proportions gives the expected expression of a single contributing cell and scaling it by an effective cell number reconstructs the expected bulk expression. The variance is obtained from the same mixture and reflects two sources of variation. Variation among cells of the same cell type is represented by averaging the cell type-specific expression variance estimated from the reference according to the estimated proportions of the respective cell type. The between-cell-type variance reflects how strongly the cell-specific mean expression levels differ from the overall expected expression of the sample. Each squared difference is multiplied by the estimated proportions of the corresponding cell type before the values are summed across cell types. Both variances are scaled by the effective cell number.

Each gene contributes to the likelihood according to the deviation between its observed and reconstructed expression relative to its expected variance. Genes with low variance therefore assign a larger penalty and have greater influence on the estimation of cell type proportions and expression levels. The proportions and underlying expression values are estimated by maximizing both likelihoods jointly, so that the expression levels depart from their reference estimates only as far as their sampling uncertainty permits. Uncertainty in the estimated proportions is quantified from the expected distribution of the maximum likelihood estimates across repeated samples, which approaches a normal distribution under standard asymptotic theory for maximum likelihood estimation. The covariance is derived from the inverse empirical Godambe information matrix, with marginal confidence intervals obtained from its diagonal entries. For benchmarking, we used RNA-Sieve version 0.1.4 with default arguments.

##### Scaden

Scaden (13) represents the ensemble-based deep learning approach in our benchmarks. It predicts cell type fraction using three independently trained fully connected neural networks: M256, M512, and M1024. The three multilayer perceptrons differ in the number of neurons per hidden layer and in the applied dropout rates. M256 uses hidden layers with 256, 128, 64, and 32 units without dropout; M512 uses 512,256,128, and 64 units with dropout rates of 0,0.3,0.2, and 0.1, and M1024 uses 1024,512,256, and 128 units with dropout rates of 0,0.6.0.3, and 0.1. Each network outputs normalized cell type fractions using a softmax layer. During training, the predicted fractions are compared with known simulated fractions using an L1 loss. Final Scaden estimates are obtained by averaging predictions across the three models. The networks were trained on simulated pseudo-bulk profiles generated from scRNA-seq reference data, using the known simulated cell type fractions as labels. For benchmarking we used the official Python Keras implementation (Scaden 1.1.2), and followed the author’s workflow for processing, pseudo-bulk simulation, model training, and prediction. Default parameters were used. We also implemented Scaden in R, using the pyTorch implementation proposed by TAPE(21) as a foundation for the translation, and added optional GPU acceleration to support R-based benchmarking in the future.

#### TAPE

TAPE (21) was included as the representative autoencoder-based deep learning approach. It utilizes a fully connected encoder-decoder architecture in which the encoder maps bulk gene expression profiles to a latent representation corresponding to cell type fractions. The encoder follows the same general hidden-layer layout as Scaden’s M512 model but uses CELU activations and dropout with a probability of 0.5. In contrast to Scaden, which uses a softmax output layer, TAPE applies ReLU to the encoder output during prediction to remove negative values and then divides each value by the sum across all cell types, yielding cell type fractions that sum to one per sample. The decoder reconstructs the input bulk expression profile from these inferred fractions using bias-free linear layers. The corresponding decoder weights can therefore be interpreted as a cell type-specific gene expression signature matrix. TAPE was trained on simulated bulk mixtures with known cell type fractions by minimizing a combined L1 loss for fraction prediction and bulk expression reconstruction. In addition, TAPE includes an adaptive training step for domain adaptation to the target bulk data, in which encoder and decoder parameters are iteratively refined to improve reconstruction while preserving the initial fraction and signature estimates. For benchmarking, the original python implementation with default parameters was used. Although TAPE can estimate cell-type specific expression signatures, we evaluated only the inferred cell type fractions. We tested TAPE version 1.1.2.

#### Detailed computational environment and high-performance computing resources

All deconvolution methods and most subsequent computational analyses were run on Grete, the high-performance computing system of NHR-Nord@Göttingen operated by the Gesellschaft für wissenschaftliche Datenverarbeitung mbH Göttingen (GWDG). The compute nodes used for these analyses ran Rocky Linux version 8.10. GPU-accelerated analyses were performed using one NVIDIA A100-SXM4 GPU with 80 GB of GPU memory on nodes equipped with AMD EPYC 7662 64-Core processors. The environment provided CUDA version 12.6.2 and NVIDIA driver version 570.211.01, with containerized software environments executed using Apptainer version 1.3.3.

Python-based deep learning deconvolution methods were executed in an Apptainer container based on Fedora Linux version 43 using Python version 3.12.13. The environment included PyTorch version 2.11.0 with CUDA version 12.8 and TensorFlow version 2.21.0. QUASAR and all R-based deep learning implementations were executed in a separate Fedora Linux version 43 Apptainer container using R version R version 4.5.3 and the R torch package version 0.17.0. The QUASAR R package was developed using R version 4.6.1.

### Supplementary Figures

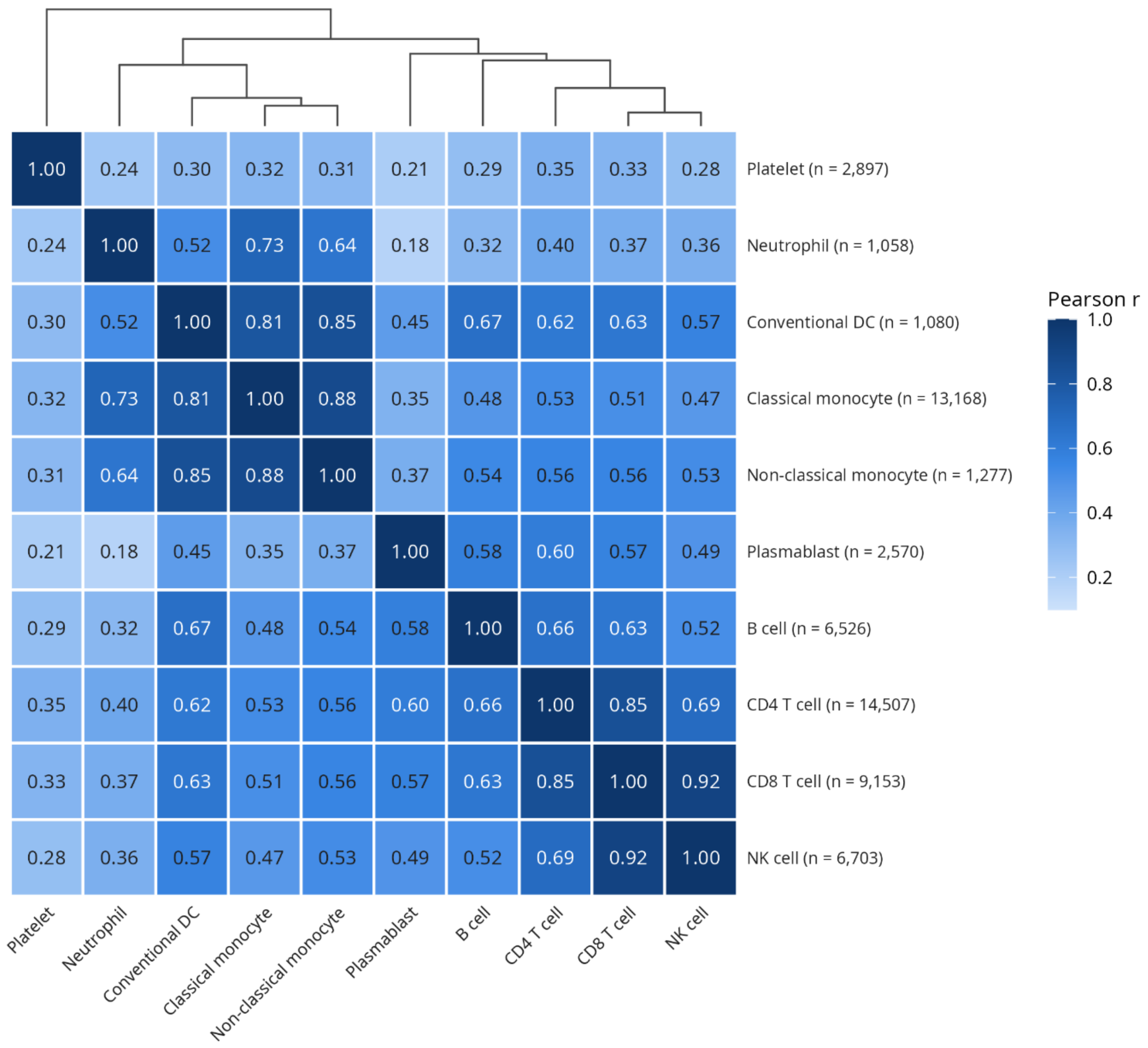


**Supplementary Fig. 1. Similarity of cell-type expression profiles in COVID-19 training data.** Heatmap of mean expression-profile similarity across the ten cell types in the COVID-19 training reference, calculated from 2,000 variable genes after normalization. Cell types were hierarchically clustered by average linkage based on expression similarity. Numbers in parentheses indicate cell counts per cell type. The most similar pairs were CD8 T and NK cells, CD4 T and CD8 T cells, CD4 T and NK cells, classical and non-classical monocytes, conventional dendritic cells with both monocyte types, and neutrophils with classical monocytes.

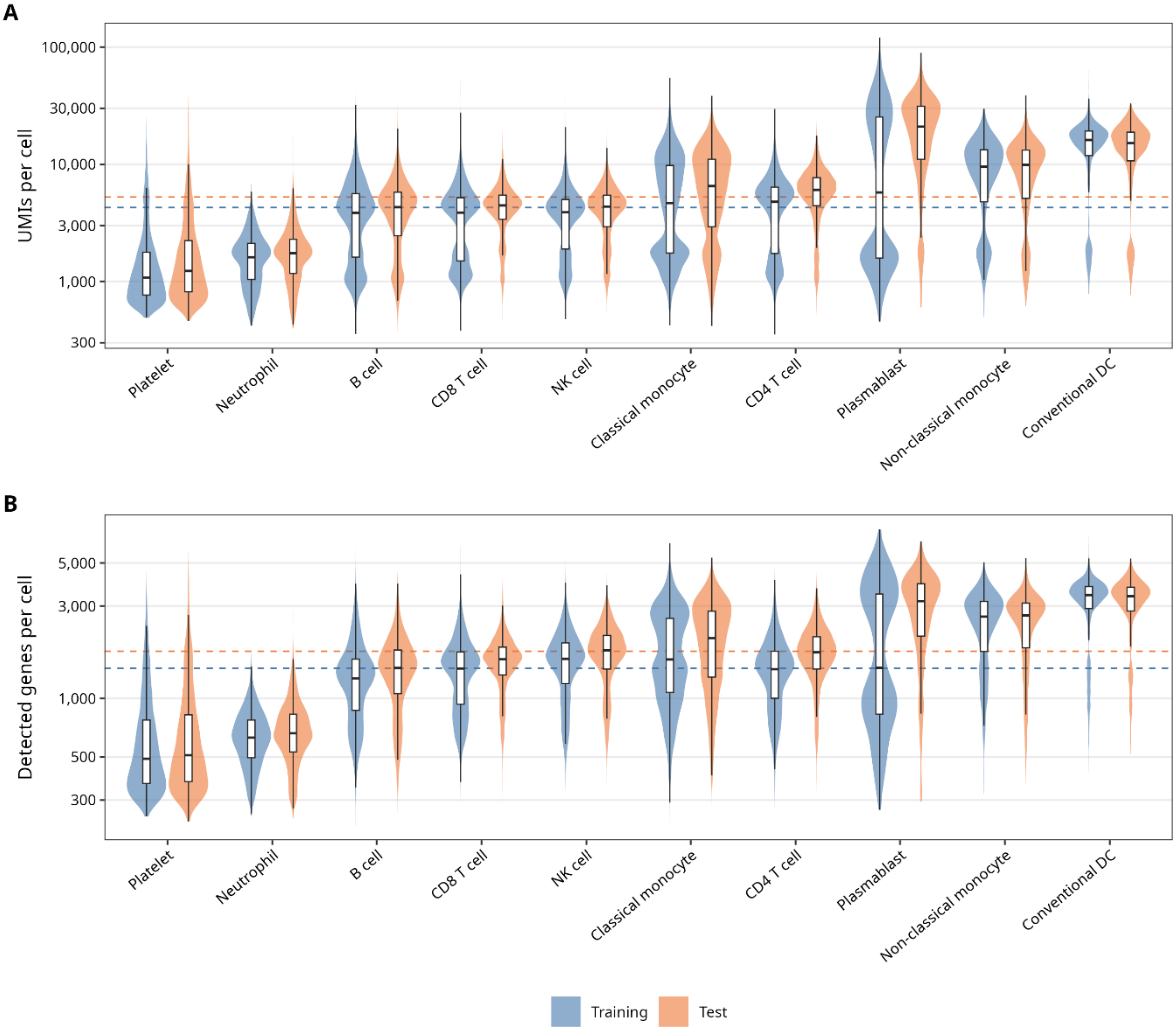


**Supplementary Fig. 2. Sequence depth per cell type in the COVID-19 single-cell reference. A** Unique molecular identifiers (UMIs) per cell for each cell type in the training (blue) and test (orange) single-cell partitions used to generate training and test pseudobulks. **B** Detected genes per cell for the same cells. In both panels, violins show the full distribution, scaled to equal width. Boxplots show the median and interquartile range, with whiskers extending to 1.5 times the interquartile range. Dashed lines indicate the median across cell types in each dataset. Cell types are ordered by their median UMI count in the training data. Y-axes are on a log10 scale.

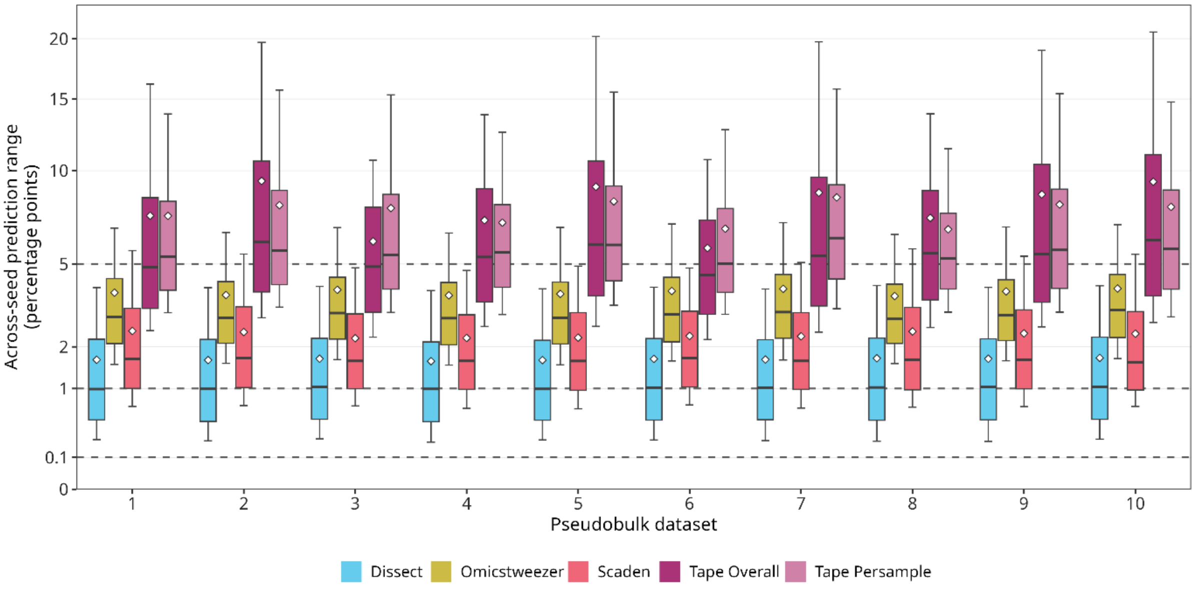


**Supplementary Fig. 3. Reproducibility of deep-learning deconvolution across training runs.** Each method was trained ten times on ten independently simulated pseudobulk datasets (runs) of the COVID immune atlas, capturing the variability that arises when the model is retrained repeatedly on identical data. For every sample and cell type, the prediction range was calculated as the difference between the highest and lowest estimated proportion across fits. Boxplots summarize these ranges for each dataset and method. Whiskers indicate the $10^{th}$ to $90^{th}$ percentiles and white diamond the mean. Dashed horizontal lines mark prediction ranges of 0.1, 1, and 5 percentage points for comparison with cell populations at the corresponding abundances.

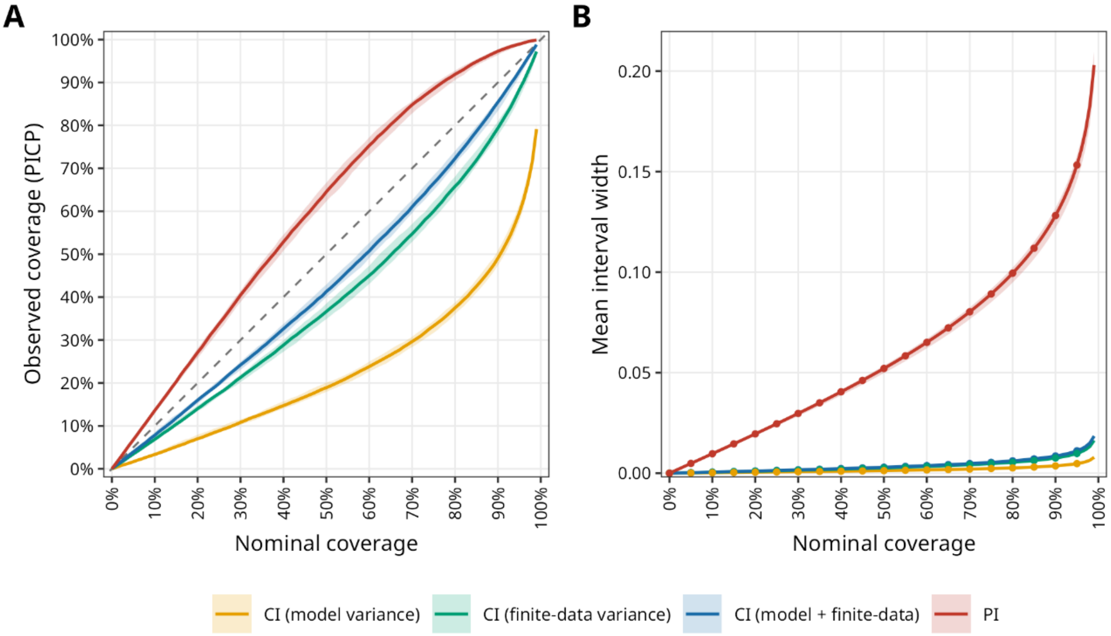



**Supplementary Fig. 4. Calibration and width of QUASAR confidence and prediction intervals in the simulated benchmark.** **A** Observed coverage across nominal levels for confidence intervals (CI) based on model variance alone (orange), finite-training-data variance alone (green), or both components (blue), and prediction intervals (PI, red). CI were evaluated against the known cell-type proportions and PI against noisy Dirichlet targets centered on those proportions. The dashed diagonal marks agreement between observed and nominal coverage. **B** Mean interval width in proportion units. Coverage and width were calculated across samples and cell types within each fit. Lines show medians and shared bands show minimum-maximum ranges across ten fits spanning three fixed simulation functions, each on 1,000 test mixtures.

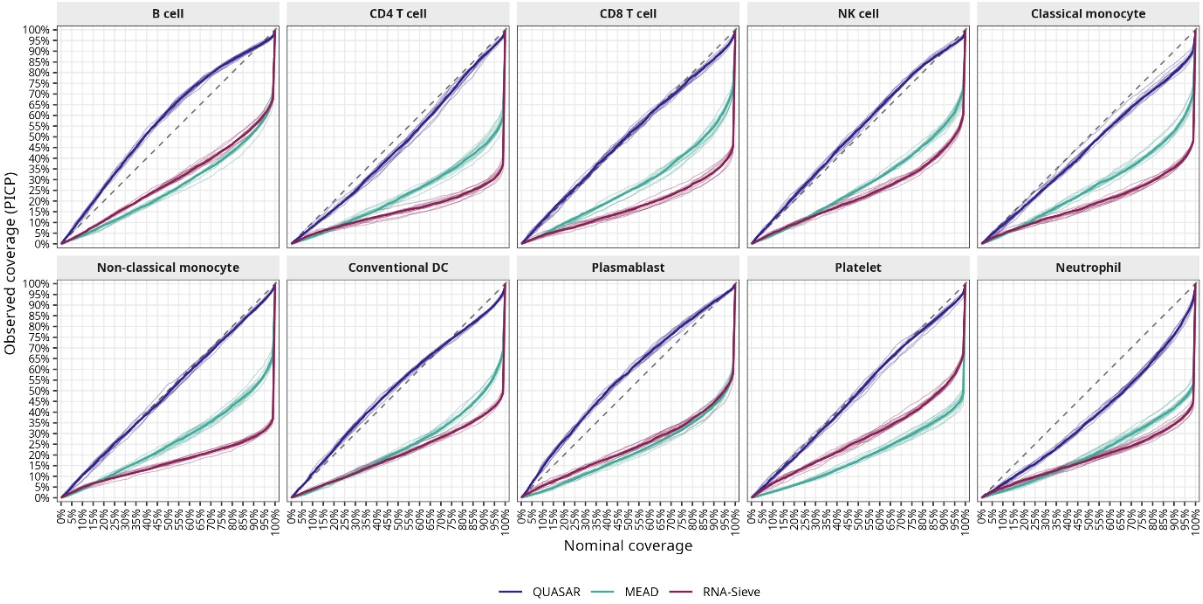


**Supplementary Fig. 5. Cell-type specific calibration across ten pseudobulk datasets.** Observed coverage reported across nominal coverage levels for each cell type. Median values are indicated by the main curves, with thinner lines representing individual datasets.

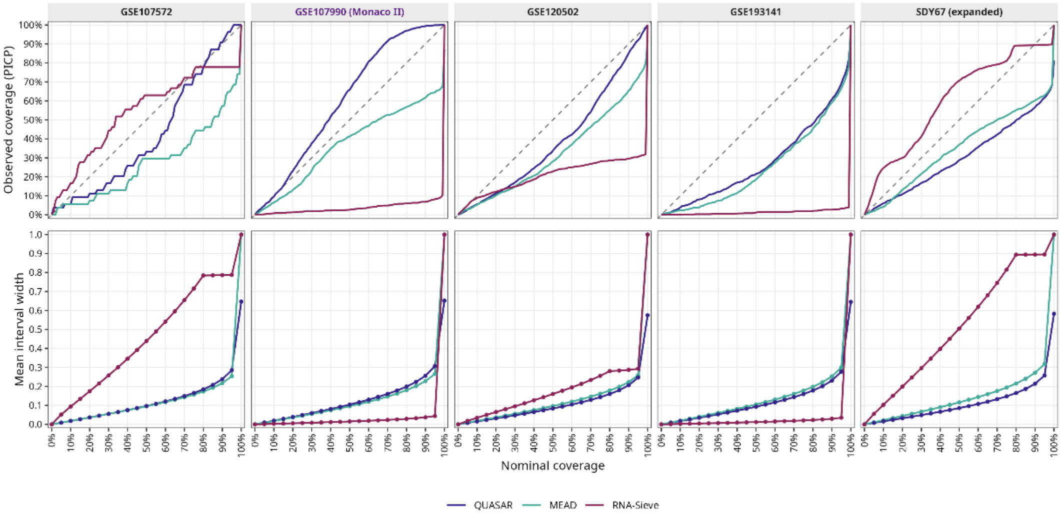


**Supplementary Fig. 6. Calibration and interval width of uncertainty estimates on five real bulk datasets.** Top: observed prediction interval coverage probability (PICP) across nominal coverage levels for QUASAR, MEAD, and RNA-Sieve in GSE107572, GSE107990 (Monaco II), GSE120502, GSE193141, and the expanded SDY67 cohort, using flow-cytometry proportions as ground truth. The dashed diagonal indicates exact agreement between observed and nominal coverage levels. The purple dataset label marks the microarray dataset GSE107990, while the remaining datasets are RNA-seq.

**A**

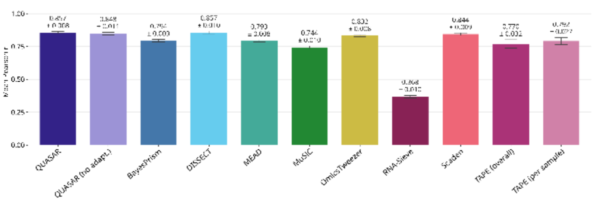


**B**

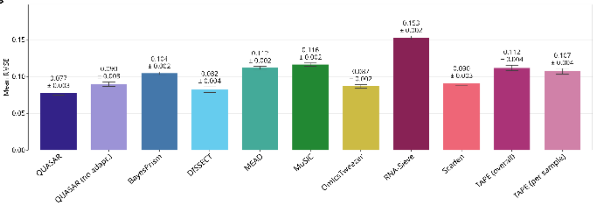


**C**

| | Pearson r | | | | | | | | | | |
|---|---|---|---|---|---|---|---|---|---|---|---|
| | **QUASAR** | **QUASAR (no adapt.)** | **BayesPrism** | **DISSECT** | **MEAD** | **MuSiC** | **OmicsTweezer** | **RNA-Sieve** | **Scaden** | **TAPE (overall)** | **TAPE (per sample)** |
| B cell | **0.949 ± 0.009** | 0.938 ± 0.012 | 0.889 ± 0.019 | 0.933 ± 0.011 | 0.860 ± 0.020 | 0.843 ± 0.025 | 0.904 ± 0.017 | -0.030 ± 0.021 | 0.935 ± 0.009 | 0.918 ± 0.020 | 0.914 ± 0.021 |
| CD4 T cell | **0.906 ± 0.011** | 0.896 ± 0.012 | 0.820 ± 0.022 | 0.897 ± 0.012 | 0.859 ± 0.015 | 0.750 ± 0.025 | 0.864 ± 0.009 | -0.080 ± 0.018 | 0.887 ± 0.013 | 0.863 ± 0.017 | 0.868 ± 0.013 |
| CD8 T cell | **0.920 ± 0.010** | 0.904 ± 0.013 | 0.777 ± 0.037 | 0.907 ± 0.014 | 0.856 ± 0.020 | 0.672 ± 0.034 | 0.852 ± 0.020 | 0.624 ± 0.042 | 0.910 ± 0.012 | 0.536 ± 0.329 | 0.636 ± 0.260 |
| classical monocyte | **0.884 ± 0.019** | 0.871 ± 0.018 | 0.829 ± 0.026 | 0.869 ± 0.023 | 0.768 ± 0.031 | 0.772 ± 0.021 | 0.860 ± 0.032 | 0.788 ± 0.032 | 0.861 ± 0.023 | 0.791 ± 0.115 | 0.825 ± 0.057 |
| conventional dendritic cell | 0.824 ± 0.031 | 0.819 ± 0.036 | 0.733 ± 0.035 | 0.831 ± 0.035 | 0.786 ± 0.026 | 0.770 ± 0.042 | **0.838 ± 0.029** | -0.068 ± 0.019 | 0.837 ± 0.031 | 0.823 ± 0.035 | 0.821 ± 0.032 |
| natural killer cell | **0.937 ± 0.009** | 0.922 ± 0.007 | 0.872 ± 0.019 | 0.927 ± 0.008 | 0.901 ± 0.017 | 0.760 ± 0.017 | 0.890 ± 0.013 | 0.855 ± 0.021 | 0.926 ± 0.010 | 0.850 ± 0.180 | 0.873 ± 0.124 |
| neutrophil | 0.612 ± 0.042 | **0.684 ± 0.037** | 0.463 ± 0.053 | 0.677 ± 0.035 | 0.459 ± 0.054 | 0.316 ± 0.047 | 0.609 ± 0.052 | -0.025 ± 0.027 | 0.647 ± 0.035 | 0.510 ± 0.087 | 0.576 ± 0.056 |
| non-classical monocyte | 0.874 ± 0.025 | 0.861 ± 0.024 | 0.855 ± 0.018 | 0.860 ± 0.024 | **0.883 ± 0.019** | 0.860 ± 0.022 | 0.866 ± 0.025 | 0.876 ± 0.019 | 0.863 ± 0.022 | 0.878 ± 0.026 | 0.881 ± 0.023 |
| plasmablast | 0.839 ± 0.020 | 0.795 ± 0.008 | **0.879 ± 0.010** | 0.872 ± 0.014 | 0.795 ± 0.012 | 0.844 ± 0.018 | 0.876 ± 0.017 | 0.797 ± 0.014 | 0.844 ± 0.011 | 0.804 ± 0.031 | 0.795 ± 0.023 |
| platelet | 0.824 ± 0.022 | 0.787 ± 0.027 | 0.827 ± 0.019 | 0.798 ± 0.026 | 0.765 ± 0.022 | **0.855 ± 0.020** | 0.765 ± 0.030 | -0.055 ± 0.035 | 0.733 ± 0.032 | 0.731 ± 0.026 | 0.729 ± 0.029 |

| | RMSE | | | | | | | | | | |
|---|---|---|---|---|---|---|---|---|---|---|---|
| | **QUASAR** | **QUASAR (no adapt.)** | **BayesPrism** | **DISSECT** | **MEAD** | **MuSiC** | **OmicsTweezer** | **RNA-Sieve** | **Scaden** | **TAPE (overall)** | **TAPE (per sample)** |
| B cell | **0.047 ± 0.003** | 0.054 ± 0.004 | 0.072 ± 0.002 | 0.054 ± 0.004 | 0.082 ± 0.002 | 0.097 ± 0.005 | 0.071 ± 0.004 | 0.197 ± 0.008 | 0.053 ± 0.003 | 0.065 ± 0.012 | 0.063 ± 0.010 |
| CD4 T cell | 0.069 ± 0.003 | 0.069 ± 0.004 | 0.091 ± 0.005 | **0.066 ± 0.004** | 0.077 ± 0.003 | 0.113 ± 0.007 | 0.078 ± 0.005 | 0.195 ± 0.010 | 0.072 ± 0.004 | 0.090 ± 0.007 | 0.084 ± 0.007 |
| CD8 T cell | **0.060 ± 0.004** | 0.067 ± 0.004 | 0.097 ± 0.003 | 0.064 ± 0.005 | 0.083 ± 0.003 | 0.126 ± 0.007 | 0.088 ± 0.007 | 0.128 ± 0.004 | 0.064 ± 0.004 | 0.128 ± 0.038 | 0.122 ± 0.042 |
| classical monocyte | 0.083 ± 0.004 | 0.081 ± 0.005 | 0.103 ± 0.005 | 0.083 ± 0.005 | 0.117 ± 0.005 | 0.114 ± 0.005 | 0.082 ± 0.005 | 0.099 ± 0.005 | **0.077 ± 0.003** | 0.093 ± 0.019 | 0.088 ± 0.014 |
| conventional dendritic cell | 0.084 ± 0.009 | 0.092 ± 0.009 | 0.117 ± 0.008 | 0.085 ± 0.010 | 0.117 ± 0.008 | 0.100 ± 0.010 | 0.088 ± 0.008 | 0.176 ± 0.007 | **0.084 ± 0.009** | 0.095 ± 0.007 | 0.089 ± 0.010 |
| natural killer cell | **0.051 ± 0.004** | 0.069 ± 0.004 | 0.072 ± 0.003 | 0.061 ± 0.005 | 0.067 ± 0.004 | 0.168 ± 0.004 | 0.072 ± 0.003 | 0.079 ± 0.004 | 0.057 ± 0.004 | 0.072 ± 0.022 | 0.069 ± 0.024 |
| neutrophil | 0.135 ± 0.011 | 0.125 ± 0.003 | 0.140 ± 0.007 | 0.132 ± 0.003 | 0.145 ± 0.010 | 0.188 ± 0.005 | **0.125 ± 0.009** | 0.175 ± 0.012 | 0.143 ± 0.011 | 0.151 ± 0.010 | 0.148 ± 0.010 |
| non-classical monocyte | **0.070 ± 0.008** | 0.078 ± 0.007 | 0.101 ± 0.006 | 0.076 ± 0.007 | 0.072 ± 0.006 | 0.077 ± 0.006 | 0.077 ± 0.007 | 0.079 ± 0.006 | 0.084 ± 0.005 | 0.091 ± 0.011 | 0.083 ± 0.010 |
| plasmablast | **0.082 ± 0.007** | 0.158 ± 0.005 | 0.157 ± 0.005 | 0.110 ± 0.012 | 0.236 ± 0.007 | 0.102 ± 0.004 | 0.086 ± 0.007 | 0.161 ± 0.004 | 0.142 ± 0.014 | 0.195 ± 0.022 | 0.189 ± 0.023 |
| platelet | 0.092 ± 0.005 | 0.103 ± 0.006 | 0.094 ± 0.006 | 0.091 ± 0.005 | 0.121 ± 0.006 | **0.077 ± 0.006** | 0.100 ± 0.008 | 0.236 ± 0.006 | 0.127 ± 0.015 | 0.136 ± 0.014 | 0.134 ± 0.025 |

**D**

| Method | Mean JSD | SD |
|---|---|---|
| **QUASAR** | **0.255** | **0.097** |
| QUASAR (no adapt.) | 0.265 | 0.102 |
| BayesPrism | 0.311 | 0.105 |
| DISSECT | 0.257 | 0.095 |
| MEAD | 0.338 | 0.105 |
| MuSiC | 0.356 | 0.139 |
| OmicsTweezer | 0.309 | 0.095 |
| RNA-Sieve | 0.450 | 0.140 |
| Scaden | 0.290 | 0.093 |
| TAPE (overall) | 0.359 | 0.097 |
| TAPE (per sample) | 0.347 | 0.100 |

**Supplementary Fig. 7. Deconvolution accuracy under healthy-to-COVID-19 reference mismatch.** Methods used healthy reference data to estimate cell-type proportions in ten COVID-19 test pseudobulk datasets. QUASAR was evaluated with and without domain adaptation, and TAPE in overall and high-resolution (per sample) modes. **A-B** Mean Pearson correlation and RMSE across cell types, summarizes across the ten datasets. Error bars show standard deviations. **C** Cell-type-specific Pearson correlation and RMSE, reported as mean and standard deviation across datasets. Bold and underlined values indicate the best and second-best results, respectively. **D** Mean and standard deviation of sample-wise Jensen-Shannon distance (JSD), pooled across datasets.

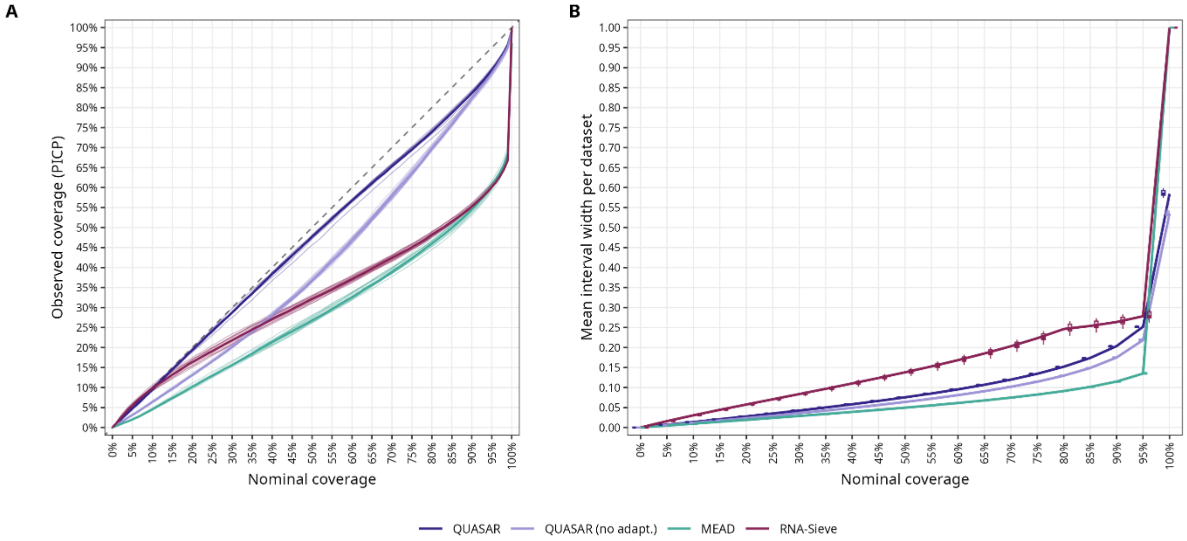


**Supplementary Fig. 8. Overall interval coverage and width under healthy-to-COVID-19 reference mismatch.** QUASAR prediction intervals, with and without domain adaptation, were compared with Confidence intervals from MEAD and RNA-Sieve across ten test datasets. **A** Observed prediction interval coverage probability (PICP) across nominal coverage levels, calculated over samples and cell types. Thin lines represent individual datasets, thick lines show the median, and shared bands indicate the interquartile range. The dashed diagonal marks agreement between observed and nominal coverage. **B** Mean interval width within each dataset across nominal coverage levels. Lines connect medians across datasets. Boxplots show medians and interquartile ranges, with whiskers extending to observations within 1.5 times the interquartile range.

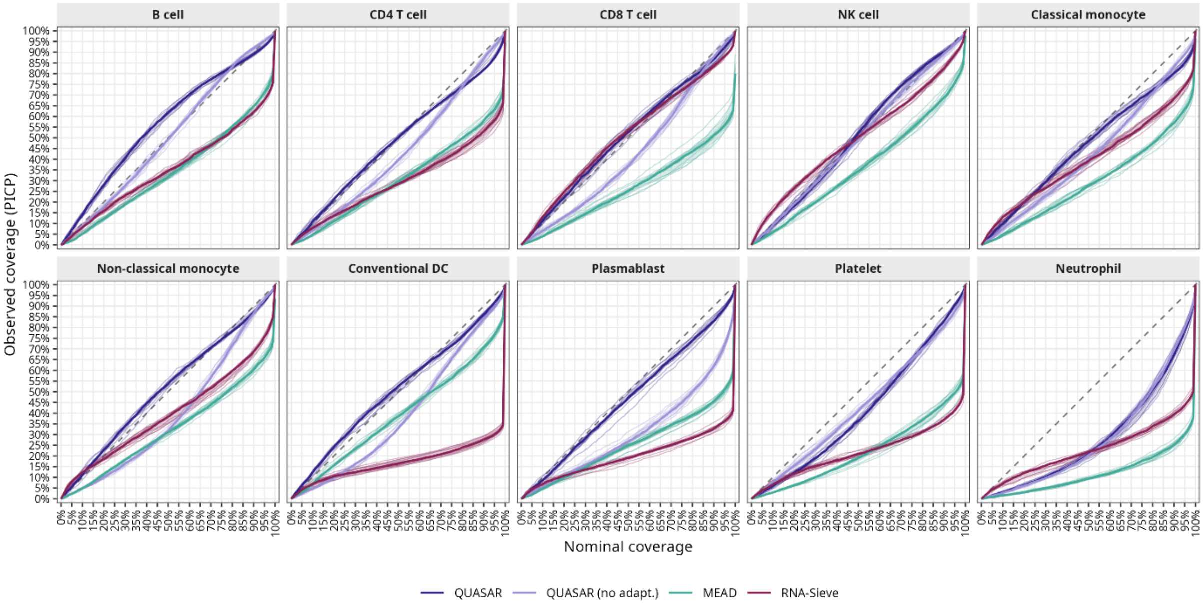


**Supplementary Fig. 9. Cell-type-specific interval coverage under healthy-to-COVID-19 reference mismatch.** Observed prediction interval coverage probability (PICP) across nominal coverage levels for ten cell types, comparing QUASAR with and without domain adaptation, MEAD and RNA-Sieve. Thin lines represent individual datasets, thick lines show medians across the ten datasets, and shared bands indicate interquartile ranges. Dashed diagonal mark agreement between observed and nominal coverage.

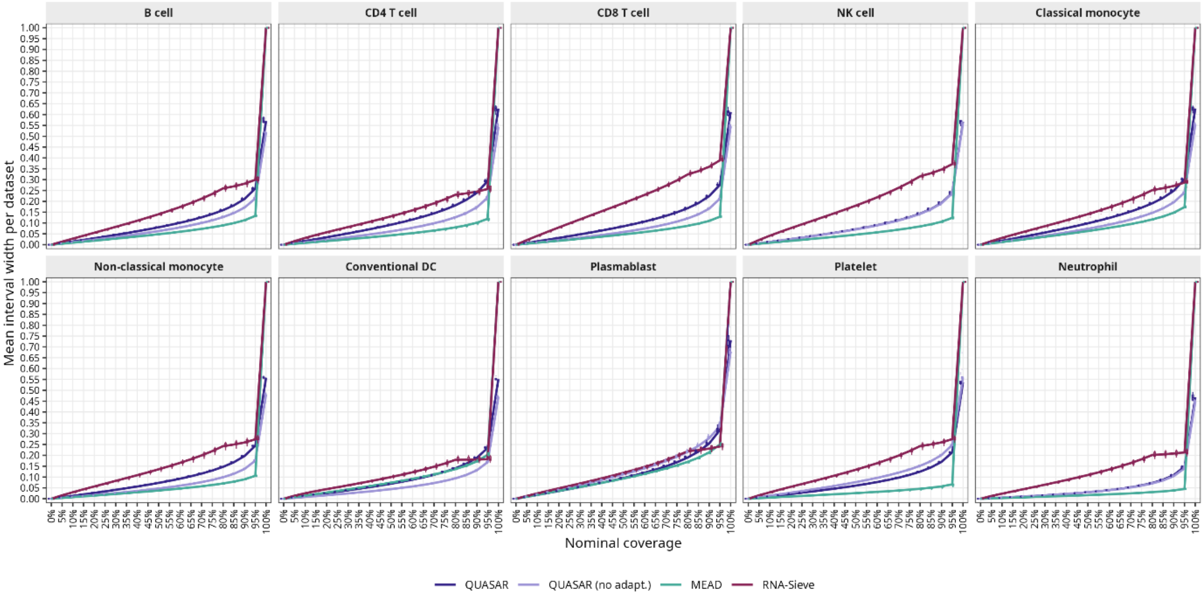


**Supplementary Fig. 10. Cell-type-specific interval widths under healthy-to-COVID-19 reference mismatch.** Mean interval width across nomina coverage levels for QUASAR with and without domain adaptation, MEAD and RNA-Sieve. Widths were averaged across samples separately for each cell type and dataset and are expression in proportion units. Lines connect medians across the ten datasets. Boxplots show medians and interquartile ranges, with whiskers extending to observations within 1.5 times the interquartile range.

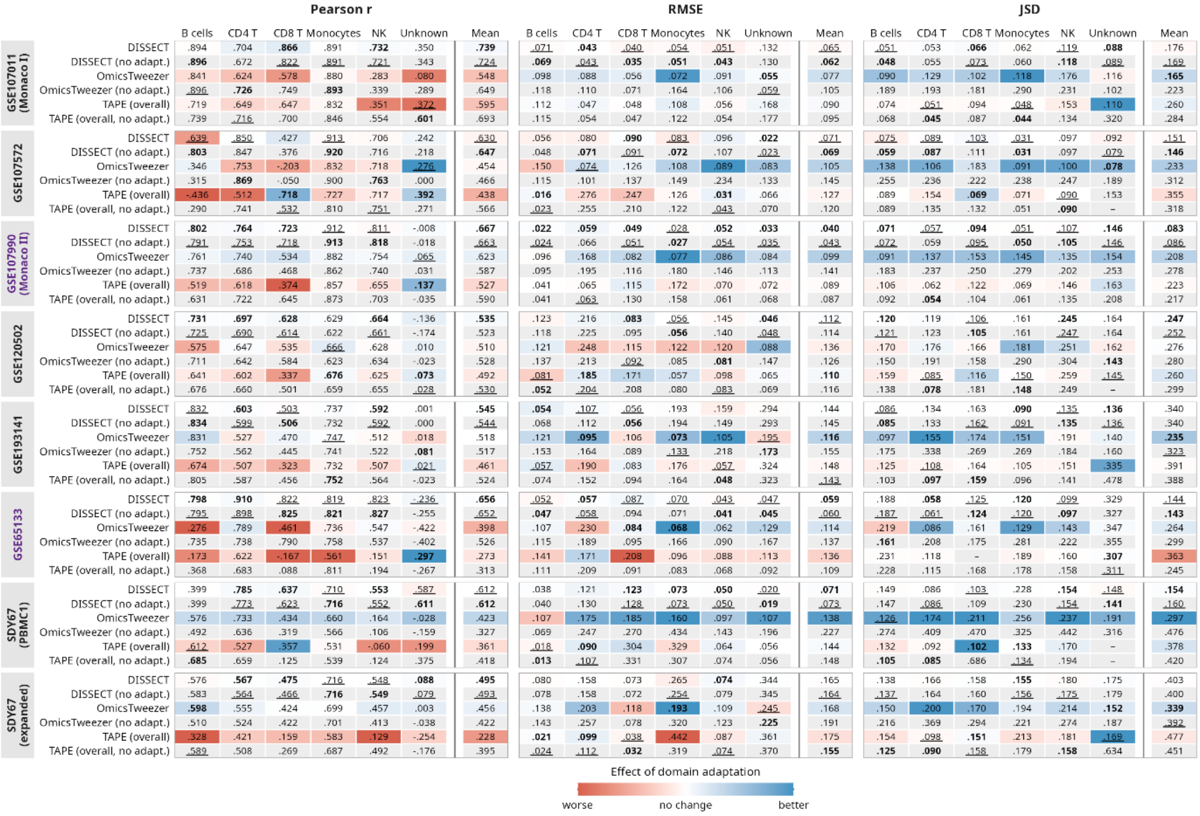

| | | **Pearson r** | | | | | | |
|---|---|---|---|---|---|---|---|---|
| | | B cells | CD4 T | CD8 T | Monocytes | NK | Unknown | Mean |
| **GSE107011 (Monaco I)** | DISSECT | .894 | .704 | **.866** | .891 | **.732** | .350 | **.739** |
| | DISSECT (no adapt.) | **.896** | .672 | .822 | .891 | .721 | .343 | .724 |
| | OmicsTweezer | .841 | .624 | .578 | .880 | .283 | .080 | .548 |
| | OmicsTweezer (no adapt.) | .896 | **.726** | .749 | **.893** | .339 | .289 | .649 |
| | TAPE (overall) | .719 | .649 | .647 | .832 | .351 | .372 | .595 |
| | TAPE (overall, no adapt.) | .739 | .716 | .700 | .846 | .554 | **.601** | .693 |
| **GSE107572** | DISSECT | .639 | .850 | .427 | .913 | .706 | .242 | .630 |
| | DISSECT (no adapt.) | **.803** | .847 | .376 | **.920** | .716 | .218 | **.647** |
| | OmicsTweezer | .346 | .753 | -.203 | .832 | .718 | .276 | .454 |
| | OmicsTweezer (no adapt.) | .315 | **.869** | -.050 | .900 | **.763** | .000 | .466 |
| | TAPE (overall) | -.436 | .512 | **.718** | .727 | .717 | **.392** | .438 |
| | TAPE (overall, no adapt.) | .290 | .741 | .532 | .810 | .751 | .271 | .566 |
| **GSE107990 (Monaco II)** | DISSECT | **.802** | **.764** | **.723** | .912 | .811 | -.008 | **.667** |
| | DISSECT (no adapt.) | .791 | .753 | .718 | **.913** | **.818** | -.018 | .663 |
| | OmicsTweezer | .761 | .740 | .534 | .882 | .754 | .065 | .623 |
| | OmicsTweezer (no adapt.) | .737 | .686 | .468 | .862 | .740 | .031 | .587 |
| | TAPE (overall) | .519 | .618 | .374 | .857 | .655 | **.137** | .527 |
| | TAPE (overall, no adapt.) | .631 | .722 | .645 | .873 | .703 | -.035 | .590 |
| **GSE120502** | DISSECT | **.731** | **.697** | **.628** | .629 | **.664** | -.136 | **.535** |
| | DISSECT (no adapt.) | .725 | .690 | .614 | .622 | .661 | -.174 | .523 |
| | OmicsTweezer | .575 | .647 | .535 | .666 | .628 | .010 | .510 |
| | OmicsTweezer (no adapt.) | .711 | .642 | .584 | .623 | .634 | -.023 | .528 |
| | TAPE (overall) | .641 | .602 | .337 | **.676** | .625 | **.073** | .492 |
| | TAPE (overall, no adapt.) | .676 | .660 | .501 | .659 | .655 | .028 | .530 |
| **GSE193141** | DISSECT | .832 | **.603** | .503 | .737 | **.592** | .001 | **.545** |
| | DISSECT (no adapt.) | **.834** | .599 | **.506** | .732 | .592 | .000 | .544 |
| | OmicsTweezer | .831 | .527 | .470 | .747 | .512 | .018 | .518 |
| | OmicsTweezer (no adapt.) | .752 | .562 | .445 | .741 | .522 | **.081** | .517 |
| | TAPE (overall) | .674 | .507 | .323 | .732 | .507 | .021 | .461 |
| | TAPE (overall, no adapt.) | .805 | .587 | .456 | **.752** | .564 | -.023 | .524 |
| **GSE65133** | DISSECT | **.798** | **.910** | .822 | .819 | .823 | -.236 | **.656** |
| | DISSECT (no adapt.) | .795 | .898 | **.825** | **.821** | **.827** | -.255 | .652 |
| | OmicsTweezer | .276 | .789 | .461 | .736 | .547 | -.422 | .398 |
| | OmicsTweezer (no adapt.) | .735 | .738 | .790 | .758 | .537 | -.402 | .526 |
| | TAPE (overall) | .173 | .622 | -.167 | .561 | .151 | **.297** | .273 |
| | TAPE (overall, no adapt.) | .368 | .683 | .088 | .811 | .194 | -.267 | .313 |
| **SDY67 (PBMC1)** | DISSECT | .399 | **.785** | **.637** | .710 | **.553** | .587 | .612 |
| | DISSECT (no adapt.) | .399 | .773 | .623 | **.716** | .552 | **.611** | **.612** |
| | OmicsTweezer | .576 | .733 | .434 | .660 | .164 | -.028 | .423 |
| | OmicsTweezer (no adapt.) | .492 | .636 | .319 | .566 | .106 | -.159 | .327 |
| | TAPE (overall) | .612 | .527 | .357 | .531 | -.060 | .199 | .361 |
| | TAPE (overall, no adapt.) | **.685** | .659 | .125 | .539 | .124 | .375 | .418 |
| **SDY67 (expanded)** | DISSECT | .576 | **.567** | **.475** | .716 | .548 | **.088** | **.495** |
| | DISSECT (no adapt.) | .583 | .564 | .466 | **.716** | **.549** | .079 | .493 |
| | OmicsTweezer | **.598** | .555 | .424 | .699 | .457 | .003 | .456 |
| | OmicsTweezer (no adapt.) | .510 | .524 | .422 | .701 | .413 | -.038 | .422 |
| | TAPE (overall) | .328 | .421 | .159 | .583 | .129 | -.254 | .228 |
| | TAPE (overall, no adapt.) | .589 | .508 | .269 | .687 | .492 | -.176 | .395 |

| | | **RMSE** | | | | | | |
|---|---|---|---|---|---|---|---|---|
| | | B cells | CD4 T | CD8 T | Monocytes | NK | Unknown | Mean |
| **GSE107011 (Monaco I)** | DISSECT | .071 | **.043** | .040 | .054 | .051 | .132 | .065 |
| | DISSECT (no adapt.) | **.069** | .043 | **.035** | **.051** | **.043** | .130 | **.062** |
| | OmicsTweezer | .098 | .088 | .056 | .072 | .091 | **.055** | .077 |
| | OmicsTweezer (no adapt.) | .118 | .110 | .071 | .164 | .106 | .059 | .105 |
| | TAPE (overall) | .112 | .047 | .048 | .108 | .056 | .168 | .090 |
| | TAPE (overall, no adapt.) | .115 | .054 | .047 | .122 | .054 | .177 | .095 |
| **GSE107572** | DISSECT | .056 | .080 | **.090** | .083 | .096 | **.022** | .071 |
| | DISSECT (no adapt.) | .048 | **.071** | .091 | **.072** | .107 | .023 | **.069** |
| | OmicsTweezer | .150 | .074 | .126 | .108 | .089 | .083 | .105 |
| | OmicsTweezer (no adapt.) | .115 | .101 | .137 | .149 | .234 | .133 | .145 |
| | TAPE (overall) | **.016** | .276 | .247 | .126 | **.031** | .066 | .127 |
| | TAPE (overall, no adapt.) | .023 | .255 | .210 | .122 | .043 | .070 | .120 |
| **GSE107990 (Monaco II)** | DISSECT | **.022** | **.059** | **.049** | .028 | **.052** | **.033** | **.040** |
| | DISSECT (no adapt.) | .024 | .066 | .051 | **.027** | .054 | .035 | .043 |
| | OmicsTweezer | .096 | .168 | .082 | .077 | .086 | .084 | .099 |
| | OmicsTweezer (no adapt.) | .095 | .195 | .116 | .180 | .146 | .113 | .141 |
| | TAPE (overall) | .041 | .065 | .115 | .172 | .070 | .072 | .089 |
| | TAPE (overall, no adapt.) | .041 | .063 | .130 | .158 | .061 | .068 | .087 |
| **GSE120502** | DISSECT | .123 | .216 | **.083** | .056 | .145 | **.046** | .112 |
| | DISSECT (no adapt.) | .118 | .225 | .095 | **.056** | .140 | .048 | .114 |
| | OmicsTweezer | .121 | .248 | .115 | .122 | .120 | .088 | .136 |
| | OmicsTweezer (no adapt.) | .137 | .213 | .092 | .085 | **.081** | .147 | .126 |
| | TAPE (overall) | .081 | **.185** | .171 | .057 | .098 | .065 | **.110** |
| | TAPE (overall, no adapt.) | **.052** | .204 | .208 | .080 | .083 | .069 | .116 |
| **GSE193141** | DISSECT | **.054** | .107 | .056 | .193 | .159 | .294 | .144 |
| | DISSECT (no adapt.) | .068 | .112 | **.056** | .194 | .149 | .293 | .145 |
| | OmicsTweezer | .121 | **.095** | .106 | **.073** | .105 | .195 | **.116** |
| | OmicsTweezer (no adapt.) | .153 | .164 | .089 | .133 | .218 | **.173** | .155 |
| | TAPE (overall) | .057 | .190 | .083 | .176 | .057 | .324 | .148 |
| | TAPE (overall, no adapt.) | .074 | .152 | .094 | .164 | **.048** | .323 | .143 |
| **GSE65133** | DISSECT | .052 | **.057** | .087 | .070 | .043 | .047 | **.059** |
| | DISSECT (no adapt.) | **.047** | .058 | .094 | .071 | **.041** | **.045** | .060 |
| | OmicsTweezer | .107 | .230 | **.084** | **.068** | .062 | .129 | .114 |
| | OmicsTweezer (no adapt.) | .115 | .189 | .095 | .166 | .090 | .167 | .137 |
| | TAPE (overall) | .141 | .171 | .208 | .096 | .088 | .113 | .136 |
| | TAPE (overall, no adapt.) | .111 | .209 | .091 | .083 | .068 | .092 | .109 |
| **SDY67 (PBMC1)** | DISSECT | .038 | .121 | **.123** | **.073** | **.050** | .020 | **.071** |
| | DISSECT (no adapt.) | .040 | .130 | .128 | .073 | .050 | **.019** | .073 |
| | OmicsTweezer | .107 | .175 | .185 | .160 | .097 | .107 | .138 |
| | OmicsTweezer (no adapt.) | .069 | .247 | .270 | .434 | .143 | .196 | .227 |
| | TAPE (overall) | .018 | **.090** | .304 | .329 | .064 | .056 | .144 |
| | TAPE (overall, no adapt.) | **.013** | .107 | .331 | .307 | .074 | .056 | .148 |
| **SDY67 (expanded)** | DISSECT | .080 | .158 | .073 | .265 | **.074** | .344 | .165 |
| | DISSECT (no adapt.) | .078 | .158 | .072 | .254 | .079 | .345 | .164 |
| | OmicsTweezer | .138 | .203 | .118 | **.193** | .109 | .245 | .168 |
| | OmicsTweezer (no adapt.) | .143 | .257 | .078 | .320 | .123 | **.225** | .191 |
| | TAPE (overall) | **.021** | **.099** | .038 | .442 | .087 | .361 | .175 |
| | TAPE (overall, no adapt.) | .024 | .112 | **.032** | .319 | .074 | .370 | **.155** |

| | | **JSD** | | | | | | |
|---|---|---|---|---|---|---|---|---|
| | | B cells | CD4 T | CD8 T | Monocytes | NK | Unknown | Mean |
| **GSE107011 (Monaco I)** | DISSECT | .051 | .053 | **.066** | .062 | .119 | **.088** | .176 |
| | DISSECT (no adapt.) | **.048** | .055 | .073 | .060 | **.118** | .089 | .169 |
| | OmicsTweezer | .090 | .129 | .102 | .118 | .176 | .116 | **.165** |
| | OmicsTweezer (no adapt.) | .189 | .193 | .181 | .290 | .231 | .102 | .223 |
| | TAPE (overall) | .074 | .051 | .094 | .048 | .153 | .110 | .260 |
| | TAPE (overall, no adapt.) | .068 | **.045** | .087 | **.044** | .134 | .320 | .284 |
| **GSE107572** | DISSECT | .075 | .089 | .103 | .031 | .097 | .092 | .151 |
| | DISSECT (no adapt.) | **.059** | **.087** | .111 | **.031** | .097 | .079 | **.146** |
| | OmicsTweezer | .138 | .106 | .183 | .091 | .100 | **.078** | .233 |
| | OmicsTweezer (no adapt.) | .255 | .236 | .222 | .238 | .247 | .189 | .312 |
| | TAPE (overall) | .089 | .154 | **.069** | .071 | .090 | .153 | .355 |
| | TAPE (overall, no adapt.) | .089 | .135 | .132 | .051 | **.090** | – | .318 |
| **GSE107990 (Monaco II)** | DISSECT | **.071** | .057 | **.094** | .051 | .107 | **.146** | **.083** |
| | DISSECT (no adapt.) | .072 | .059 | .095 | **.050** | **.105** | .146 | .086 |
| | OmicsTweezer | .091 | .137 | .153 | .145 | .135 | .154 | .208 |
| | OmicsTweezer (no adapt.) | .183 | .237 | .250 | .279 | .202 | .253 | .278 |
| | TAPE (overall) | .106 | .062 | .122 | .069 | .146 | .163 | .223 |
| | TAPE (overall, no adapt.) | .092 | **.054** | .104 | .061 | .135 | .208 | .217 |
| **GSE120502** | DISSECT | **.120** | .119 | .106 | .161 | **.245** | .164 | **.247** |
| | DISSECT (no adapt.) | .121 | .123 | **.105** | .161 | .247 | .164 | .252 |
| | OmicsTweezer | .170 | .176 | .166 | .181 | .251 | .162 | .276 |
| | OmicsTweezer (no adapt.) | .150 | .191 | .158 | .290 | .304 | **.143** | .280 |
| | TAPE (overall) | .159 | .085 | .116 | .150 | .259 | .145 | .260 |
| | TAPE (overall, no adapt.) | .138 | **.078** | .181 | **.148** | .249 | – | .299 |
| **GSE193141** | DISSECT | .086 | .134 | .163 | **.090** | .135 | **.136** | .340 |
| | DISSECT (no adapt.) | **.085** | .133 | .162 | .091 | **.135** | .136 | .340 |
| | OmicsTweezer | .097 | .155 | .174 | .151 | .191 | .140 | **.235** |
| | OmicsTweezer (no adapt.) | .175 | .338 | .269 | .269 | .184 | .160 | .323 |
| | TAPE (overall) | .125 | .108 | .164 | .105 | .151 | .335 | .391 |
| | TAPE (overall, no adapt.) | .103 | **.097** | **.159** | .096 | .141 | .478 | .388 |
| **GSE65133** | DISSECT | .188 | **.058** | .125 | **.120** | .099 | .329 | .144 |
| | DISSECT (no adapt.) | .187 | .061 | **.124** | .120 | **.097** | .327 | **.143** |
| | OmicsTweezer | .219 | .086 | .161 | .129 | .143 | .347 | .264 |
| | OmicsTweezer (no adapt.) | **.161** | .208 | .175 | .281 | .222 | .355 | .299 |
| | TAPE (overall) | .231 | .118 | – | .189 | .160 | **.307** | .363 |
| | TAPE (overall, no adapt.) | .228 | .115 | .168 | .178 | .158 | .311 | .245 |
| **SDY67 (PBMC1)** | DISSECT | .149 | .086 | .103 | .228 | **.154** | .148 | **.154** |
| | DISSECT (no adapt.) | .147 | .086 | .109 | .230 | .154 | **.141** | .160 |
| | OmicsTweezer | .126 | .174 | .211 | .256 | .237 | .191 | .297 |
| | OmicsTweezer (no adapt.) | .274 | .409 | .470 | .325 | .442 | .316 | .476 |
| | TAPE (overall) | .132 | .092 | **.102** | **.133** | .170 | – | .378 |
| | TAPE (overall, no adapt.) | **.105** | **.085** | .686 | .134 | .194 | – | .420 |
| **SDY67 (expanded)** | DISSECT | .138 | .166 | .158 | **.155** | .180 | .175 | .403 |
| | DISSECT (no adapt.) | .137 | .164 | .160 | .156 | .175 | .179 | .400 |
| | OmicsTweezer | .150 | .200 | .170 | .194 | .214 | **.152** | **.339** |
| | OmicsTweezer (no adapt.) | .216 | .369 | .294 | .221 | .274 | .187 | .392 |
| | TAPE (overall) | .154 | .098 | **.151** | .213 | .181 | .169 | .477 |
| | TAPE (overall, no adapt.) | **.125** | **.090** | .158 | .179 | **.158** | .634 | .451 |



**Supplementary Fig. 11. Effect of domain adaptation on cell-type deconvolution in real bulk RNA-seq.** DISSECT, OmicsTweezer, and TAPE were evaluated with and without domain adaptation across eight real bulk datasets with ground-truth cell-type proportions. Pearson correlation, root mean square error (RMSE), and Jensen-Shannon distance (JSD) are shown for each cell type and as the mean across cell types. Cell color indicates the change caused by domain adaptation relative to the corresponding unadapted model, with blue indicating improved or read worse performance. Bold values mark the best result and underline the second-best result. Purple dataset labels denote microarray datasets.

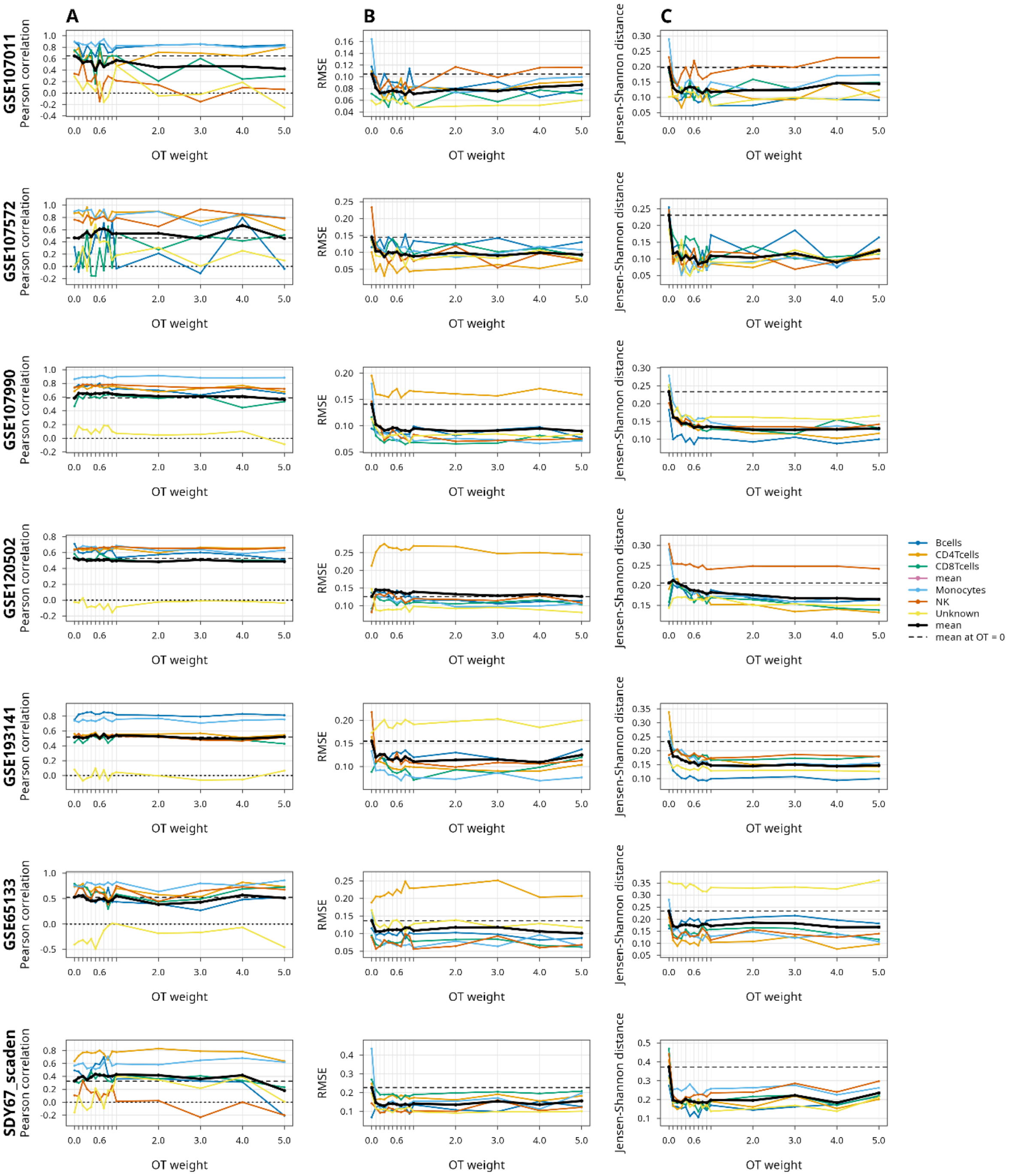



**Supplementary Fig. 12. Effect of the optimal-transport weight on OmicsTweezer accuracy in real bulk RNA-seq.** OmicsTweezer was run at fifteen OT weights (0-1 in steps of 0.1, then 2-5) on eight bulk datasets with cytometry-derived ground-truth proportions, using a combined 10x Genomics peripheral blood mononuclear cell reference. Rows are datasets. Panels show **A** Pearson correlation, **B** root mean square error (RMSE) and **C** Jensen-Shannon distance against OT weight. Colored lines are individual cell types, the thick black line the mean, and the dashed line that mean at Ot weight = 0 (OT disabled). Better performance corresponds to higher correlation and to lower RMSE and Jensen-Shannon distance.

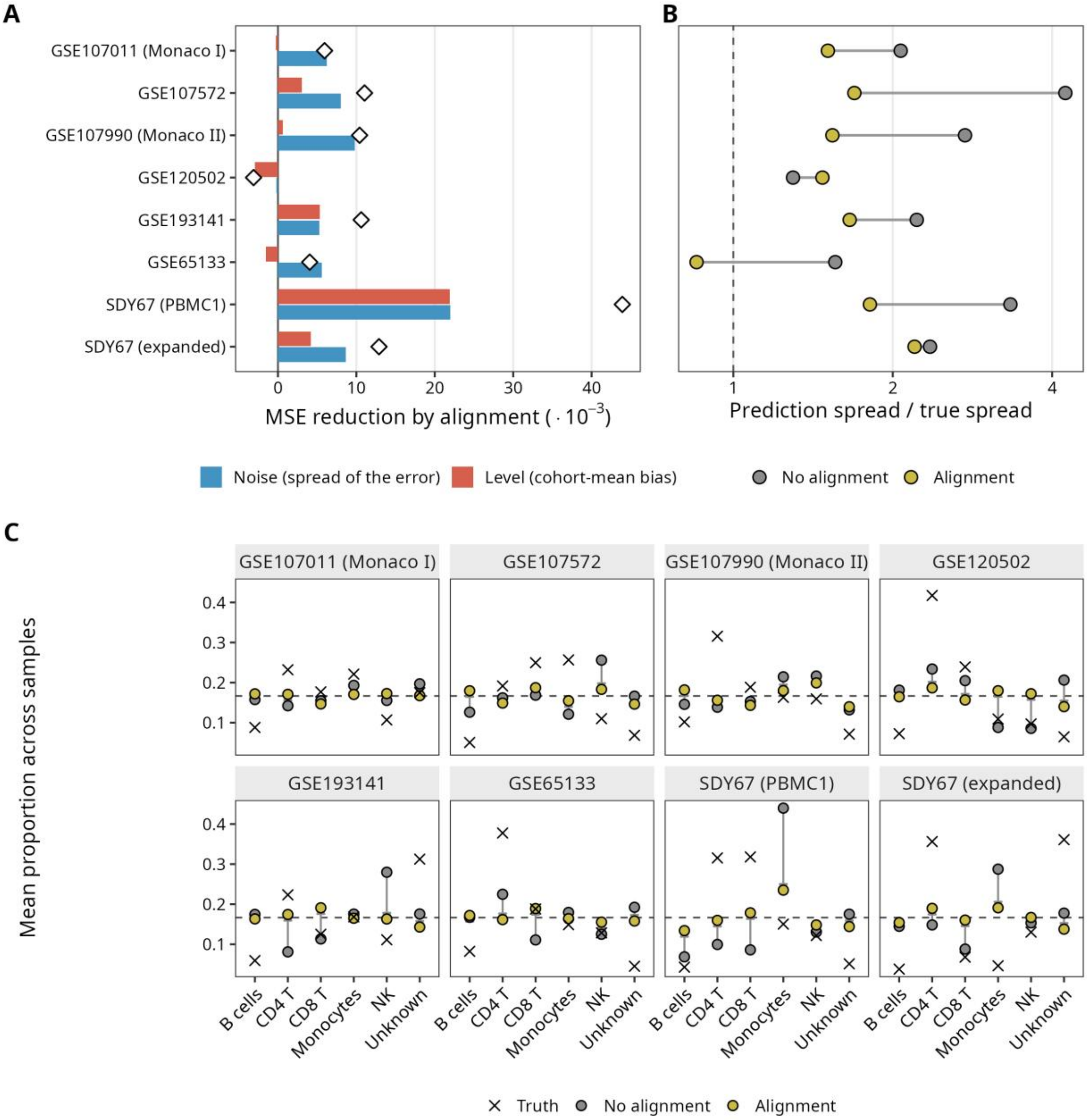


**Supplementary Fig. 13. Effect of OmicsTweezer feature alignment on prediction error and cohort composition in real bulk RNA-seq.** OmicsTweezer predictions with and without alignment were compared across eight real bulk datasets with cytometry-derived ground-truth proportions. **A** Reduction in mean squared error (MSE) after alignment, separated into sample-level error spread (blue) and component-mean bias (red). Diamonds show total MSE reduction. **B** Ratio of predicted to observed across-sample variation, shown as the median across cell types. Values above one indicate higher prediction spread than observed. **C** Mean cell-type proportion across samples for ground truth and predictions with or without alignment. Arrows show the change after alignment, and the dashed line marks the mean proportion in the pseudobulk training data.

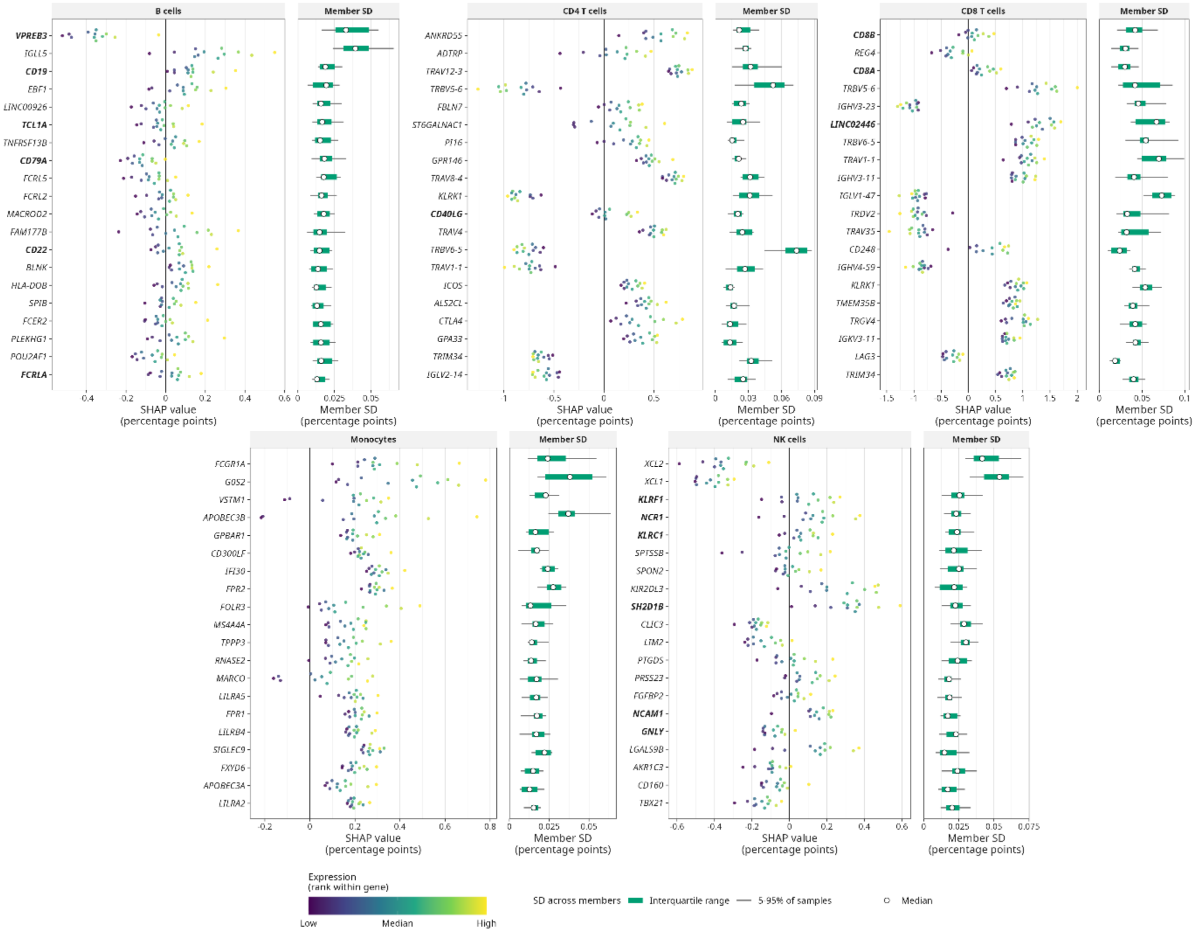


**Supplementary Fig. 14. Gene-level contributions to QUASAR predictions in GSE107011.** The 20 highest-ranked genes are displayed for B cells, CD4+ T cells, CD8+ T cells, monocytes, and NK cells across 12 bulk samples. Genes are ordered by mean absolute expected-gradient attribution to the distribution-based target, defined by the negative Kullback-Leibler divergence between predicted Beta marginals. Each point represents the attribution to a predicted cell-type proportion for one sample, averaged across five ensemble members and expressed in percentage points. Positive and negative values indicate contributions that increase or decrease the predicted proportion relative to the pseudobulk background. Color denotes expression rank with each gene, from purple (low) to yellow (high). Bold italic labels identify listed markers of corresponding cell type. Adjacent panels summarize the sample-wise standard deviations of attributions across ensemble members. White circle indicates the median, green bar the interquartile range, and grey lines the $5^{th}$-$95^{th}$ percentile across samples.

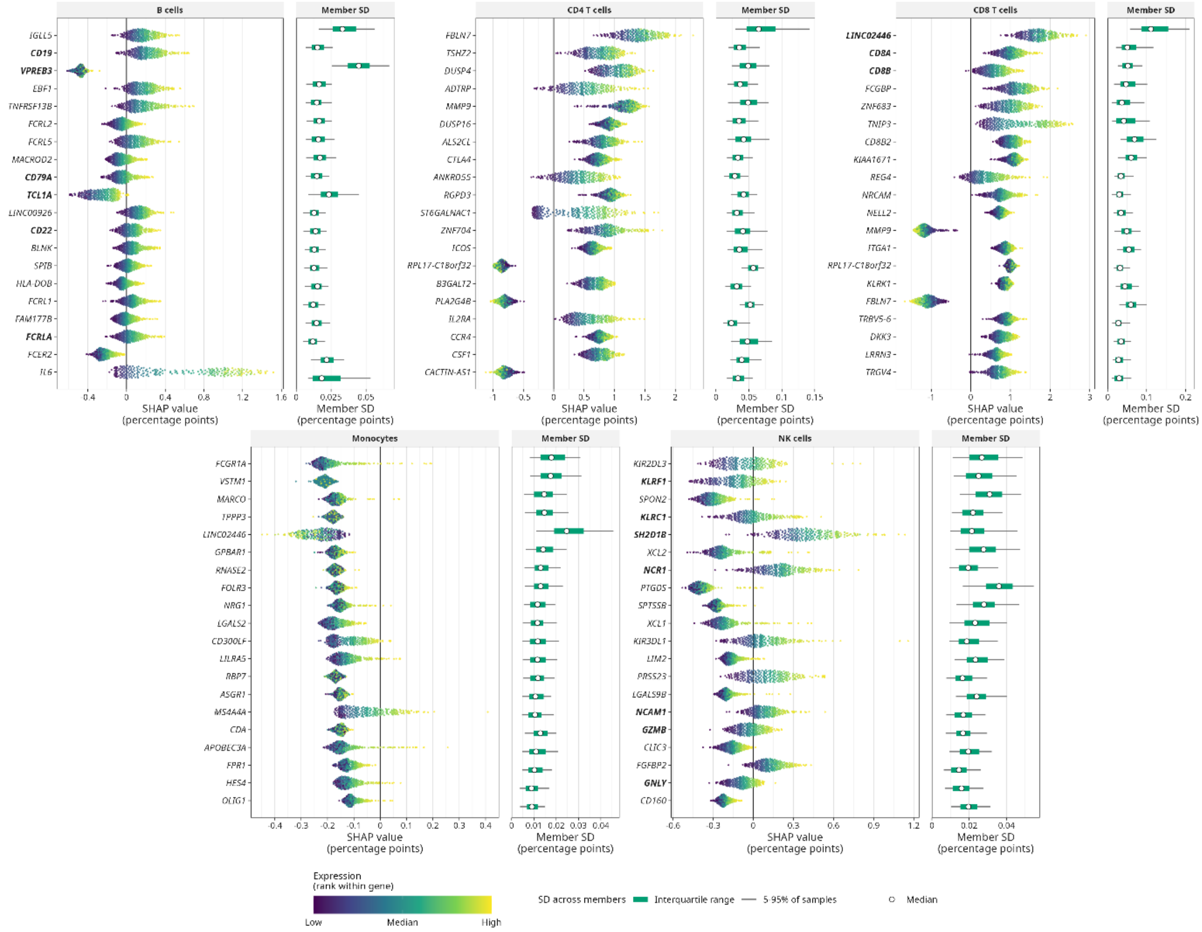


**Supplementary Fig. 15. Gene-level contributions to QUASAR predictions in GSE120502.** The 20 highest-ranked genes are displayed for each of the five defined immune populations across 249 bulk samples. Genes are ordered by mean absolute distribution-based attribution. Each point represents the contribution to a predicted cell-type proportion for one sample, averaged across five members and expression in percentage points. Positive values indicate contributions that increase or decrease the predicted proportion relative to the pseudobulk background. Color denotes expression rank within each gene, from purple (low) to yellow (high). Bold italic labels identify listed markers of the corresponding cell type. Adjacent panels summarize the sample-wise standard deviation of attributions across ensemble members. White circles indicate the median, green bars the interquartile range, and grey lines the $5^{th}$-$95^{th}$ percentiles across samples.

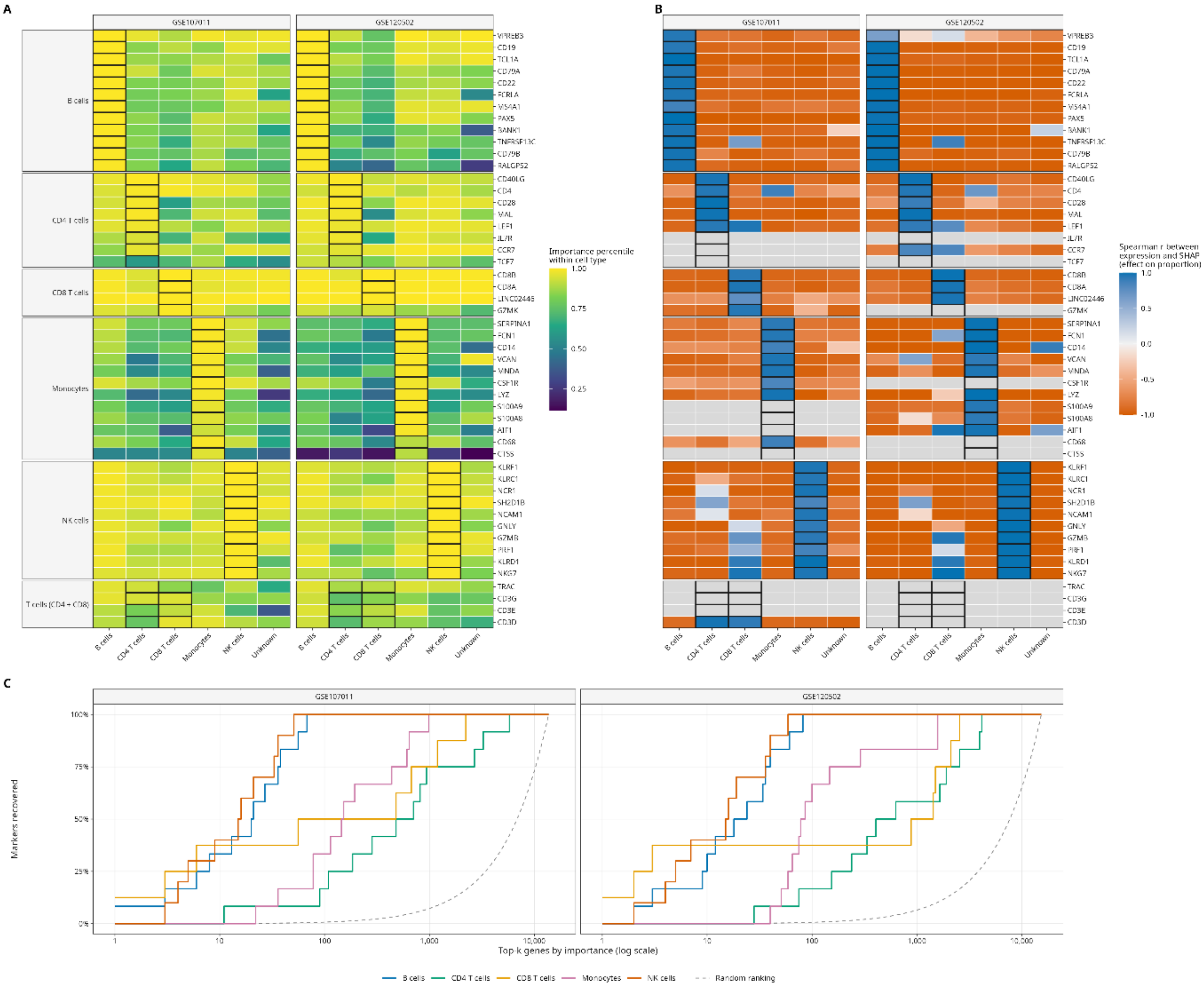


**Supplementary Fig. 16. Recovery and direction of immune cell-type markers in QUASAR gene attributions.** **A** Importance percentiles of listed marker genes across six predicted cell categories in GSE107011 and GSE120502. Genes are ranked with each category by mean absolute distribution-based attribution. A percentile of 1 denotes the highest-ranked gene. Black outlines identify the assigned marker-cell-type pairs. **B** Spearman correlations between expression and ensemble-mean attribution to the predicted cell-type proportions. Blue indicates positive correlations and orange indicates negative correlations. Grey cells denote unavailable or undefined correlations. **C** Cumulative marker recovery among top-k genes, with a logarithmic horizontal axis. Dashed lines indicate expected recovery under random ranking. Marker sets contain 12 genes each for B cells, CD4+ T cells, and monocytes, eight for CD8+ T cells, and ten for NK cells. All listed markers were present among the 13,730 genes in GSE107011 and 15,406 in GSE120502. No marker set was assigned to the unclassified ‘unknown’ category.

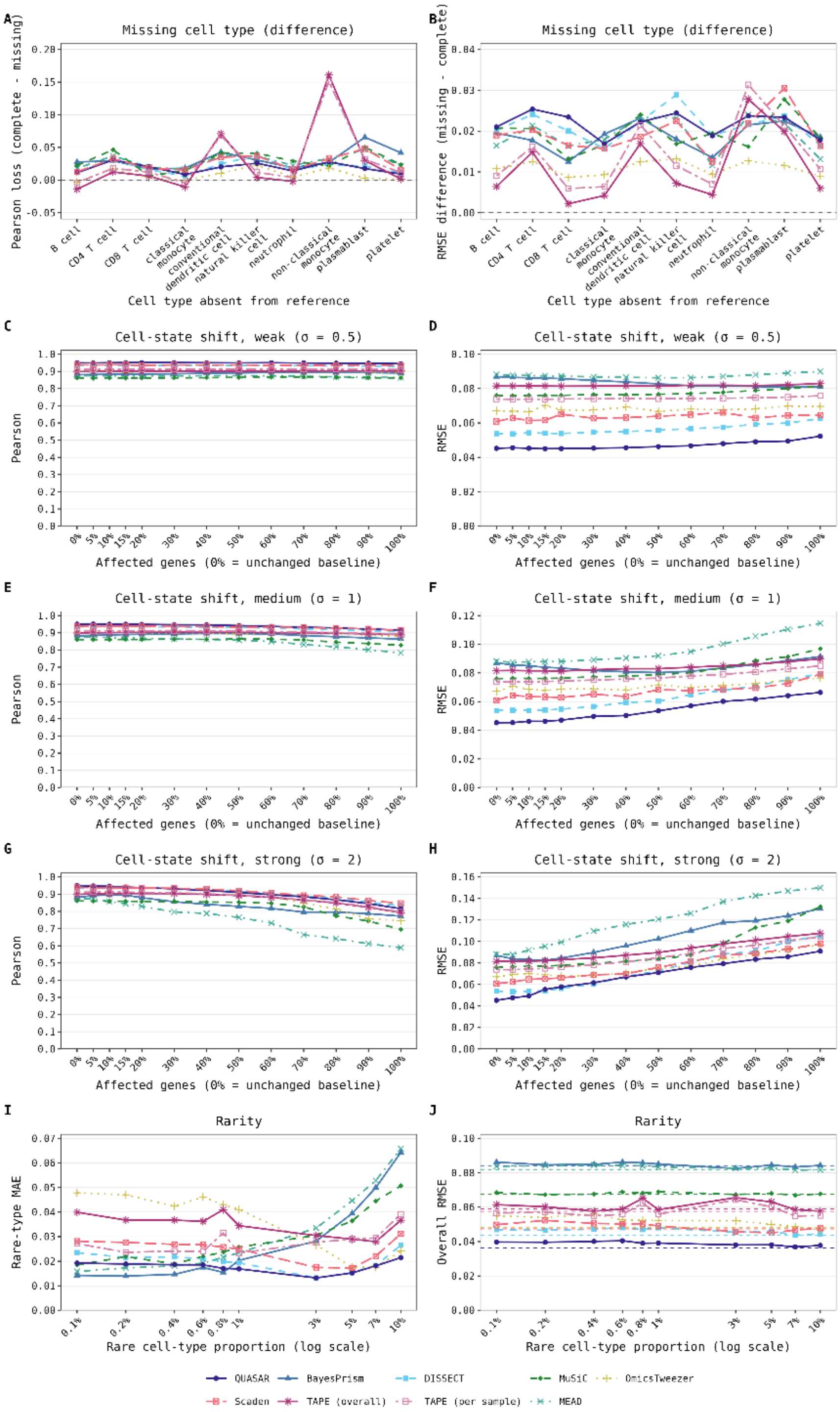



**Supplementary Fig. 17. Robustness of cell-type proportion estimation to incomplete references, expression shifts and cell-type rarity.** **A-B** Each cell type in the COVID-19 pseudobulk benchmark was omitted in turn from the training reference while test mixtures remained unchanged. **A** Pearson correlation loss relative to complete-reference baseline. **B** Increase in mean cell-type RMSE across all ten populations, with the omitted type assigned a predicted proportion of zero. Positive values indicate deterioration. **C-H** Pearson correlation and RMSE under expression shifts with $\sigma = 0.5$, 1, and 2. Cell-type-specific multiplicate shifts were coordinated within marker-gene modules and applied to nested subsets of 5-100% of genes. The 0% point is the unmodified test set. I-J Mean absolute error (MAE) for one designated rare cell type per mixture and overall RMSE when its proportion was fixed at 0.1-10%. Dashed lines in J show the baseline without a forced rare cell type.

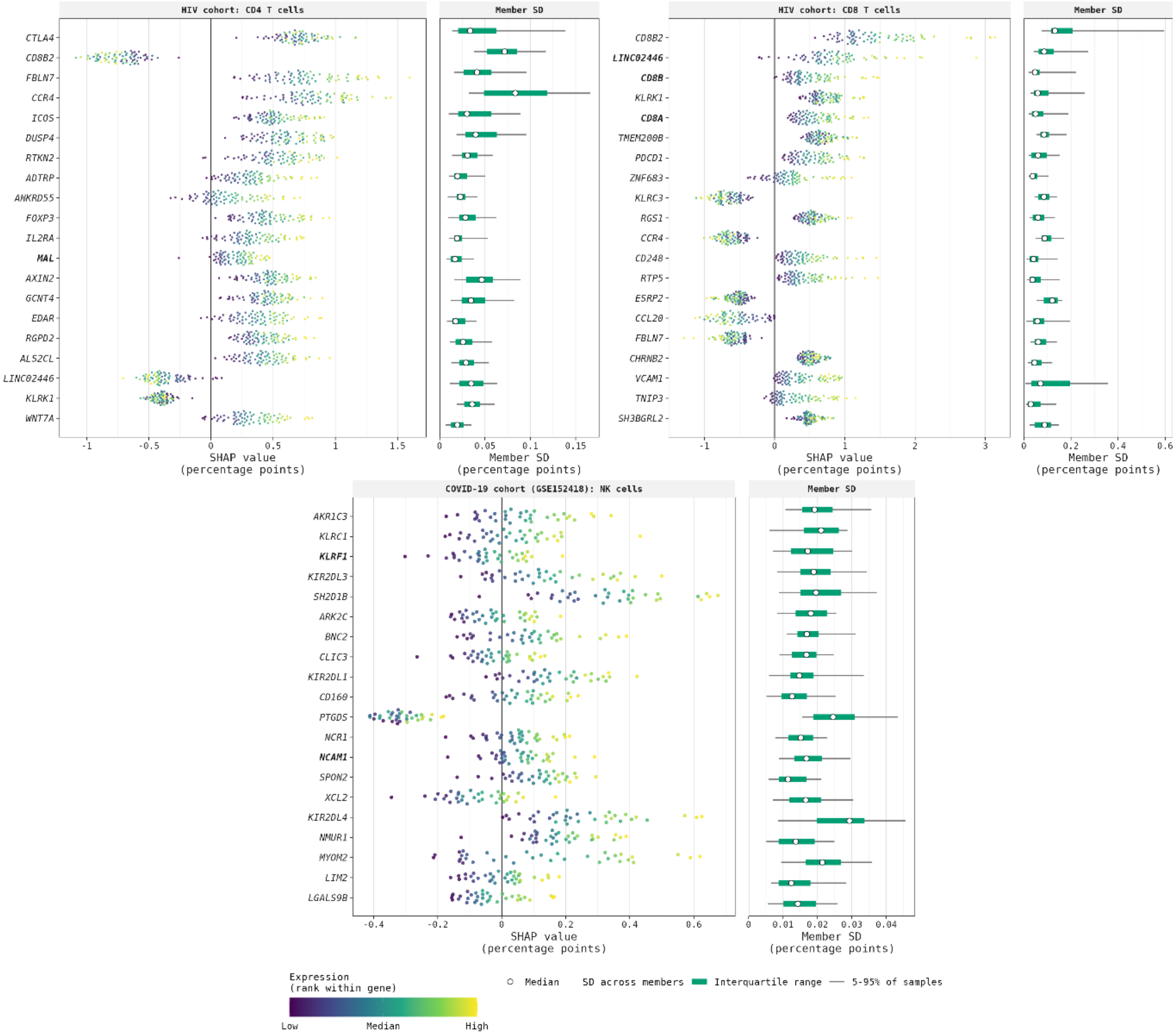


**Supplementary Fig. 18. QUASAR gene attributions for selected immune-cell populations in HIV and COVID-19 PBMC cohorts.** The 20 genes ranked highest by mean absolute SHAP values for CD4+ and CD8+ T cells in GSE199911 and NK cells in GSE152418. Each point represents one sample. The x-axis shows contributions to estimated proportions in percentage points. Colors indicate within-gene expression rank across samples, from low to high. Canonical cell-type markers are bold. Per-sample standard deviations of SHAP values across ensemble members, summarized across samples by the median (point), interquartile range (box), and $5^{th}$ – $95^{th}$ percentiles (lines).

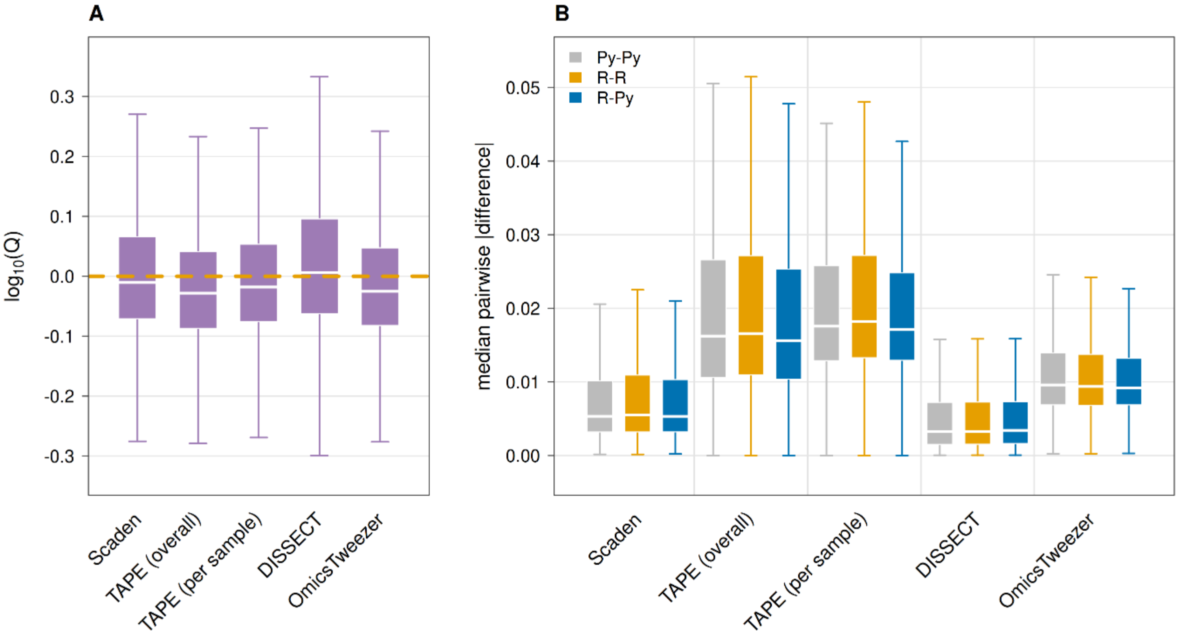


**Supplementary Fig. 19. Cross-language differences relative to each method´s model-to-model variability.** Three quantities were computed for every sample and cell type as the median absolute difference over all available seed pairs: between two Python runs, between two R runs, and between an R and a Python run. **A** The ratio Q, the R-versus-Python difference divided by the Python-versus-Python difference, on a base-10 logarithmic scale with the horizontal line at Q=1. Values below the line indicate that witching language changes a prediction less than running the original Python implementations multiple times with different seeds. Values above the line indicate an implementation-specific discrepancy. All methods center on Q=1. **B** The three underlying distributions per method, Python-versus-Python (grey), R-versus-R (orange) and R-versus-Python (blue).

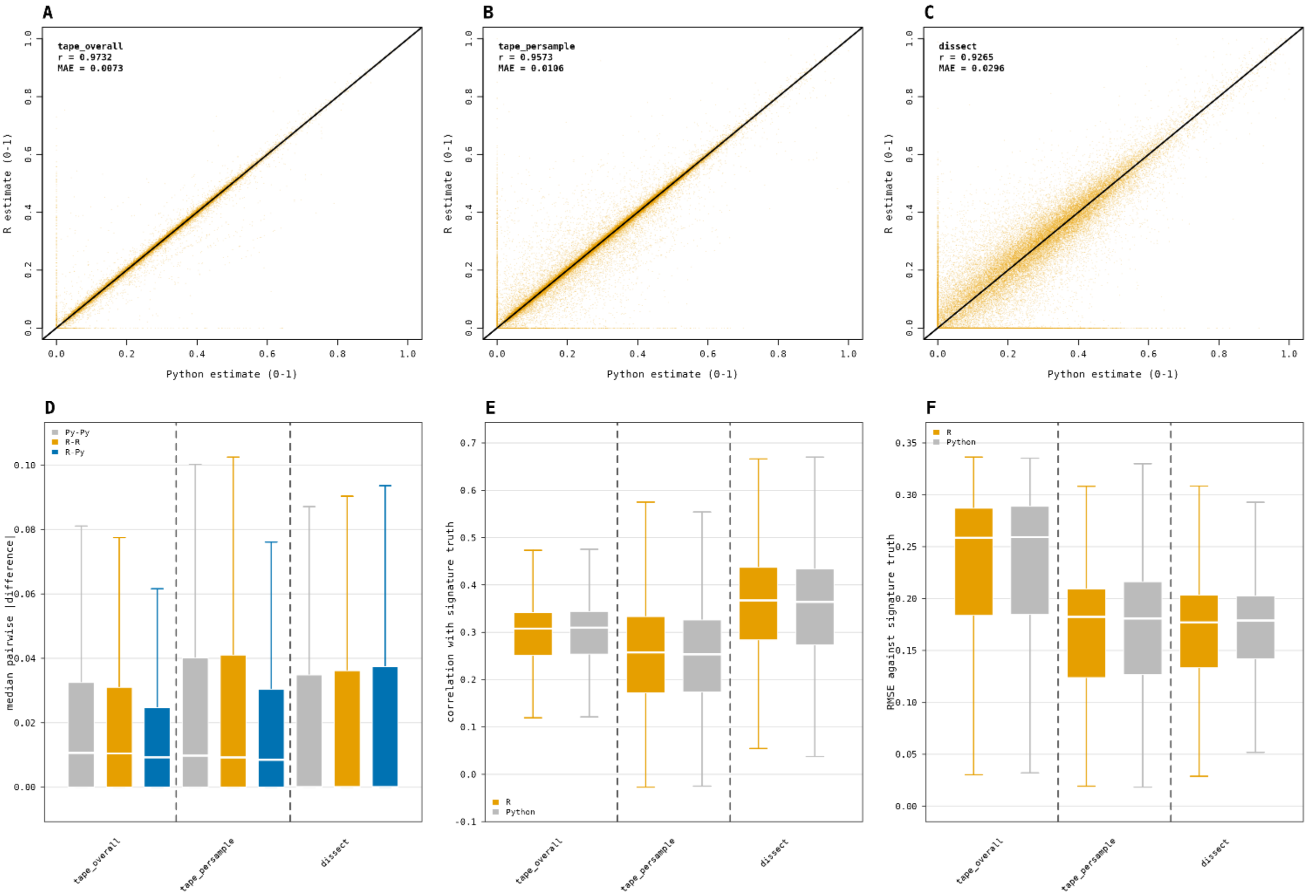


**Supplementary Fig. 20. Validation of cell-type-specific expression estimates.** Cell-type-specific expression estimates from R implementations of TAPE overall adaptation mode, TAPE high-resolution adaptation mode (per-sample), and DISSECT were compared with estimates from their corresponding Python implementations. Expression values were normalized to a 0-1 range within each profile. **A-C** Agreement between R and Python estimates from TAPE overall mode, TAPE per-sample mode, and DISSECT, with Pearson correlation and mean absolute error (MAE) shown. **D** Pairwise difference between independent Python runs, independent R runs, and R-Python runs. **E** Correlation of R and Python estimates with corresponding ground truth expression signatures. **F** Root mean squared error (RMSE) relative to the same ground-truth signatures.

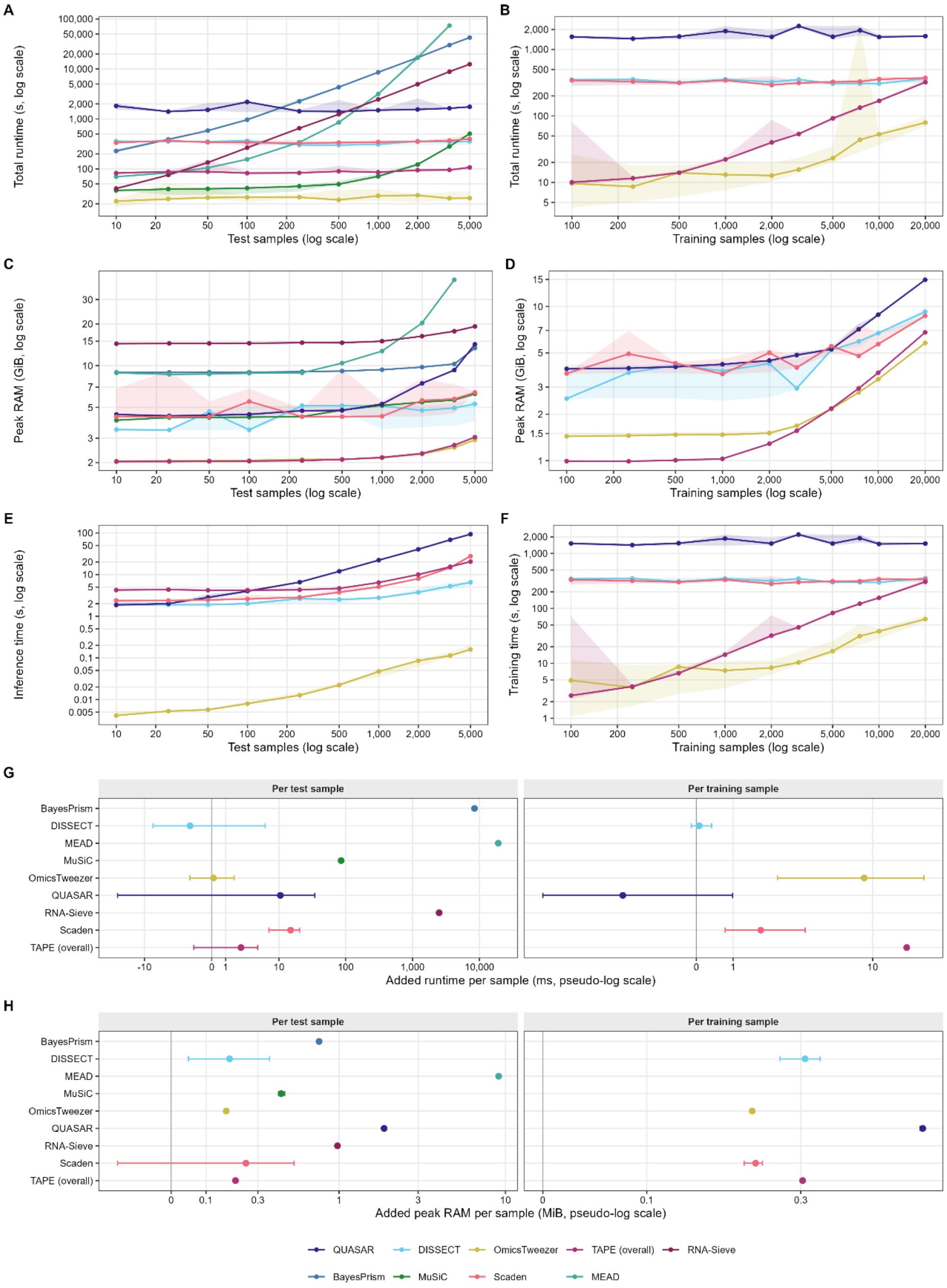


**Supplementary Fig. 21. Runtime and memory requirements across training and test dataset sizes.** Runtime and memory requirements were evaluated across test sets of 10-5,000 samples, using 5,000 training pseudobulks for deep-learning methods and a fixed single-cell reference for statistical methods. Training size ranged from 100 to 20,000 pseudobulks with 1,000 test samples. **A-B** Total wall-clock runtime across test and training sizes, including input loading, preprocessing, training, adaptation, and prediction. **C-D** Peak system RAM for the same series. **E-F** Prediction time across test sizes and training time across training sizes for deep-learning methods. Points show medians across three runs and shaded bands the minimum-maximum ranges. Both axes are logarithmic in A-F. **G-H** Additional runtime and peak RAM per sample from linear regressions fitted separately to each repeat. Points show mean slopes and error bars minimum-maximum ranges across repeats. Horizontal axes use pseudo-logarithmic scales. Deep-learning methods ran on GPUs and statistical models on CPUs. MEAD has no results at 5,000 test samples because execution exceeded the two-day HPC job limit.

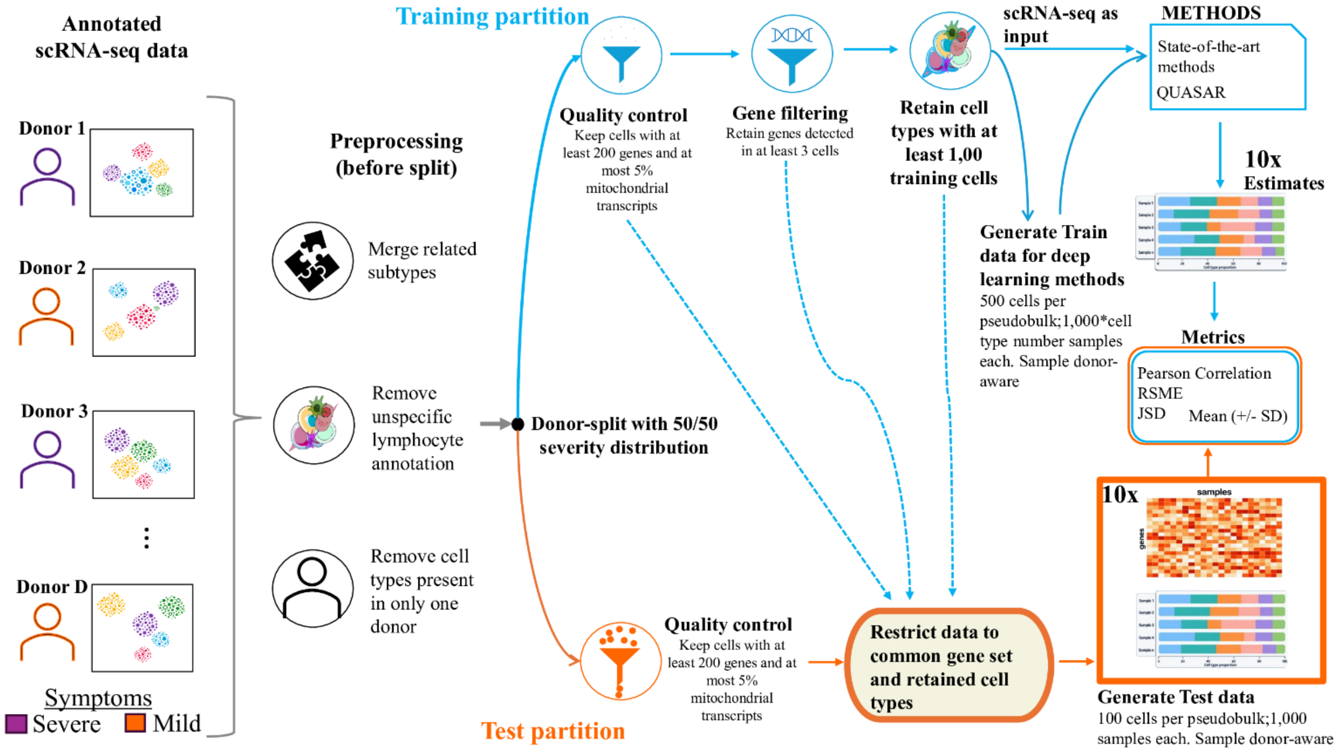


**Supplementary Fig. 22. Workflow for COVID-19 single cell preprocessing, pseudobulk generation, and benchmarking of cell deconvolution methods.** A labelled COVID-19 scRNA-seq dataset was obtained from the CZ CELLxGENE single-cell data platform (downloaded 22 May 2025). Related cell subtypes were harmonized, and unspecific annotations and cell types represented in only one donor were removed before a donor-level 50:50 training-test split. Cell quality control was performed independently in both partitions. Only cells with at least 200 genes and at most 5% mitochondrial RNA were kept. Gene filtering was defined from the training partition by retaining genes detected in at least three cells, and the test partition was subsequently restricted to the same gene set. Cell types with fewer than 1,000 training cells were removed, with the test partition restricted to the retained cell types. Training pseudobulks were generated with 500 cells per sample, with the number of training samples set to 1,000 times the number of retained cell types and were used as common training data for all deep-learning methods. Other methods received the processed training single-cell reference directly as input. Test pseudobulks contained 100 cells, with 1,000 samples generated in each of ten independent datasets. Cells were sampled with replacement using donor-aware sampling. All methods received only test expression profiles for prediction, while ground-truth proportions were retained exclusively for evaluation using Pearson correlation, root mean squared error (RMSE), and Jensen-Shannon distance (JSD).

### Supplementary Tables

**Supplementary Table 1. Harmonization of cell-type annotations in the coronavirus disease 19 (COVID-19) Immune Atlas Dataset**. Original cell-type annotations were combined into broader cell-type classes before donor-level splitting, quality control, and pseudobulk generation.

| **Final cell-type annotation** | **Original annotation** |
| --- | --- |
| Plasmablast | IgG plasmablast;<br>plasmablast |
| B cell | Memory B cell;<br>Naive B cell;<br>Transitional stage B cell |
| CD4 T cell | Activated CD4-positive, alpha-beta T cell, human;<br>Central memory CD4-positive, alpha-beta T cell;<br>Naive thymus-derived CD4-positive, alpha-beta T cell |
| CD8 T cell | Effector memory CD8-positive, alpha-beta T cell;<br>Naive thymus-derived CD8-positive, alpha-beta T cell |
| Excluded | Lymphocyte |

**Supplementary Table 2. Marker-based annotation of the 10x Genomics peripheral blood mononuclear cell (PBMC) reference datasets.** All clusters from the PBMC 6k, 8k, and 10k datasets were assigned to broad cell-type classes based on marker-gene expression. Ambiguous clusters were labeled as Unknown, and dendritic cells were excluded from the final merged reference.

| Final annotation | Markers | Was it retained in final reference? |
| --- | --- | --- |
| B cells | MS4A1 | Retained |
| CD4 T cells | CD4,<br>IL7R | Retained |
| CD8 T cells | CD8A,<br>CD8B | Retained |
| Monocytes | CD14,<br>LYZ,<br>FCGR3A | Retained |
| NK cells | NKG7,<br>GNLY | Retained |
| Dendritic cells | FCER1A,<br>CLEC4C,<br>CST3 | Excluded after merging |
| Unknown | Weak or ambiguous marker patterns | Retained |

### References


1. Ongaro A, Migliorati S, Ascari R. A new mixture model on the simplex. Stat Comput. 2020 Jul 1;30(4):749–70. doi:10.1007/s11222-019-09920-x

2. Stirn A, Wessels H, Schertzer M, Pereira L, Sanjana N, Knowles D. Faithful Heteroscedastic Regression with Neural Networks. In: Proceedings of The 26th International Conference on Artificial Intelligence and Statistics [Internet]. PMLR; 2023 [cited 2026 Nov 16]. p. 5593–613. Available from: https://proceedings.mlr.press/v206/stirn23a.html

3. Sluijterman L, Cator E, Heskes T. Confident neural network regression with Bootstrapped Deep Ensembles. Neurocomputing. 2025 Dec 1;656:131500. doi:10.1016/j.neucom.2025.131500

4. R Core Team. R: A Language and Environment for Statistical Computing [Internet]. Vienna, Austria: R Foundation for Statistical Computing; 2026. Available from: https://www.R-project.org/ doi:10.32614/R.manuals

5. Hao Y, Stuart T, Kowalski M, Choudhary S, Hoffman P, Hartman A, et al. Dictionary learning for integrative, multimodal, and massively scalable single-cell analysis. Nat Biotechnol. 2024 Feb;42(2):293–304. doi:10.1038/s41587-023-01767-y PubMed PMID: 37231261; PubMed Central PMCID: PMC10928517.

6. Pagès H, Carlson M, Falcon S, Li N. AnnotationDbi: Manipulation of SQLite-based annotations in Bioconductor [Internet]. 2026. Available from: https://bioconductor.org/packages/AnnotationDbi

7. Carlson M. org.Hs.eg.db: Genome wide annotation for Human. 2026.

8. Monaco G, Lee B, Xu W, Mustafah S, Hwang YY, Carré C, et al. RNA-Seq Signatures Normalized by mRNA Abundance Allow Absolute Deconvolution of Human Immune Cell Types. Cell Rep. 2019 Feb 5;26(6):1627-1640.e7. doi:10.1016/j.celrep.2019.01.041

9. Finotello F, Mayer C, Plattner C, Laschober G, Rieder D, Hackl H, et al. Molecular and pharmacological modulators of the tumor immune contexture revealed by deconvolution of RNA-seq data. Genome Med. 2019 May 24;11:34. doi:10.1186/s13073-019-0638-6 PubMed PMID: 31126321; PubMed Central PMCID: PMC6534875.

10. Harrison GF, Sanz J, Boulais J, Mina MJ, Grenier JC, Leng Y, et al. Natural selection contributed to immunological differences between hunter-gatherers and agriculturalists. Nat Ecol Evol. 2019 Aug;3(8):1253–64. doi:10.1038/s41559-019-0947-6 PubMed PMID: 31358949; PubMed Central PMCID: PMC6684323.

11. Newman AM, Liu CL, Green MR, Gentles AJ, Feng W, Xu Y, et al. Robust enumeration of cell subsets from tissue expression profiles. Nat Methods. 2015 May;12(5):453–7. doi:10.1038/nmeth.3337 PubMed PMID: 25822800; PubMed Central PMCID: PMC4739640.

12. Morandini F, Rechsteiner C, Perez K, Praz V, Lopez Garcia G, Hinte LC, et al. ATAC-clock: An aging clock based on chromatin accessibility. GeroScience. 2024 Apr 1;46(2):1789–806. doi:10.1007/s11357-023-00986-0

13. Menden K, Marouf M, Oller S, Dalmia A, Magruder DS, Kloiber K, et al. Deep learning–based cell composition analysis from tissue expression profiles. Sci Adv. 2020 Jul 22;6(30):eaba2619. doi:10.1126/sciadv.aba2619

14. Khatri R, Machart P, Bonn S. DISSECT: deep semi-supervised consistency regularization for accurate cell type fraction and gene expression estimation. Genome Biol. 2024 Apr 30;25(1):112. doi:10.1186/s13059-024-03251-5

15. Zimmermann MT, Oberg AL, Grill DE, Ovsyannikova IG, Haralambieva IH, Kennedy RB, et al. System-Wide Associations between DNA-Methylation, Gene Expression, and Humoral Immune Response to Influenza Vaccination. PLOS ONE. 2016 Mar 31;11(3):e0152034. doi:10.1371/journal.pone.0152034

16. Chu T, Wang Z, Pe’er D, Danko CG. Cell type and gene expression deconvolution with BayesPrism enables Bayesian integrative analysis across bulk and single-cell RNA sequencing in oncology. Nat Cancer. 2022 Apr;3(4):505–17. doi:10.1038/s43018-022-00356-3

17. Xie D, Gui L, Wang J. Statistical inference for cell type deconvolution. J R Stat Soc Ser B Stat Methodol. 2026 Sep 1;88(4):1449–68. doi:10.1093/jrsssb/qkag054

18. Wang X, Park J, Susztak K, Zhang NR, Li M. Bulk tissue cell type deconvolution with multi-subject single-cell expression reference. Nat Commun. 2019 Jan 22;10(1):380. doi:10.1038/s41467-018-08023-x

19. Yang X, Zhao F, Ren T, Chen C, Byrne KT, Danilov AV, et al. OmicsTweezer: A distribution-independent cell deconvolution model for multi-omics Data. Cell Genomics. 2025 Sep 10;5(9). doi:10.1016/j.xgen.2025.100950 PubMed PMID: 40675159.

20. Erdmann-Pham DD, Fischer J, Hong J, Song YS. Likelihood-based deconvolution of bulk gene expression data using single-cell references. Genome Res. 2021 Oct 1;31(10):1794–806. doi:10.1101/gr.272344.120 PubMed PMID: 34301624.

21. Chen Y, Wang Y, Chen Y, Cheng Y, Wei Y, Li Y, et al. Deep autoencoder for interpretable tissue-adaptive deconvolution and cell-type-specific gene analysis. Nat Commun. 2022 Nov 8;13(1):6735. doi:10.1038/s41467-022-34550-9
